# Pupil dynamics track monkeys’ emerging distortions of probability

**DOI:** 10.64898/2026.12.02.770710

**Authors:** Yi-Fei Liu, Yifei Zhang, Wenshun Liu, Hang Zhang, Yang Zhou

## Abstract

Humans and animals systematically distort probability when estimating event likelihoods, evaluating relative frequencies, or making risky choices. Yet when and how objective evidence is transformed into subjective probability remains unclear. We analyzed more than 400,000 trials from two rhesus macaques across task conditions and training stages, focusing on a memory-guided task requiring integration of two sequential samples. Both monkeys exhibited systematic, but sign-opposite probability distortions. Deconvolution of pupil responses revealed graded representations of stimulus proportions that were better explained by choice-derived subjective proportions than by objective proportions, with pupil-derived mappings reproducing the animal-specific behavioral distortions. Behavioral distortion varied with task demands and became more pronounced with training experience. Time-resolved analyses further showed that the transformation from objective to subjective proportions emerged during the memory maintenance rather than initial sensory encoding or response selection. These findings identify probability distortion as a dynamic, memory-dependent transformation of sensory evidence into subjective belief and establish pupil dynamics as a continuous physiological readout of emerging internal cognitive representations.

---

Humans and animals rarely represent probabilistic evidence veridically. Objective probabilities and relative frequencies are mapped nonlinearly onto the subjective quantities that guide judgment and choice, whether people estimate how often an event occurs (Varey, Mellers, & Birnbaum, 1990), judge the proportion of elements in a visual array (Ren, Luo, & Zhang, 2021; Zhang & Maloney, 2012), or choose between risky prospects (Kahneman & Tversky, 2013; Tversky & Kahneman, 1992). The most commonly reported form is inverse-S-shaped, with small probabilities overweighted and large ones underweighted (Gonzalez & Wu, 1999), though its direction and magnitude vary across tasks, conditions, and individuals (Zhang & Maloney, 2012; Zhang, Ren, & Maloney, 2020). The phenomenon is general in scope, extending to social estimates such as the dramatic overestimation of minority group size (Guay, Marghetis, Wong, & Landy, 2025), and to nonhuman primates, whose risky choices are well described by nonlinear probability weighting (Ferrari-Toniolo, Bujold, & Schultz, 2019; Stauffer, Lak, Bossaerts, & Schultz, 2015). It is also evident in neural coding, where parietal, frontal, and striatal signals track behaviorally inferred subjective probabilities rather than objective ones (Hsu, Krajbich, Zhao, & Camerer, 2009; Tobler, Christopoulos, O’Doherty, Dolan, & Schultz, 2008; Yang & Shadlen, 2007), and where activity across the monkey reward circuit is sufficient to recover the behaviorally revealed weighting function (Imaizumi, Tymula, Tsubo, Matsumoto, & Yamada, 2022). Why such mappings exist is increasingly well understood. Resource-rational accounts treat systematic bias as the efficient use of limited representational precision (Polanía, Woodford, & Ruff, 2019; Wei & Stocker, 2015), and explain why probability distortion in particular takes the forms it does (Bhui & Gershman, 2018; Zhang et al., 2020). Such accounts operate at the computational level, and they leave open the process level: how and when the transformation is actually carried out within a single decision. Does distortion already reside in the perceptual evaluation of the evidence, does it emerge while the evidence is held in memory, or is it imposed only when a response is selected?

To answer this question, we continuously recorded pupil size while two rhesus macaques performed a memory-guided frequency integration task that separates evidence presentation, memory maintenance, categorical decision, and response selection into distinct epochs. Beyond indexing arousal, neuromodulatory state, and effortful mobilization (Joshi & Gold, 2020; Joshi, Li, Kalwani, & Gold, 2016; Varazzani, San-Galli, Gilardeau, & Bouret, 2015), pupil responses reflect uncertainty-related processes (Nassar et al., 2012; Preuschoff, ‘t Hart, & Einhäuser, 2011; Urai, Braun, & Donner, 2017), perceptual biases and evidence weighting (Cheadle et al., 2014; Krishnamurthy, Nassar, Sarode, & Gold, 2017), perceived numerosity (Castaldi, Pomè, Cicchini, Burr, & Binda, 2021), and the brightness of attended items in visual working memory (Zokaei, Board, Manohar, & Nobre, 2019). These findings show that pupil responses reflect how information is processed and represented, leaving open whether the pupil carries relative frequency at all and, if it does, whether in objective or already distorted form. Although pupil responses evolve slowly, under an approximately linear time-invariant assumption (Hoeks & Levelt, 1993), temporally overlapping responses can be separated by deconvolution (De Gee, Knapen, & Donner, 2014; Wierda, van Rijn, Taatgen, & Martens, 2012). Combined with time-resolved decoding, this approach allows us to determine when pupil dynamics are better explained by objective proportions versus behaviorally inferred subjective proportions. Across more than 400,000 trials spanning task contexts and training stages in two monkeys, we precisely characterized individual-specific probability distortions and time-resolved pupil dynamics. We used a generalized additive model (GAM) to estimate each animal’s nonlinear transformation from objective to subjective proportions in choice, and a finite impulse response general linear model (FIR-GLM) to disentangle temporally overlapping pupil responses to different task variables. Both monkeys distorted probability in their choices, but with opposite signs. Strikingly, pupil responses reflected the same animal-specific distortions: choice-derived subjective proportions explained pupil responses better than objective proportions, and distortions inferred from pupil response alone matched each animal’s behavioral ones in sign. Time-resolved decoding further revealed a within-trial transition from objective to subjective proportions during memory maintenance, rather than distortion already being present at initial encoding. Beyond this within-trial progression in pupil responses, behavioral analyses showed that probability distortion varied with task structure and strengthened over the course of training. Together, these results identify pupil dynamics as a continuous, condition-dependent physiological readout of when probability distortion emerges within a single decision.

## Results

We recorded saccadic choices and pupil size from two rhesus macaques (Monkey R and Monkey K) performing a memory-based perceptual decision-making task. On each trial, the monkey viewed two sequentially presented arrays of red and green dots (Stimulus 1 [S1] and Stimulus 2 [S2]) and reported, by a saccade, which color was more prevalent across the two arrays (**Fig. 1a**). The proportion of red dots in each array was independently sampled from seven levels spanning 35% to 65%. S1 and S2 were each presented for 500 ms and were followed by a jittered delay of 600–1000 ms, a design that allowed us to decompose the pupil signal into stimulus-, maintenance-, and response-related components. Unless otherwise noted, the analyses below were performed on the stable-performance dataset, comprising 151,893 trials with completed choices from the 228 post-learning sessions (Monkey R, 88 sessions; Monkey K, 140 sessions).

**Fig. 1.**
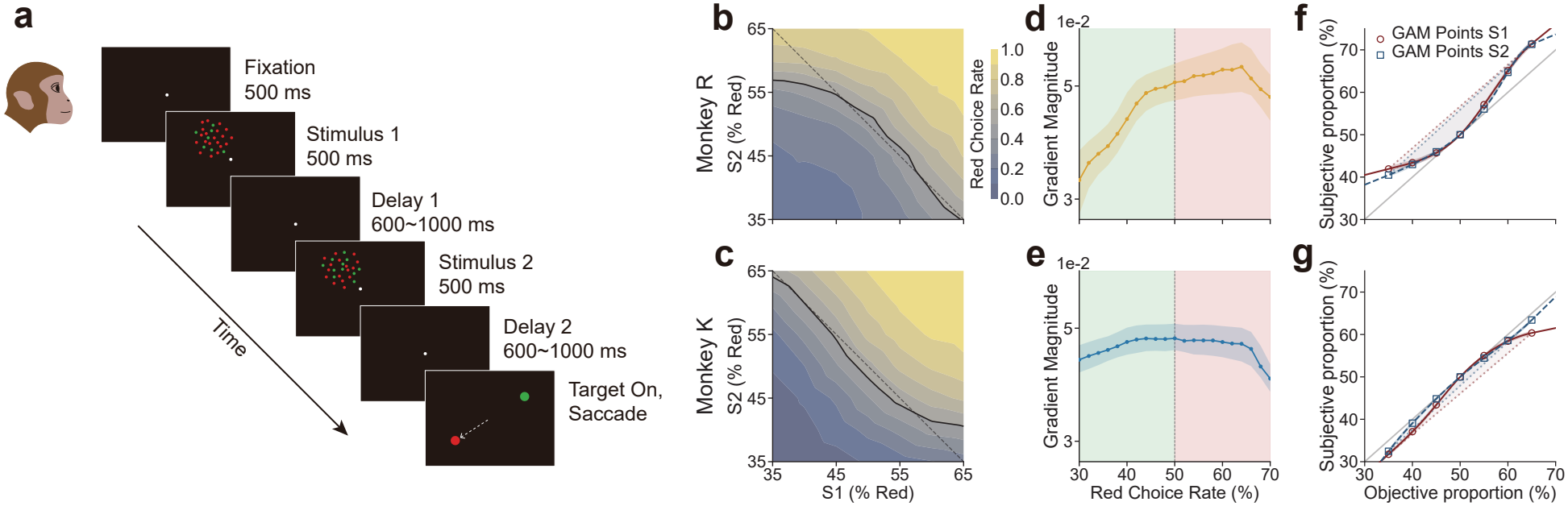
Experimental paradigm and behavioral signatures of animal-specific probability distortion. **a**, Memory-based perceptual decision-making task. Following fixation, monkeys viewed two arrays of red and green dots (S1 and S2), each presented for 500 ms and followed by an independently jittered delay of 600–1000 ms. Following target onset, the monkeys reported the color that was more prevalent across the two stimuli by making a saccade to the corresponding target. **b,c**, Empirical red-choice probability surfaces for Monkey R (**b**) and Monkey K (**c**). Color denotes the observed probability of choosing red for each combination of S1 and S2 red-dot proportions. Dashed diagonal lines show the boundary predicted by unbiased, equal-weight, constant-gain integration of the objective stimulus proportions, *S*_1_ + *S*_2_ = 100, and solid black curves show the empirical 50% choice boundaries. **d,e**, Local evidence sensitivity for Monkey R (**d**) and Monkey K (**e**), quantified as the gradient magnitude of the interpolated decision surface with respect to S1 and S2 in stimulus percentage-point units and plotted as a function of red-choice probability. Green and red backgrounds distinguish the green-choice and red-choice regions, respectively. Lines show estimates from the pooled data, and shading denotes pointwise 95% CIs obtained from 10,000 bootstrap resamples of complete recording sessions. **f,g**, Choice-equivalent subjective stimulus proportions inferred from the logistic generalized additive model (GAM) for Monkey R (**f**) and Monkey K (**g**). Red solid and blue dashed curves show the full-data mappings for S1 and S2, respectively; open circles and squares mark fitted values at the sampled objective proportions. The gray diagonal denotes the identity mapping. Dotted lines connect the fitted values at 35% and 65% and provide the linear references for the distortion index. Mappings were anchored at 50% objective and 50% subjective red. Bands around the curves denote pointwise 95% CIs from 5,000 session-cluster bootstrap refits (Methods).

### Choice behavior reveals animal-specific probability distortion

The two animals showed opposite choice biases. Monkey R preferred red (choosing red on 53.8% of completed trials, 95% CI [52.6%, 54.9%]) whereas Monkey K preferred green (48.5% red, 95% CI [47.6%, 49.4%]); we refer to each animal’s favored color as preferred and the other as non-preferred. On the empirical decision surfaces constructed across all S1–S2 combinations, the choice-rate contours were asymmetrically spaced around the decision boundary in opposite directions for the two animals (**Fig. 1b,c**), indicating an animal-specific asymmetry in local evidence sensitivity. The mean gradient of the surface (**Fig. 1d,e**; Methods) was greater in the red-choice than in the green-choice region in Monkey R (0.0320 versus 0.0236; red-minus-green contrast, 0.0084; 95% CI [0.0070, 0.0091]), but greater in the green-choice than in the red-choice region in Monkey K (0.0338 versus 0.0299; red-minus-green contrast, −0.0040; 95% CI [−0.0052, −0.0027]; Supplementary Table S1), such that sensitivity peaked in each animal’s preferred-color region. Thus, the choice biases reflected asymmetric modulation of local evidence sensitivity rather than a uniform shift of a symmetric decision surface.

The sensitivity asymmetries described above suggest that neither animal evaluated the color evidence veridically. Indeed, both animals exhibited reliable probability distortion, but in opposite directions (**Fig. 1f,g**). We estimated each animal’s mapping from objective stimulus proportions to subjective proportions with a logistic generalized additive model (GAM) fitted to choices (Hastie, 2017; Wood, 2017), assuming that the animal converts each stimulus into a subjective proportion and combines the two to drive choice. The separate smooth functions for S1 and S2 were anchored so that 50% objective red corresponded to 50% subjective red (Methods). We quantified nonlinear distortion with a signed distortion index (DI), the signed area between each mapping and the chord connecting its fitted values at 35% and 65% objective evidence. Negative DI values indicate steeper mappings on the red-dominant side, whereas positive values indicate steeper mappings on the green-dominant side. Monkey R exhibited negative distortion indices for both stimuli (S1: DI, −112.1; 95% CI [−126.1, −98.4]; S2: DI, −98.9; 95% CI [−111.2, −86.9]; both *P*_Holm_ = 0.002), whereas Monkey K exhibited positive indices for both (S1: DI, 70.1; 95% CI [60.7, 79.9]; S2: DI, 37.2; 95% CI [27.8, 46.4]; both *P*_Holm_ = 0.002). Distortion was also greater for S1 than for S2 in Monkey K (difference, 32.9; 95% CI [21.5, 44.3]; one-sided *P*_Holm_ = 0.001), whereas Monkey R showed a similar trend that did not reach the corrected significance threshold (difference, 13.1; 95% CI [−4.5, 30.3]; one-sided *P*_Holm_ = 0.065; full statistics in Supplementary Table S2). To summarize, in both animals the subjective mapping was steepest on the side of the preferred color, mirroring the asymmetry in local evidence sensitivity. This preferred-color sensitivity asymmetry also persisted in a two-dimensional GAM that allowed S1–S2 interactions (Supplementary Fig. S1; Supplementary Methods).

### Pupil dynamics reflect animal-specific probability distortion

Pupil responses mirrored the animal-specific asymmetries in behavioral evidence sensitivity (**Fig. 2a,b**). For each stimulus, we quantified pupil asymmetry as the difference between the absolute regression slopes of the pupil response (its mean amplitude from stimulus onset to the mean saccade time) for red- and green-dominant arrays, Δ_slope_ = |*β*_red_| − |*β*_green_| (Methods). Monkey R showed stronger pupil modulation for red than green evidence for both S1 (Δ_slope_ = 0.0107; 95% CI [0.0090, 0.0123]) and S2 (Δ_slope_ = 0.0055; 95% CI [0.0034, 0.0076]), whereas Monkey K showed stronger modulation for green evidence for both S1 (Δ_slope_ = −0.0062; 95% CI [− 0.0068, − 0.0052]) and S2 (Δ_slope_ = − 0.0043; 95% CI [−0.0050, −0.0031]; Supplementary Table S1). In each animal, the pupil was thus most strongly modulated by evidence for the preferred color.

**Fig. 2.**
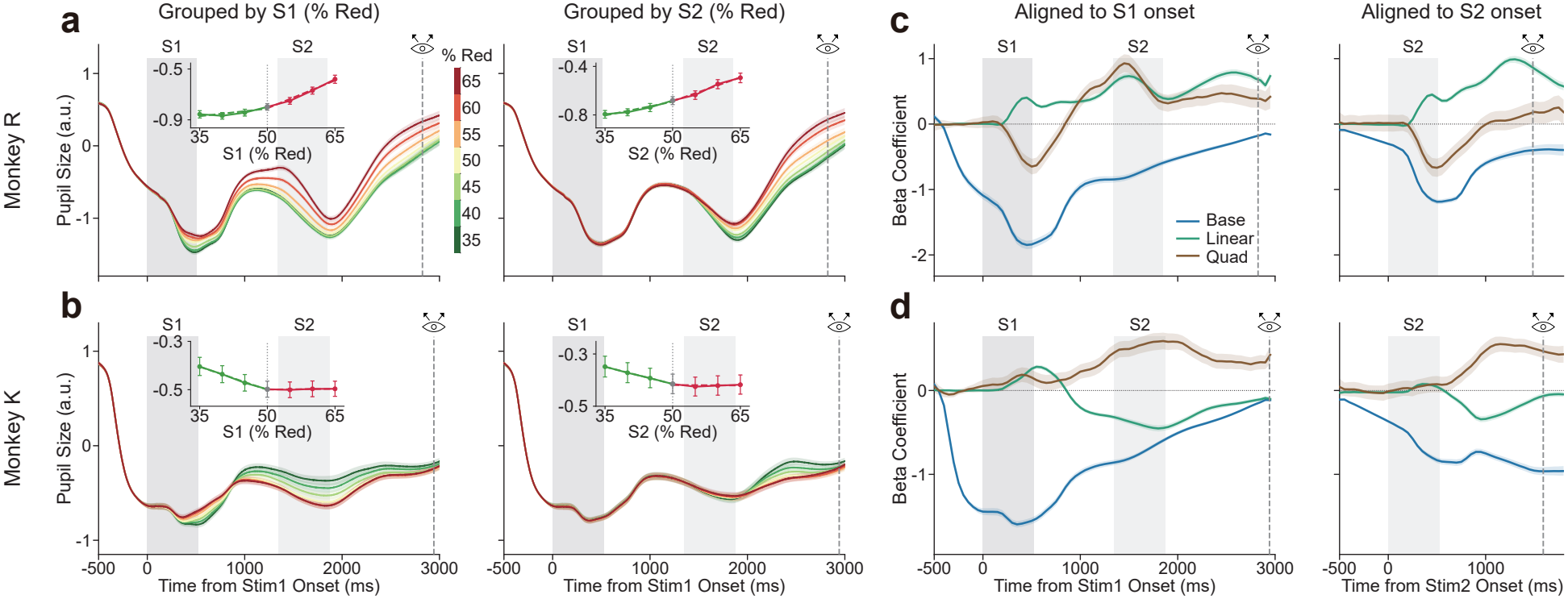
Model-free pupil asymmetries and their characterization with behavior-derived stimulus mappings. **a,b**, Baseline-corrected pupil responses for Monkey R (**a**) and Monkey K (**b**), aligned to S1 onset and grouped separately by the objective red-dot proportion of S1 or S2. Trace colors indicate the corresponding stimulus proportions. Throughout the figure, dark- and light-gray background bands mark the 500-ms presentations of S1 and S2, respectively; eye symbols above the vertical gray dashed lines identify the mean saccade time for each animal. Colored shading around the traces denotes pointwise 95% CIs across session-level mean responses. Insets show mean pupil amplitude from the onset of the corresponding stimulus to the direct paired mean saccade time. Error bars denote 95% CIs obtained from 10,000 bootstrap resamples of complete recording sessions, and dashed lines show separate linear fits to green- and red-dominant stimulus levels. **c,d**, Time-resolved FIR-GLM coefficients from the Quadratic Mix model for Monkey R (**c**) and Monkey K (**d**). Within each panel, the left plot shows coefficients aligned to S1 onset over the full trial, and the right plot shows the portion aligned to S2 onset. Blue traces show the event-related baseline component, green traces show the first-order coefficient for behavior-derived subjective red proportion, and brown traces show the second-order coefficient for the squared deviation of objective red proportion from 50%. Ribbons denote pointwise 95% CIs obtained from 5,000 complete-session bootstrap refits (Methods).

Model comparison further showed that pupil responses tracked subjective rather than objective evidence. We fitted pupil responses with a finite impulse response generalized linear model (FIR-GLM), which separated overlapping responses associated with S1, S2, and target onset into event-related baseline components and evidence-dependent modulation (Methods). We compared four model specifications using fivefold cross-validation (Methods). The Linear Objective and Linear Subjective models used objective proportions and behavior-derived subjective proportions, respectively, as first-order terms; adding the same objective second-order term to each yielded the Quadratic Objective and Quadratic Mix models. Among models containing only a first-order term, subjective proportions improved held-out prediction relative to objective proportions (cumulative held-out log-likelihood gain: Monkey R, 7243.1; Monkey K, 2983.2), and after inclusion of the objective second-order term, the Quadratic Mix model continued to outperform the Quadratic Objective model (additional gain: Monkey R, 57.2; Monkey K, 92.3; Supplementary Table S3A). The smaller differences between the quadratic models are consistent with the objective second-order regressor capturing some variance shared with the curvature of the behavior-derived mapping over the restricted stimulus range. The subjective advantage also generalized across recording sessions. When we repeated the comparison on held-out sessions, with both the behavioral mappings and pupil models fitted exclusively to training sessions, subjective models retained their predictive advantage (Supplementary Table S3B).

We next examined the time-resolved coefficients of the Quadratic Mix model, the best cross-validated predictor among the four candidates, to assess whether pupil responses reflected each animal’s subjective color preference and how they varied with stimulus ambiguity over time (**Fig. 2c,d**). The subjective first-order coefficient had opposite sustained polarities in the two animals, matching their behavioral color preferences. Its signed area under the curve (AUC), integrated from the corresponding stimulus onset to the mean saccade time (Methods), was positive for both stimuli in Monkey R (S1: signed AUC, 1310.4; 95% CI [1225.7, 1394.2]; S2: signed AUC, 768.1; 95% CI [720.4, 813.2]; both *P*_Holm_ = 0.003), whereas it was negative for both stimuli in Monkey K (S1: signed AUC, −453.4; 95% CI [−507.8, −397.6]; S2: signed AUC, −193.6; 95% CI [−231.2, −154.6]; both *P*_Holm_ = 0.003). These sustained effects linked larger pupil responses to higher subjective red proportions in Monkey R and higher subjective green proportions in Monkey K. Monkey K additionally showed a brief early positive coefficient before the sustained negative phase, which may partly reflect stronger pupil constriction to the brighter green dots, consistent with luminance measurements (Supplementary Table S4).

The objective second-order term was the squared deviation of objective red proportion from 50%, with larger values indicating less ambiguous stimuli. Pupil responses also varied reliably with this term, but the signed AUC of its coefficient differed in sign across animals and stimuli. In Monkey R, the quadratic AUC was positive for S1 but negative for S2 (S1: signed AUC, 734.4; 95% CI [430.0, 1035.1]; *P*_Holm_ = 0.003; S2: signed AUC, −254.9; 95% CI [−440.5, −70.5]; *P*_Holm_ = 0.009), whereas in Monkey K it was positive for both stimuli (S1: signed AUC, 953.3; 95% CI [742.0, 1176.7]; S2: signed AUC, 436.2; 95% CI [308.6, 563.0]; both *P*_Holm_ = 0.003; full first- and second-order statistics in Supplementary Table S5). The variable signs and temporal profiles of these second-order effects argue against assigning them uniquely to uncertainty, confidence or reward anticipation; we therefore interpret them more conservatively as nondirectional signals related to objective evidence strength. Together, the model comparisons and session-level inference show that pupil dynamics contain an animal-specific directional component aligned with behaviorally inferred nonlinear evidence weighting, alongside a distinct nondirectional component related to objective stimulus structure.

### Pupil-derived mappings recapitulate probability distortion and reveal its within-trial progression

As a more direct test of whether pupil activity reflected behavioral probability distortion, we reconstructed mappings from objective to subjective proportions using pupil responses and compared them with their behavioral counterparts. After removing event-related baseline components, we projected residual pupil activity onto the first-order response profiles from the Linear Objective model to reconstruct mappings across the seven objective stimulus proportions (Methods). For both S1 and S2, the resulting mappings reproduced the animal-specific direction of the behavior-derived deviations from objective proportions, displaced toward higher red proportions in Monkey R and higher green proportions in Monkey K (**Fig. 3a,b**). Pupil-derived distortion, quantified with the DI (the signed area between each reconstructed mapping and the chord connecting its 35% and 65% endpoints, here averaged over the delay period), was negative for both stimuli in Monkey R (S1: DI, −190.1; 95% CI [−216.2, −162.5]; S2: DI, −64.4; 95% CI [−86.8, −40.9]; both *P*_Holm_ = 0.002), but positive for both stimuli in Monkey K (S1: DI, 164.4; 95% CI [142.9, 185.6]; S2: DI, 155.1; 95% CI [115.8, 194.9]; both *P*_Holm_ = 0.002; Supplementary Table S6A). In simulations testing whether the reconstruction procedure could recover known distortions, the reconstructed mappings retained the imposed distortion directions, whereas a linear objective mapping yielded no spurious curvature (Supplementary Table S7A). The reconstructed distortions also did not depend on estimating templates from the same sessions. When pupil-derived mappings were reconstructed in held-out sessions using templates estimated only from training sessions, the characteristic distortion directions were preserved for both stimuli in both animals across all folds (Supplementary Methods; Supplementary Table S7B). These reconstructed mappings therefore provide model-based physiological estimates of the evidence representation.

**Fig. 3.**
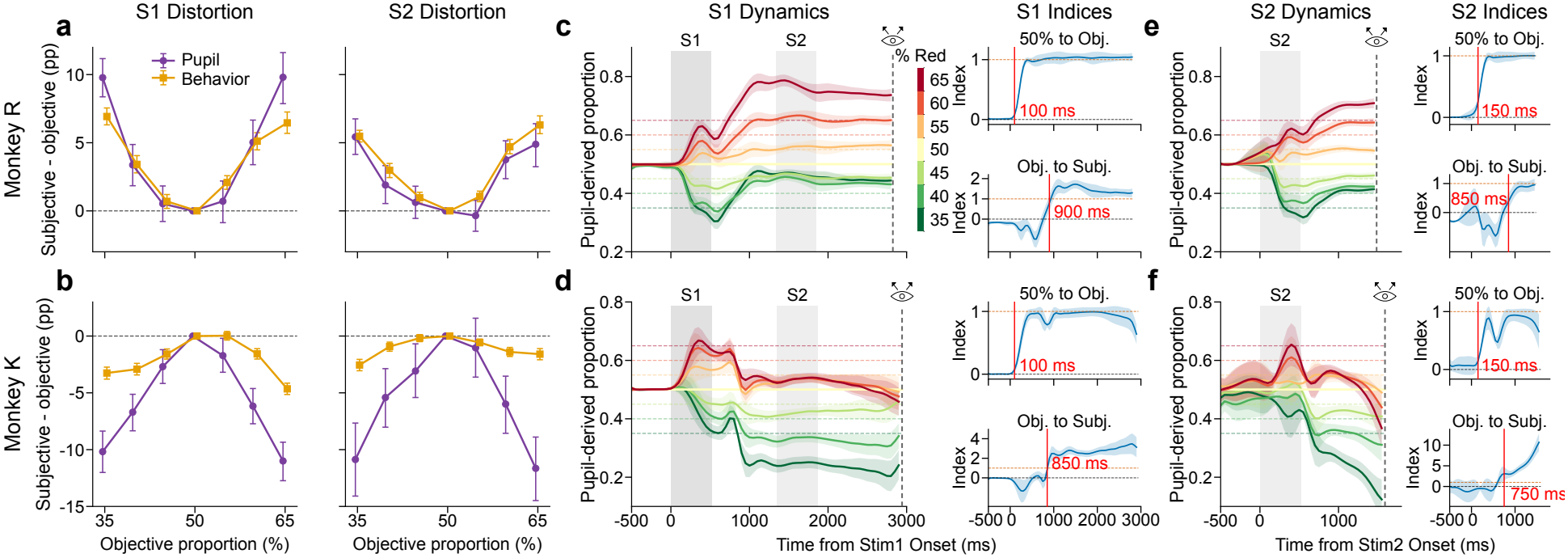
Pupil-derived reconstruction and temporal emergence of subjective evidence weighting. **a,b**, Behavior- and pupil-derived evidence mappings for S1 and S2 in Monkey R (**a**) and Monkey K (**b**). Orange squares show mappings derived from choice behavior, and purple circles show mappings reconstructed from pupil dynamics after excluding the presentation interval of the corresponding stimulus. Values show the difference between inferred and objective red proportions in percentage points (pp); the dashed horizontal line marks zero displacement from the objective mapping. Lines connect the full-data estimates, and error bars denote pointwise 95% CIs obtained by session-cluster bootstrap. **c–f**, Within-trial evolution of pupil-derived evidence mappings for Monkey R S1 (**c**), Monkey K S1 (**d**), Monkey R S2 (**e**) and Monkey K S2 (**f**). Within each panel, the left plot shows pupil-derived red proportions at the seven objective stimulus proportions, the upper-right plot shows projection from the neutral 50% profile toward the objective mapping, and the lower-right plot shows projection from the objective mapping toward the behavior-derived mapping. S1 and S2 panels are aligned to the onset of the corresponding stimulus. Stimulus-presentation bands and saccade markers follow the conventions in Fig. 2a,b. Colored horizontal dashed lines indicate the objective stimulus proportions. Curves show pooled decoder estimates, and colored bands denote pointwise 95% CIs obtained from 5,000 session-cluster bootstrap refits. Values of 0 and 1 in each projection index indicate the projected positions of its starting and target profiles, respectively. Red vertical lines and labels mark the first of at least two consecutive significant 50-ms bins (one-sided whole-session sign-flip tests with global maximum-statistic correction, corrected *P* < 0.05; Methods).

If behavior- and pupil-derived subjective proportions reflect a common underlying representation, their distortions should covary across sessions. Consistent with this, pupil-derived and behavioral distortion were positively correlated across recording sessions. For each stimulus, we correlated pupil elasticity *k*, the session-specific departure from the objective mapping (*k* = 0, objective mapping; *k* = 1, across-session pupil-derived mapping; Methods), with behavioral DI estimated independently from session-specific GAMs of choices. DI values were sign-reversed for Monkey R so that larger values indicated stronger distortion in each animal’s characteristic direction. Across all matched sessions, Monkey R showed a significant positive correlation for S2 but not S1, whereas Monkey K showed significant positive correlations for both stimuli after correction (Supplementary Table S8). The positive correlations were robust to sessions with extreme estimates. After excluding sessions in which either pupil elasticity or behavioral DI lay more than 3 s.d. from its respective mean, all four correlations remained positive, although only the Monkey K S2 correlation remained significant after correction (Supplementary Table S8). Pupil elasticity and behavioral distortion thus showed a consistent positive pattern of covariation, with statistical support for individual correlations dependent on the treatment of extreme session estimates.

Having linked pupil responses to animal-specific probability distortion, we next asked when this distortion became detectable within a trial. Time-varying evidence mappings, reconstructed across the seven objective stimulus proportions for S1 and S2 (Methods), revealed a two-stage progression from objective to subjective evidence (**Fig. 3c–f**). Before stimulus onset, the decoded profiles were concentrated near the neutral 50% reference; during stimulus presentation, they differentiated according to the objective stimulus proportions. After stimulus offset, the mappings progressively shifted toward the corresponding animal-specific behavior-derived mappings, toward higher inferred red proportions in Monkey R and higher inferred green proportions in Monkey K. We quantified these transitions with two predefined projection indices, a neutral-to-objective index measuring progression from the neutral profile toward the objective mapping and an objective-to-subjective index measuring subsequent progression toward the behavior-derived mapping. Objective-directed differentiation was first detected 100 and 150 ms after S1 and S2 onset, respectively, in both monkeys. Progression toward the behavior-derived mapping emerged later, during memory maintenance after stimulus offset and before target onset, with detected onsets of 900 and 850 ms after S1 and S2 onset in Monkey R and 850 and 750 ms in Monkey K (Supplementary Table S6B).

We examined whether choice-related pupil activity could contribute to the apparent temporal ordering. After accounting for choice fluctuations within matched stimulus conditions, the ordering was preserved, with onset estimates changing by at most 50 ms (Supplementary Methods; Supplementary Fig. S2; Supplementary Table S9). Recovery simulations further tested whether temporal smoothing and regularization could account for the separation between the two transitions. In simulations matched to the observed onsets, the largest shift toward earlier times across the tested decoder settings was smaller than the observed separation (Supplementary Methods; Supplementary Fig. S3; Supplementary Table S10). Pupil-derived representations thus showed early objective-directed differentiation followed by progression toward animal-specific behavioral mappings during the post-stimulus delay.

### Pupil representations of evidence vary with behavioral context

Having established that pupil responses to stimulus evidence reflected each animal’s color preference, we next examined the behavioral context dependence of these evidence-related signals. Specifically, we tested whether they differed between correct and error trials in both animals and whether they persisted when stimulus evidence was no longer needed to guide choice.

#### Behavioral performance

We extended the Quadratic Mix FIR-GLM by adding a main effect of trial accuracy, time-locked to S1 onset, and estimating first-order subjective-evidence coefficients separately for correct and error trials (Methods). Correct trials were associated with greater overall pupil dilation, even with the evidence coefficients free to differ between the two performance conditions (**Fig. 4a,b**, right plots). The main effect of accuracy was positive in both animals (Monkey R: signed AUC, 54.5; 95% CI [24.2, 86.4]; Monkey K: signed AUC, 107.2; 95% CI [79.1, 134.8]; both *P*_Holm_ = 0.003) and was likewise present in the model without the evidence-by-performance interaction (Supplementary Table S11).

**Fig. 4.**
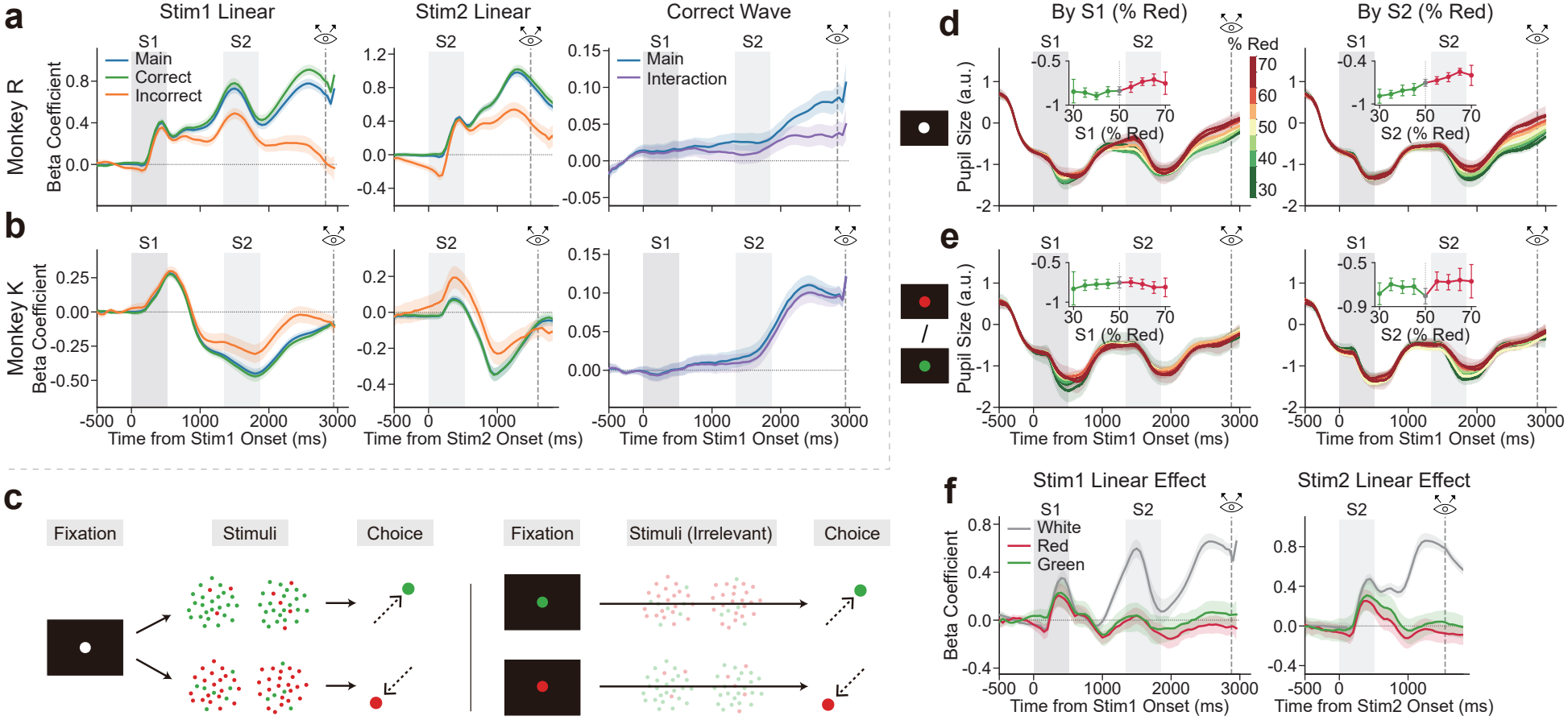
Pupil representations of evidence vary with behavioral context. **a,b**, Performance-dependent pupil encoding in Monkey R (**a**; 88 sessions) and Monkey K (**b**; 140 sessions). Left and middle plots show first-order subjective-evidence coefficients for S1 and S2. Blue traces show coefficients from the model containing an accuracy main effect but no evidence-by-performance interaction; green and orange traces show coefficients estimated separately for correct and error trials. Right plots show S1-aligned accuracy main-effect coefficients from the main-effect (blue) and interaction (purple) models; positive values indicate greater pupil dilation on correct trials. Ribbons denote pointwise 95% bootstrap CIs, estimated as in Fig. 2c,d. **c**, Directed-action control task in Monkey R. A white fixation cue required integration of S1 and S2, whereas red or green cues specified the rewarded target in advance, making stimulus evidence unnecessary for choice. The stimulus sequence and delay structure were the same as in the main dual-stimulus task. **d,e**, Model-free pupil responses during active discrimination (white cue; **d**; 40 eligible sessions) and instructed choice (red/green cues combined; **e**; 45 eligible sessions). Baseline-corrected responses are aligned to S1 onset and grouped by the objective red-dot proportion of S1 (left) or S2 (right), indicated by trace color. Trial responses were averaged within sessions (pooling red/green cues in **e**) and then equally across available sessions. Shading denotes pointwise 95% CIs across session means. Insets show mean pupil size from the corresponding stimulus onset to the mean saccade time; error bars denote 95% session-cluster bootstrap CIs (Methods). **f**, Time-resolved first-order objective-evidence coefficients in Monkey R (46 sessions), for S1 (left) and S2 (right). A unified FIR-GLM included shared event-related baseline responses and separate first-order coefficients for the white-, red- and green-cue conditions. Gray, red and green traces denote white-, red- and green-cue conditions, respectively. Ribbons denote pointwise 95% bootstrap CIs, as in **a,b.** Gray bands and vertical dashed lines follow the conventions in Fig. 2a,b.

Beyond this additive shift, the first-order subjective-evidence signal differed between correct and error trials (**Fig. 4a,b**, left and middle plots; Methods). In Monkey R, whose sustained first-order coefficient was positive, the correct-minus-error contrast was positive for both stimuli (S1: signed AUC, 797.9; 95% CI [658.1, 934.3]; S2: signed AUC, 347.5; 95% CI [253.0, 444.7]; both *P*_Holm_ = 0.003), whereas in Monkey K, whose characteristic coefficient was negative, the contrasts were negative for both (S1: signed AUC, −300.8; 95% CI [− 456.7, −149.0]; *P*_Holm_ = 0.003; S2: signed AUC, −141.3; 95% CI [− 242.5, −37.5]; *P*_Holm_ = 0.005). That is, despite opposite coefficient polarities, both animals expressed the first-order signal more strongly in their characteristic direction on correct than on error trials. Fivefold cross-validation supported both effects (Methods). Adding the main effect of accuracy to the base Quadratic Mix model improved held-out prediction (cumulative held-out log-likelihood gain: Monkey R, 1581.7; Monkey K, 6193.4), and allowing first-order subjective-evidence coefficients to differ between correct and error trials improved it further (additional gain: Monkey R, 4104.4; Monkey K, 654.9).

#### Task relevance

To test whether evidence-related pupil signals depended on task relevance, we compared active discrimination and instructed-choice conditions in Monkey R (**Fig. 4c**). As in the main dual-stimulus task, a white fixation cue (active discrimination) required the animal to integrate S1 and S2 to determine the correct target, whereas a red or green cue (instructed choice) specified the rewarded target in advance, making the subsequent evidence irrelevant to choice; stimulus sequence and delay structure were identical across conditions. In the active discrimination condition, model-free mean pupil size (Methods) increased with the objective proportion of red dots for both stimuli (**Fig. 4d**; S1: Pearson’s *r* = 0.858; 95% CI [0.387, 0.945]; *P*_Holm_ = 0.006; S2: *r* = 0.975; 95% CI [0.805, 0.992]; *P*_Holm_ = 0.0008). In the instructed-choice condition, neither trend reached significance after correction (**Fig. 4e**; S1: *r* = 0.069; 95% CI [−0.697, 0.675]; *P*_Holm_ = 0.943; S2: *r* = 0.623; 95% CI [− 0.187, 0.803]; *P*_Holm_ = 0.258; Supplementary Table S12A). This pattern suggests that pupil responses reflected Monkey R’s red preference more consistently when stimulus evidence was needed to guide choice.

To isolate this effect from temporally overlapping responses to task events, we fit a unified FIR-GLM across cue conditions and compared its first-order coefficients for objective evidence (**Fig. 4f**; Methods). In the active condition, the first-order coefficient was positive and sustained for both stimuli (S1: signed AUC, 785.5; 95% CI [626.6, 944.5]; S2: signed AUC, 702.2; 95% CI [627.6, 776.7]; both *P*_Holm_ = 0.004; Methods). In the instructed-choice conditions, by contrast, neither first-order coefficient differed significantly from zero after correction, whether the cue was red (S1: signed AUC, −93.3; 95% CI [−238.6, 70.6]; *P*_Holm_ = 0.713; S2: signed AUC, 15.9; 95% CI [−113.9, 140.7]; *P*_Holm_ = 1.000) or green (S1: signed AUC, 52.6; 95% CI [−183.8, 261.7]; *P*_Holm_ = 1.000; S2: signed AUC, 130.1; 95% CI [−55.4, 315.9]; *P*_Holm_ = 0.680). Direct paired comparisons confirmed larger signed AUCs in the active condition than in either instructed-choice condition, both for S1 (white-minus-red: signed AUC, 878.8; 95% CI [668.8, 1078.1]; white-minus-green: signed AUC, 732.9; 95% CI [463.1, 1016.5]; both *P*_Holm_ = 0.004) and for S2 (white-minus-red: signed AUC, 686.3; 95% CI [543.3, 834.4]; white-minus-green: signed AUC, 572.1; 95% CI [350.7, 795.3]; both *P*_Holm_ = 0.004; Supplementary Table S12B). Together with the accuracy results, these analyses show that pupil-linked evidence signals were expressed more strongly on correct trials and less strongly when stimulus evidence was no longer needed to guide choice.

### Probability distortion depends on task structure and develops with experience

The preceding analyses showed that pupil signals associated with probability distortion varied across behavioral conditions. We next asked whether behavioral distortion itself varied with task structure and experience, comparing distortion between the single- and dual-stimulus tasks and tracking its development as the animals learned the dual-stimulus task.

#### Single- vs. dual-stimulus tasks

Over the shared 35–65% evidence range, choice-derived mappings from the available single-stimulus training data showed weaker curvature than those estimated during stable dual-stimulus performance (**Fig. 5a,b**; Methods). In the single-stimulus task, behavioral DI was negative in Monkey R (DI, −47.85; 95% CI [−61.75, −32.49]) but close to zero in Monkey K (DI, −4.85; 95% CI [−26.67, 16.79]). Direct comparisons confirmed stronger probability distortion in the dual- than in the single-stimulus task. The difference in DI between tasks (dual minus single) was negative in Monkey R (S1: −64.18; 95% CI [−85.29, −44.57]; S2: −51.07; 95% CI [−70.17, −32.65]; both *P*_Holm_ = 0.0008), whereas it was positive in Monkey K (S1: 74.94; 95% CI [51.79, 99.15]; S2: 42.03; 95% CI [18.28, 65.54]; both *P*_Holm_ = 0.0008; Supplementary Table S13A).

**Fig. 5.**
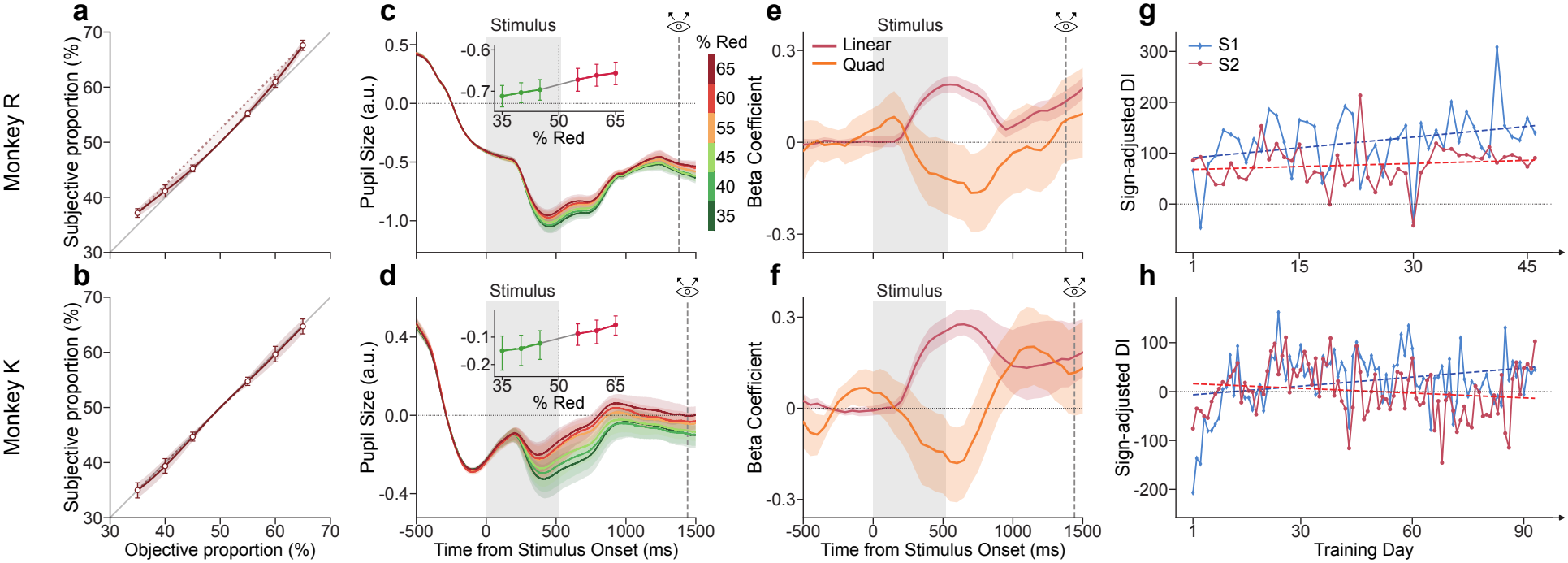
Probability distortion depends on task structure and develops with experience. **a,b**, Behavioral evidence mappings during the single-stimulus task in Monkey R (**a**; 57 sessions) and Monkey K (**b**; 26 sessions). Curves and open symbols show subjective red proportions estimated from choices using a GAM; shading and error bars denote pointwise 95% session-cluster bootstrap CIs. The gray identity line and dotted reference chords for the distortion index (DI) are as in Fig. 1f,g. **c,d**, Baseline-corrected single-stimulus pupil responses in Monkey R (**c**; 57 sessions) and Monkey K (**d**; 26 sessions). Responses are aligned to stimulus onset, and trace colors indicate objective red-dot proportion. Shading denotes pointwise 95% session-cluster bootstrap CIs. Insets show pooled trial-mean pupil size from stimulus onset to the direct paired mean saccade time; error bars denote 95% session-cluster bootstrap CIs. Solid inset lines connect condition means; dashed lines show separate linear fits below and above 50%. **e,f**, Time-resolved single-stimulus FIR-GLM coefficients in Monkey R (**e**; 57 sessions) and Monkey K (**f**; 26 sessions). Red and orange traces show the subjective first-order and objective second-order coefficients, respectively. Ribbons denote pointwise 95% bootstrap CIs, estimated as in Fig. 2c,d (Methods). **g,h**, Sign-adjusted behavioral DI during dual-stimulus training in Monkey R (**g**; 46 recording dates) and Monkey K (**h**; 93 recording dates). Blue and red symbols and connecting lines show S1 and S2 DI, respectively; dashed lines show linear fits. Training day denotes the chronological order of recorded dates. For plotting and inference, DI was sign-reversed for Monkey R and retained its original sign for Monkey K, so that larger values indicated stronger distortion in each animal’s characteristic direction. In **c–f**, gray bands mark stimulus presentation, and vertical gray dashed lines indicate the mean saccade time.

We also asked whether pupil responses continued to reflect stimulus evidence when behavioral distortion was weaker. Despite the weaker (Monkey R) or absent (Monkey K) distortion in the single-stimulus task, evidence-dependent pupil modulation remained robust. Mean pupil size, averaged from stimulus onset to the mean saccade time (Methods), increased with the objective proportion of red dots in both animals (**Fig. 5c,d**; Monkey R: Pearson’s *r* = 0.996; 95% CI [0.932, 0.997]; Monkey K: *r* = 0.996; 95% CI [0.963, 0.998]; both *P*_Holm_ = 0.0004). In a Quadratic Mix FIR-GLM fit to the single-stimulus data, the first-order coefficient for subjective evidence had a positive signed AUC in both animals (**Fig. 5e,f**; Monkey R: signed AUC, 135.69; 95% CI [109.18, 163.04]; Monkey K: signed AUC, 223.65; 95% CI [156.50, 315.82]; both *P*_Holm_ = 0.002). By contrast, the signed AUC of the second-order coefficient for objective evidence did not differ significantly from zero in either animal (Monkey R: signed AUC, −67.11; 95% CI [−198.70, 69.03]; *P*_Holm_ = 0.687; Monkey K: signed AUC, 21.44; 95% CI [−123.94, 156.54]; *P*_Holm_ = 0.718; Supplementary Table S14). Across both model-free and FIR analyses, evidence-dependent pupil modulation thus had the same polarity across tasks in Monkey R but opposite polarities in Monkey K, whose pupil responses increased with red evidence in the earlier single-stimulus dataset but with green evidence in the later dual-stimulus dataset.

#### Effects of experience

Task structure covaried with recording period and training history, preventing a unique attribution of the cross-task differences to task demands or experience. We therefore examined whether the behavioral DI differences persisted in comparisons that reduced this temporal confound. In Monkey R, single-stimulus training preceded dual-stimulus training without temporal overlap, whereas Monkey K’s single-stimulus sessions were interleaved with acquisition of the dual-stimulus task, permitting such comparisons only in Monkey K. In that animal, the single-stimulus DI did not change significantly after dual-stimulus training began (−12.16 before vs. −5.62 after; difference, 6.54; 95% CI [−35.70, 46.73]; change in absolute DI, −6.54; 95% CI [−26.84, 33.57]; both Bonferroni-adjusted *P* = 1.000). During the overlapping recording period, S1 distortion remained greater in the dual- than in the single-stimulus task (difference in DI, dual minus single, 40.93; 95% CI [5.95, 81.52]; one-sided *P*_Holm_ = 0.020), whereas the S2 contrast was not significant (difference, −8.40; 95% CI [−45.14, 31.29]; one-sided *P*_Holm_ = 0.695; Supplementary Table S13B,C). These controls suggest that Monkey K’s greater S1 distortion in the dual-stimulus task was not solely attributable to accumulated training or elapsed time.

We then asked whether distortion developed during acquisition of the dual-stimulus task and whether this change was greater for S1, which required longer maintenance (**Fig. 5g,h**; Methods). S1 distortion increased significantly across recorded training days in Monkey K (slope, 0.62 per recorded training day; 95% CI [0.17, 1.06]; *P*_Holm_ = 0.029; *n* = 93 dates; behavioral DI sign-reversed for Monkey R throughout, so that positive slopes indicate increasing distortion in each animal’s characteristic direction), whereas Monkey R’s positive slope did not reach the corrected significance threshold (slope, 1.41; 95% CI [0.12, 2.70]; *P*_Holm_ = 0.100; *n* = 46 dates). No corrected S2 trend was detected in either animal (Monkey R: slope, 0.41; 95% CI [−0.48, 1.29]; *P*_Holm_ = 0.358; Monkey K: slope, −0.33; 95% CI [−0.72, 0.07]; *P*_Holm_ = 0.217). Direct comparisons of the two trajectories showed a significantly lower slope for S2 than for S1 in Monkey K (difference, S2 minus S1, −0.94; 95% CI [−1.62, −0.26]; *P*_Holm_ = 0.013) but not in Monkey R (difference, −1.00; 95% CI [−2.41, 0.41]; *P*_Holm_ = 0.166; Supplementary Table S15). All four slope directions were preserved after omitting individual dates, although no trend survived correction in the alternative sensitivity tests (Supplementary Table S16). Together, the cross-task comparisons show that probability distortion depends on task structure, and the acquisition trajectories suggest that it increases with training, particularly for S1.

## Discussion

Probability distortion is typically inferred retrospectively from final choices. Here, we inferred nonlinear weighting of frequency evidence from choices and traced its expression in continuous pupil dynamics. Choice-derived mappings predicted pupil responses better than objective stimulus proportions, and mappings reconstructed from pupil dynamics recovered corresponding animal-specific distortions. Critically, pupil-derived representations initially differentiated according to the objective evidence axis and subsequently progressed toward the behavioral mappings during post-stimulus maintenance. These findings extend the concept of probability weighting beyond a static input–output transformation: subjective evidence was not fully expressed at sensory encoding, but emerged progressively within the decision process. More generally, they suggest that latent decision variables can be dynamically constructed from initially more veridical sensory representations.

Unlike the classic inverse-S-shaped probability weighting function described by prospect theory (Kahneman & Tversky, 2013; Tversky & Kahneman, 1992), the probability distortion we observed exhibits an idiosyncratic, asymmetric geometry. Specifically, equal increments in objective proportion produced asymmetrical changes in choice probability, with local sensitivity increasing toward each animal’s preferred color: the red-dominant side in Monkey R and the green-dominant side in Monkey K. This asymmetry cannot be explained by a simple stimulus-independent choice bias or a uniform change in overall gain. Instead, both the nonlinear mappings and local-gradient analyses indicate a redistribution of sensitivity across evidence space, suggesting that distortion may reflect nonuniform allocation of representational precision rather than a uniform loss of accuracy. The opposite distortion directions in the two animals further suggest that the transformation from objective to subjective proportions need not follow a universal psychophysical function. Rather, similar objective evidence may be embedded in different internal evidence coordinate systems shaped by individual experience, priors, reward history, or learned decision policies. The corresponding animal-specific curvature was also recovered from pupil dynamics, linking these individualized behavioral mappings to physiological variation expressed during decision formation. Although these frequency mappings may share computational principles with probability weighting in risky choice, they operate on perceptual evidence rather than the explicit weighting of outcome probabilities. Furthermore, because our stimuli sampled only the 35–65% interval, the present results establish robust local nonlinearity without determining the global mapping across the full range of stimulus proportions. Because bounded-representation accounts suggest that the stimulus range itself can shape the evidence mapping (Zhang et al., 2020), comparing these same central stimulus levels across different statistical contexts will be an important future test of whether the observed curvature is a stable feature of a broader mapping or dynamically adjusts to the environment in which evidence is evaluated.

The temporal progression from objective to subjective coding further suggests that working memory is not merely a passive store of sensory information. Sequential integration requires S1 to remain available after stimulus offset so that it can later be combined with S2. Earlier MEG work linked the rapidly encoded frequency and representational-uncertainty signals to individual differences in behavioral distortion (Ren et al., 2021). Our results extend this framework by revealing how these representations dynamically evolve across the presentation and maintenance stages of the same decision. Specifically, we demonstrate that the behavioral mapping is not merely an endpoint phenomenon; for S1, the pupil-derived profile initially tracked objective proportions but progressively moved toward the idiosyncratic behavioral mapping before S2 even appeared. This indicates that while the first evidence sample was being silently retained for later integration, its physiological representation was already undergoing a dynamic structural transformation. Although an existing distorted representation could become more detectable as stimulus-driven contributions to the pupil response subside—meaning this temporal ordering does not establish the exact neural onset of distortion— our findings place the physiological expression of probability distortion within the memory maintenance period.

The neural mechanisms underlying this transformation from objective to subjective evidence remain largely unresolved. Electrophysiological studies in nonhuman primates have identified representations of sensory evidence, accumulated likelihood, and decision variables across sensory, frontoparietal, and subcortical circuits (Ding & Gold, 2010; Langlois, Charlton, & Goris, 2025; Mante, Sussillo, Shenoy, & Newsome, 2013; Yang & Shadlen, 2007; Yates, Park, Katz, Pillow, & Huk, 2017; Zhou & Freedman, 2019; Zhou et al., 2021). Moreover, subjective probability weighting has been identified in reward-related neural populations during risky choice (Imaizumi et al., 2022). However, the presence of these representations does not establish where nonlinear evidence transformations originate, how they evolve across neural circuits, or whether they causally contribute to behavioral distortions. The temporal progression observed here raises the possibility that subjective evidence emerges through recurrent computations within working-memory networks (Panichello, DePasquale, Pillow, & Buschman, 2019), potentially involving interactions between sensory and association cortices. Consistent with this possibility, previous studies have linked prefrontal population dynamics to systematic biases in remembered sensory information (Barbosa et al., 2020). Alternatively, distortions may originate during sensory encoding and become amplified or more explicitly expressed in downstream decision circuits (Nienborg & Cumming, 2009). Distinguishing these possibilities will require simultaneous multi-area neural recordings and temporally targeted perturbations to determine whether manipulating the geometry of neural evidence representations during memory maintenance produces corresponding changes in behavioral distortion. Our findings provide a temporal framework for investigating the neural circuits and computations through which objective sensory evidence is transformed into subjective decision variables.

Beyond its neural implementation, an important question is why the brain transforms objective evidence into a distorted subjective representation. Resource-limited and efficient-coding accounts propose that systematic probability distortions arise when finite representational capacity constrains the encoding and maintenance of decision-relevant information (Polanía et al., 2019; Zhang et al., 2020). Our findings are consistent with this framework, suggesting that the nonlinear transformation from objective to subjective proportions may serve as an experience-dependent compression strategy shaped by working-memory demands. This interpretation is supported by the contrast between task structures and the developmental trajectory observed during training. In the single-stimulus task, where retention times are short and integration is absent, evidence representations remained closer to objective linearity. Conversely, in the sequential dual-stimulus task, early evidence (S1) must survive a prolonged maintenance period. Tracking acquisition of the dual-stimulus task suggests that subjects may progressively learn to compress S1 into a distorted format; whether this reduces metabolic cost or information loss remains to be tested. Furthermore, complementary pupillary observations indicate that the physiological expression of this evidence weighting is highly context dependent. The pupil-linked evidence signal was markedly attenuated when the stimuli were irrelevant for reward selection but was expressed more robustly during correct, actively engaged trials. These findings suggest that the autonomic representation of sensory evidence is dynamically gated by behavioral relevance and task engagement. While resolving the exact development of this strategy remains challenged by overlapping task histories, these condition-dependent pupillary dynamics align with an active resource allocation process. Establishing a fully testable resource-based account will require future models to formally quantify the adaptive trade-off between representational capacity, memory retention costs, and decision performance.

Beyond estimating probability distortion from final choices, our approach demonstrates that nonlinear evidence mappings can be reconstructed from peripheral autonomic signals without using choice-derived mappings as inputs. Previous work has decoded probability weighting from invasive recordings of reward-circuit activity (Imaizumi et al., 2022). Our findings show that non-invasive pupil recordings, commonly used to index arousal, effort and uncertainty, can likewise reveal structured information about latent decision variables. Cross-fitted reconstruction and null-recovery simulations supported the recovered nonlinear mappings: the characteristic distortion directions were preserved in held-out sessions using templates estimated from training sessions, and fixed-template simulations did not generate systematic curvature under the tested objective-linear null. Time-resolved analyses further revealed the within-trial progression from objective to subjective evidence representations. Pupillometry may therefore serve as a sensitive, non-invasive window into latent computations unfolding during decision-making. This approach could be particularly valuable when explicit reports are sparse, delayed, or unavailable. More broadly, these findings suggest that peripheral physiological signals can provide access to structured internal computations rather than simply indexing global brain state.

Several limitations constrain these interpretations. First, modeling assumptions, temporal smoothing and slow pupil dynamics limit how precisely pupil-based reconstruction can establish the timing of underlying neural computations. Second, pupil activity combines sensory, cognitive, autonomic and motor influences, so the reconstructed patterns cannot be attributed uniquely to a particular computation or neural source. In particular, stimulus proportion covaried with chromatic composition, and post hoc photometry documented a luminance difference between the red and green settings used in the stable dual-stimulus recordings (Supplementary Table S4), leaving possible sensory contributions despite the correspondence with behavior and variation across contexts. Finally, extensive repeated measurements supported precise within-animal estimates, whereas two macaques provide limited evidence about variation across individuals. Studies in additional animals would test generalizability, while matched task manipulations and simultaneous pupil and neural recordings would help identify when and where the distorted representations arise.

Together, these findings recast probability distortion from a static psychophysical mapping inferred after choice into a dynamically constructed internal representation. Objective evidence was initially expressed in a relatively veridical form, followed during memory maintenance by an individualized subjective evidence code. The behavioral distortion varied with task demands and experience, suggesting that distortion may reflect learned, task-dependent redistribution of representational precision rather than a generic perceptual bias. By recovering the evolving geometry of this latent variable from continuous pupil dynamics, our results further establish the pupil as a peripheral, non-invasive window into the computations that transform sensation into subjective evidence and ultimately into choice.

## Methods

### Animals

Experiments were conducted in two male rhesus macaques (*Macaca mulatta*), aged 4–6 years (Monkey K) and 5–7 years (Monkey R) during the study, with body weights of 8–11 kg. The monkeys were individually housed in cages under a 12-h light/dark cycle. Behavioral training and experimental recordings were conducted exclusively during the light phase. Each animal was implanted with a head post for head fixation. Water access was restricted during training and recording periods, and supplemental water was provided outside task sessions. All training, surgical and experimental procedures were approved by the Peking University Animal Care and Use Committee.

### Experimental setup and recording

During training and recording sessions, monkeys sat with their heads fixed in a custom-made primate chair inside a dark experimental enclosure. Stimuli were presented against a black background on a 27-inch color LCD monitor (BenQ EX2710S; 1920×1080 pixels; refresh rate, 60 or 100 Hz; viewing distance, 65 cm). MonkeyLogic (https://monkeylogic.nimh.nih.gov/), running in MATLAB R2021b, controlled stimulus presentation, task events and reward delivery and acquired behavioral and eye-tracking data. MonkeyLogic version 2.2.24 was used through 29 April 2024 and version 2.2.45 thereafter. Juice was delivered through a peristaltic pump.

Gaze position and pupil size were measured using optical eye trackers of the same manufacturer and model (Jsmz EM2000R, Beijing Jasmine Science & Technology, Co.). Analog signals from both eyes were acquired and stored by MonkeyLogic at 1000 Hz. Nine-point gaze calibration was performed before each session, and calibration was repeated if a noticeable positional offset was observed during recording. Gaze coordinates were expressed in degrees of visual angle relative to the fixation point. Task-event timestamps were recorded by MonkeyLogic at display-refresh boundaries, using the same time base as eye-data acquisition, and were not independently verified with a photodiode.

### Behavioral tasks

#### Dual-stimulus task

Monkeys judged whether red or green dots were more numerous across two sequentially presented dot arrays and reported their choice with a saccade to the correspondingly colored target. Each array contained red and green dots. The red-dot proportions for the two arrays were drawn independently with equal probability from seven levels (35, 40, 45, 50, 55, 60 and 65%). The rewarded target matched the color with the greater overall proportion across the two arrays; when the overall red proportion was 50%, the rewarded color was selected independently with equal probability before each trial. Stimulus conditions were independently resampled after errors or aborted trials.

Dot arrays were 3.5–4.5° in diameter and contained 204–338 dots at a constant density. Each dot was a square with a side length of 0.15°. Arrays remained static during presentation; dot positions and color assignments were generated anew for each stimulus in each trial. Dot counts were obtained by rounding the total number of dots multiplied by the nominal proportion of the more numerous color, with the remaining dots assigned to the other color. Stimulus position was fixed within each session and selected according to the receptive fields of neurons recorded in that session. Eccentricity ranged from 4 to 9°, and polar angle ranged from 90 to 248°, with 0° to the right and angles increasing counterclockwise. S1 and S2 were matched in size and location. Choice targets were positioned on opposite sides of fixation, each 8° from fixation, along an axis orthogonal to the line connecting fixation and the stimulus center. Target diameter was 1.5° in Monkey K and 1° in Monkey R.

Each trial began with 500 ms of central fixation. During formal dual-stimulus recordings, the fixation-window radius was 3.5–4.5° in Monkey R and 3–3.5° in Monkey K. Monkeys maintained fixation until fixation-point offset. S1 and S2 were then presented in sequence; each had a programmed duration of 500 ms and was followed by a delay drawn independently with equal probability from 600 to 1000 ms in 50-ms steps. After the second delay, a red and a green target appeared simultaneously, with colors independently assigned to the two positions with equal probability on each trial. The fixation point disappeared approximately one display frame after target onset in Monkey R and 230–250 ms later in Monkey K; the latter delay was introduced to discourage premature saccades. Trials were terminated without reward if fixation was broken before fixation-point offset. Following offset, monkeys had 2000 ms to make a choice. Juice reward required gaze to enter the correct-target window (radius, 3.5–4.5° in Monkey R and 4° in Monkey K) and satisfy the session-specific target-hold requirement. The durations reported above are the values set in the task program. Analyses used the event timestamps recorded by MonkeyLogic to align pupil responses and calculate intervals between events.

#### Context-dependent task

After the main recording sessions had ended, Monkey R was trained on a context-dependent variant of the dual-stimulus task. Fixation-point color was selected on each trial according to session-specific probabilities to specify the task rule: a white cue required integration of the two arrays, whereas a red or green cue specified the rewarded target in advance, regardless of the stimulus evidence. Red-dot proportions spanned nine levels (30, 35, 40, 45, 50, 55, 60, 65 and 70%). Stimulus position was chosen arbitrarily for each session and held fixed. The fixation-window radius was 3.7–5°, and the target-window radius was 4°. The stimulus sequence, delays and choice procedure followed the main dual-stimulus task. Behavioral and pupil data from this training were used for the task-relevance analyses in Fig. 4.

#### Single-stimulus task

In the single-stimulus task, monkeys reported the majority color in one dot array by making a saccade to the corresponding target. Red-dot proportion was sampled independently with equal probability from ten levels (15, 25, 35, 40, 45, 55, 60, 65, 75 and 85%), or a session-specific subset. For comparison with the dual-stimulus task, analyses were restricted to trials with red-dot proportions between 35% and 65%, inclusive. The array contained 150 dots within a diameter of 3° in Monkey K and 204 dots within a diameter of 3.5° in Monkey R. Dot size and the generation of static dot positions and colors followed the dual-stimulus procedure. Stimulus position was fixed within session according to training stage: eccentricity was 0 or 5° and polar angle was 90° in Monkey K; the corresponding ranges were 4–7° and 90–225° in Monkey R. Targets were positioned on opposite sides of fixation along an axis orthogonal to the stimulus axis, at an eccentricity of 10°, and were 1° in diameter.

Initial fixation and stimulus presentation each had a programmed duration of 500 ms. The post-stimulus delay was fixed within session at 200–1000 ms, depending on training stage. The fixation point disappeared approximately one display frame after target onset in Monkey R. Monkey K’s main single-stimulus dataset used programmed fixation-offset delays of 150–350 ms to discourage premature saccades, with a zero-delay setting also used in some trials. The fixation-window radius was 3° in Monkey R and 2.5° in Monkey K’s initial single-stimulus series; Monkey K’s later single-stimulus series used radii of 2.5–3°. Randomized red/green target positions, termination following fixation breaks, resampling of conditions after errors or aborted trials and the 2000-ms choice window followed the dual-stimulus procedure. Reward required gaze to enter a 4°-radius window around the correct target. The target-hold duration was 500 ms in all sessions used for the main single-stimulus analyses; additional settings were used in the later recordings included in the temporal controls.

#### Task training

Training began with the single-stimulus task using red-dot proportions of 0% and 100%. Intermediate levels were introduced progressively according to performance, ending with the most difficult levels, 45% and 55%. The initial post-stimulus delay was 200 ms; stimulus eccentricity was 0° in Monkey K and 4° in Monkey R, with a polar angle of 90°. Once all proportion levels had been introduced and performance was judged stable, the delay and stimulus eccentricity were progressively increased. In Monkey R, stimulus polar angle was also progressively rotated. The parameter ranges are given in Single-stimulus task. Eligible single-stimulus recordings were used for the behavioral and pupil analyses in Fig. 5a–f.

Dual-stimulus training followed initial single-stimulus training. The two training periods did not overlap in Monkey R; in Monkey K, single-stimulus sessions continued during acquisition of the dual-stimulus task. Initial dual-stimulus trials used proportions far from 50% for both arrays and for their overall mean. Training then used the seven red-dot proportion levels of the main dual-stimulus task, initially excluding combinations with an overall red proportion of 50%. Delays and stimulus eccentricity were progressively increased, and stimulus polar angle was progressively rotated. During dual-stimulus training, fixation-window radii were 3–3.5° in Monkey R and 2.5–4° in Monkey K; target-window radii were 4° in both animals. During the analyzed acquisition period, the required target-hold duration was 500 ms in Monkey R; in Monkey K, it was either 200 or 500 ms. Eligible dual-stimulus training data were used for the acquisition analyses in Fig. 5g,h. Completion of dual-stimulus training was based on the experimenters’ assessment of performance, without a prespecified quantitative stopping criterion. The craniotomy performed in preparation for electrophysiological recordings defined the operational boundary between training and formal recording: pre-surgery sessions were classified as training, and subsequent formal recording sessions provided the main behavioral and pupil dataset. This post-training dataset is termed the stable dual-stimulus dataset.

### Stimulus colors and post hoc luminance measurements

Three red–green RGB pairs were used across task stages (Supplementary Table S4B). Stable dual-stimulus recordings in both animals used red (0.7, 0, 0) and green (0, 0.55, 0). RGB values are reported as nominal inputs to MonkeyLogic on a 0–1 scale; the program converted these inputs to integer values from 0 to 255 for display. Within each session, the same red and green settings were used for the dots, choice targets and, where present, red or green fixation cues.

After data collection, luminance was measured using an LS-150 luminance meter (KONICA MINOLTA) on the monitor used for formal recordings, retaining its experimental display settings. Uniform circular color patches were presented at the center of a black background using the same MonkeyLogic presentation procedure as in the tasks. The meter was positioned at screen-center height, 65 cm from the screen, and aimed at the patch center. Ten readings were obtained for each of the five distinct RGB settings (Supplementary Table S4A). The task colors were not luminance-matched, and no gamma calibration was performed. Post hoc luminance measurements were obtained only from the monitor used for formal recordings.

### Data preprocessing

A recording session was defined by its recording date and recording number. During required fixation periods, left-eye gaze position was checked at each display refresh. Blink-related tracking loss that placed the estimated gaze outside the required window triggered trial termination; very brief blinks between checks could escape detection. Only trials ending in a completed correct or error choice were included in behavioral and pupil analyses. Aborted trials, premature responses, fixation breaks during stimulus presentation or delay epochs, choice timeouts and incomplete target fixations were excluded. No additional offline blink detection or interpolation across blink-related signal gaps was applied to the stored pupil traces. Dataset composition and counting units are reported in Supplementary Table S17; stable dual-stimulus sample sizes and event intervals are reported in Supplementary Table S18.

Primary pupil analyses used the left-eye pupil-size signal, stored as unconverted analog voltage, and a subtractive baseline correction. Pupil-response amplitudes were analyzed in the original analog-signal units. The baseline comprised the 500 ms immediately preceding S1 onset. Trials with fewer than 250 finite baseline samples were excluded from pupil analyses. For retained trials, the mean of the finite baseline samples was subtracted from the entire pupil trace. The resulting baseline-corrected signal was used for the pupil analyses below. Sensitivity to eye selection was assessed by repeating the core stable dual-stimulus pupil analyses using right-eye recordings (Supplementary Methods; Supplementary Figs. S4, S5; Supplementary Tables S19, S20, S21).

Choice-saccade onset was identified offline from left-eye position. Horizontal and vertical velocities were calculated by two-point differentiation and smoothed with a 20-sample moving average before calculating two-dimensional speed. For each trial, the velocity threshold was the larger of 30°/s and twice the standard deviation of speed samples below 50°/s. Candidate saccades were intervals after target onset during which speed exceeded this threshold for at least 12 ms. To exclude small eye movements preceding the choice saccade, candidates also had to satisfy an amplitude criterion ≥*a* and an endpoint distance from fixation > *r*. Threshold pairs (*a, r*), in degrees, were tried in the order (3, 4), (3, 3.5), (2.5, 4), (2.5, 3.5), (2, 4) and (2, 3.5). For the first pair yielding an eligible candidate, onset was the first velocity-threshold crossing of the earliest eligible saccade. Detection was marked unsuccessful if no candidate met any threshold pair. Subsequent analyses used the stored onset estimates; mean event intervals used trials with finite timestamps for both defining events.

### Statistics and reproducibility

Models were fitted and effects estimated separately for each monkey. Multiple-comparison correction included tests from both monkeys where specified. Sample sizes and counting units for individual analyses are reported in the corresponding Results, figure legends and supplementary tables. Session-cluster bootstraps resampled complete recording sessions, as defined in Data preprocessing. For a dataset containing *N* sessions, each draw sampled *N* sessions with replacement and retained all their eligible trials. Repeatedly selected sessions contributed with their sampling multiplicity. Shared session draws were used for paired contrasts; cross-task comparisons sampled sessions independently within each task. The number of draws, model refitting steps and analysis-specific exclusions are specified below.

Unless otherwise stated, bootstrap 95% CIs were the 2.5th and 97.5th percentiles of valid bootstrap estimates. Intervals displayed along curves were pointwise, not simultaneous confidence bands. For a signed statistic *T*, empirical bootstrap probabilities relative to zero were calculated from *B* valid draws as

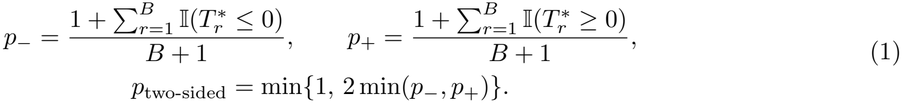

Here, I is the indicator function. The +1 correction prevented zero empirical probabilities. For the directional alternative *T* > 0, the one-sided probability was *p*_−_. Tests were two-sided unless a directional alternative is specified in the corresponding analysis. Confirmatory test families used Holm correction at *α* = 0.05, except for the Bonferroni correction specified for the single-task temporal control. CIs were not adjusted for multiplicity. Session-level correlation and acquisition-trend inference, and the maximum-statistic permutation procedure for temporal onsets, are described separately below. Cross-validated likelihood differences summarized predictive performance descriptively and were not assigned inferential *P* values.

The current analysis and validation environment used Python 3.8.18, NumPy 1.24.3, SciPy 1.10.1, pandas 2.0.3, pyGAM 0.9.1, statsmodels 0.14.1, Patsy 1.0.1, h5py 3.11.0 and Matplotlib 3.7.5. GAM fitting used pyGAM, numerical optimization used SciPy, and regression-based statistical analyses used SciPy and statsmodels.

### Behavioral modeling

Behavioral analyses excluded trials with missing stimulus or choice information. Choices were coded as *y* = 1 for red and *y* = 0 for green, and stimulus strength was defined by the red-dot proportion, expressed as a percentage.

#### Model-free choice analysis

The pooled proportion of red choices across completed-choice trials was

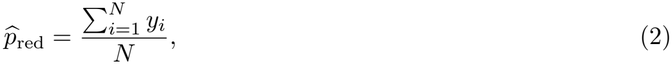

where *N* was the number of completed binary-choice trials, each contributing equally to the estimate. Uncertainty was estimated from 10,000 session-cluster bootstrap samples, recomputing the pooled proportion from all trials in each draw.

We next calculated the observed proportion of red choices separately for each stimulus condition. For the dual-stimulus task, this produced a 7 × 7 choice matrix corresponding to the 49 combinations of first-stimulus red-dot proportion (*S*_1_) and second-stimulus red-dot proportion (*S*_2_). The condition-wise choice proportions were linearly interpolated onto a regular 100×100 grid spanning 35–65% red dots along each stimulus dimension. The resulting surface provided a model-free estimate of

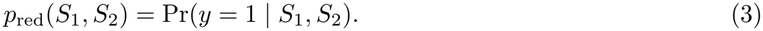

The contour at *p*_red_ = 0.5 was taken as the empirical choice boundary. For visualization, the line *S*_1_ + *S*_2_ = 100 was also shown as the boundary expected for an unbiased observer assigning equal, constant gain to the two stimuli.

To characterize local changes in choice probability across the empirical decision surface, we calculated the magnitude of the spatial gradient:

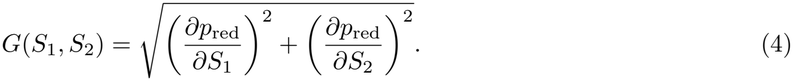

The partial derivatives were approximated by finite differences using the interpolation grid’s stimulus-proportion coordinates, expressed as percentages. Thus, *G* had units of choice probability per stimulus percentage point, rather than per grid index.

We separately averaged *G* over regions in which the interpolated red-choice probability was greater than 0.5 and regions in which it was less than or equal to 0.5. Their difference,

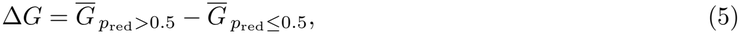

provided a model-free measure of asymmetry in local choice sensitivity between the red-choice and green-choice regions. Positive values indicated a greater mean gradient in the red-choice region, whereas negative values indicated a greater mean gradient in the green-choice region.

For visualization, gradient magnitude was additionally averaged within red-choice probability bins of width 0.02, with bin centers spanning *p*_red_ = 0.30 to 0.70. These binned values provided a descriptive gradient profile as a function of the local probability of choosing red.

Uncertainty in the gradient contrast and binned gradient profile was estimated using 10,000 session-cluster bootstrap samples, recomputing the choice surface, gradient and summaries in each draw. Pointwise percentile intervals for the gradient profile were displayed only for bins with finite estimates in at least 80% of draws.

#### Linear choice models

We first fitted linear logistic choice models to estimate overall sensitivity to stimulus evidence and, in the dual-stimulus task, the relative contributions of the two stimuli. For the dual-stimulus task, the probability of a red choice was described by

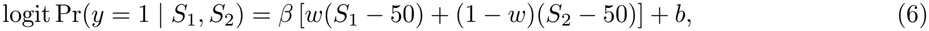

where *w* was the relative weight assigned to the first stimulus, 1−*w* was the weight assigned to the second stimulus, *β* was the overall sensitivity to stimulus evidence, and *b* was a stimulus-independent choice bias. The corresponding log-odds slopes were *a*_1_ = *βw* for the first stimulus and *a*_2_ = *β*(1−*w*) for the second stimulus. We constrained 0 < *w* < 1 and *β* > 0. For the single-stimulus task, the corresponding model was

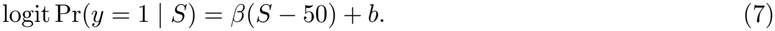

The linear models were fitted by maximum likelihood using the L-BFGS-B optimization algorithm with multiple initial parameter values. Among solutions with finite parameter estimates and objective values, the solution with the lowest negative log-likelihood was retained. The fitted linear models were used both to characterize stimulus weighting and to establish the log-odds-to-stimulus scaling required for the generalized additive model inversion described below.

#### Generalized additive choice models

To allow choice sensitivity to vary nonlinearly with objective stimulus strength, we fitted logistic generalized additive models (GAMs). For the dual-stimulus task, the model was

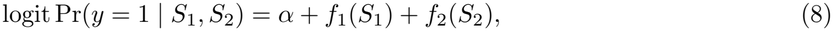

where *α* was the model intercept and *f*_1_ and *f*_2_ were separate penalized smooth functions describing the log-odds contributions of S1 and S2. The model was additive and contained no S1–S2 interaction.

For the single-stimulus task, the corresponding model was

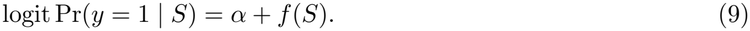

For the pooled stable dual-stimulus and single-stimulus fits, each smooth term used seven spline basis functions; session-specific and acquisition-date fits used six per stimulus. The basis size and smoothing penalty (*λ* = 0.6) were held fixed across full-data and bootstrap fits. GAMs were fitted by penalized maximum likelihood using `pyGAM`.

Supplementary analyses compared alternative functional forms and lapse models on held-out sessions (Supplementary Table S22; Supplementary Methods).

#### Inference of choice-equivalent subjective stimulus mappings

GAM smooth terms were converted from log odds to choice-equivalent subjective proportions, expressed as percentages, using the corresponding linear-model slope *a*_*j*_:

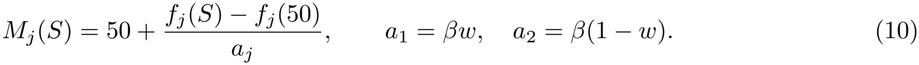

For the single-stimulus model, the same transformation used *f* (*S*) and *a* = *β*.

The resulting mappings expressed the GAM-estimated effects of stimulus strength on choice as behaviorally inferred subjective stimulus proportions, using the corresponding linear choice model as a reference. Subtracting the smooth contribution at 50% anchored objective 50% to subjective 50% in every full-data and bootstrap fit. This subtraction made the mappings invariant to the arbitrary additive constant of the GAM smooth terms and prevented an overall red–green choice bias from being incorporated into the stimulus transformation.

#### Quantification of nonlinear probability distortion

Nonlinear distortion was quantified using a signed distortion index (DI), defined as the signed area between each inferred stimulus mapping and the straight chord connecting the mapping at 35% and 65% objective red dots. For a mapping *M*_*j*_(*S*), where *j* denoted *S*_1_, *S*_2_, or the single stimulus, the chord was defined as

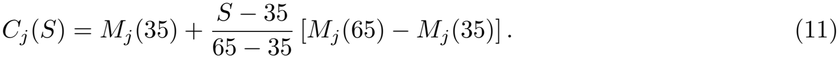

The distortion index, denoted *A*_*j*_, was calculated as

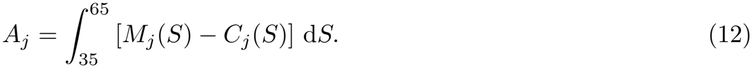

The integral was evaluated numerically using the trapezoidal rule. The integration vector explicitly contained the exact 35% and 65% boundaries; when either boundary was absent from the saved prediction grid, the mapping was linearly interpolated at that boundary before integration. Because both axes were expressed in percentage points, the distortion index had units of squared percentage points. A positive DI indicated that the inferred mapping lay predominantly above its endpoint-defined chord, whereas a negative DI indicated that it lay predominantly below the chord.

The endpoint-defined chord was used instead of the identity line so that the area measure would be insensitive to affine components of the mapping, including an overall displacement or a linear change in sensitivity. The resulting index therefore specifically quantified curvature over the 35–65% interval.

For the dual-stimulus task, differences in distortion magnitude between the first and second stimuli were evaluated using the paired contrast

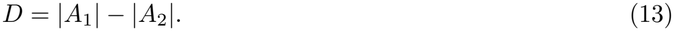

Positive values of *D* indicated greater nonlinear distortion magnitude for the first stimulus, whereas negative values indicated greater distortion magnitude for the second stimulus. In the stable dual-stimulus analysis, signed DI values were tested against zero to assess the presence of distortion, and absolute DI values were used to compare distortion magnitude between S1 and S2.

#### Bootstrap inference and statistical testing

Model-based uncertainty was estimated from 5,000 session-cluster bootstrap samples. Both the linear choice model and the GAM were refitted using the same session multiplicities in each draw, implemented as integer observation weights. GAM terms were converted to subjective units using that draw’s linear-model slopes, propagating uncertainty in both the nonlinear function and its scaling. S1/S2 DI values and *D* = |*A*_1_|−|*A*_2_| were calculated jointly from each fit.

Draws with failed fits or non-finite or non-positive linear scaling denominators were excluded; CIs were reported only when at least 95% of requested fits succeeded. The confirmatory dual-stimulus family contained six tests across the two monkeys: two-sided tests of the S1 and S2 signed DIs against zero and a one-sided test of *D* = |*A*_1_|−| *A*_2_| > 0 for each monkey. Percentile CIs, empirical bootstrap probabilities and Holm correction followed Statistics and reproducibility.

### Pupil-response modeling

Pupil analyses used the baseline-corrected signals described in Data preprocessing, separately for each monkey and task.

#### Model-free pupil analyses

For each monkey, dual-stimulus pupil traces were aligned to S1 onset, analyzed from −1,000 to 3,000 ms, and grouped by S1 or S2 red-dot proportion. Traces were first averaged within each recording session and then equally across available sessions. Pointwise 95% CIs were calculated from the standard error across session means using the *t* distribution. Non-finite pupil samples were omitted pointwise, so the number of contributing sessions could vary over time.

To summarize the relationship between pupil size and stimulus strength in the dual-stimulus analyses, a mean pupil response was calculated for each valid trial over a predefined decision interval. For analyses grouped by first-stimulus coherence, the interval extended from first-stimulus onset to the direct mean paired difference between saccade onset and first-stimulus onset. For analyses grouped by second-stimulus coherence, it extended from second-stimulus onset to the direct mean paired difference between saccade onset and second-stimulus onset. Each mean used only trials with finite values for both events defining that interval.

For stable dual-stimulus window summaries, the point estimate at each red-dot proportion pooled all valid trials in that condition. Percentile CIs were obtained by recomputing these means in 10,000 session-cluster bootstrap draws. The task-relevance analysis instead used equally weighted session means (Task relevance).

To quantify asymmetry around 50%, ordinary least-squares regressions related trial-level mean pupil responses to red-dot proportion separately for trials at or below 50% and trials at or above 50%. Let *b*_*≤*50_ and *b*_*≥*50_ denote the two fitted slopes. Their difference in magnitude was

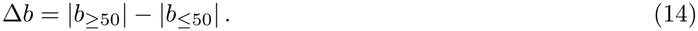

Positive values indicated a steeper relationship between pupil size and coherence on the greater-than-50% side, whereas negative values indicated a steeper relationship on the less-than-50% side. The two slopes and their contrast were recalculated using the same session draws so that their bootstrap dependence was preserved.

#### FIR design and model fitting

Event-related pupil responses were modeled using finite impulse response (FIR) general linear models. The pupil trace and design matrix were downsampled into non-overlapping 50-ms bins. Pupil samples were averaged within each bin with missing values omitted, and bins with non-finite mean pupil values were excluded from fitting. Each FIR response extended from 500 ms before to 3,000 ms after the corresponding event, resulting in 70 coefficients per event or parametric modulation term. The FIR lag associated with coefficient *k* was

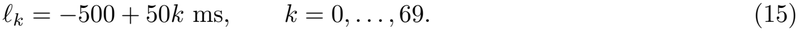

FIR design values were calculated as the fraction of each 50-ms pupil bin overlapping the corresponding event-relative FIR interval.

For trial *i*, event *e* and FIR lag *k*, let *d*_*iek*_(*t*) denote the FIR regressor indicating the proportion of pupil bin *t* overlapping the corresponding event-relative interval. A general dual-stimulus model was written as

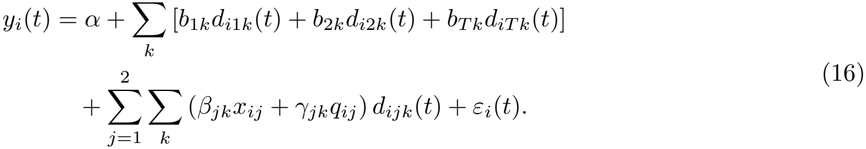

where *y*_*i*_(*t*) was the baseline-corrected pupil response, *α* was the intercept, *b*_1*k*_, *b*_2*k*_ and *b*_*Tk*_ were the event-related baseline FIR coefficients for S1, S2 and target onset, respectively, *β*_*jk*_ was the first-order stimulus coefficient, and *γ*_*jk*_ was the second-order stimulus coefficient. The first- and second-order terms included in a particular model depended on the model specification described below.

The objective first-order, subjective first-order and objective second-order regressors were

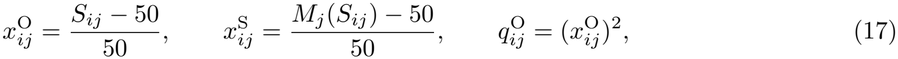

where *S*_*ij*_ was the objective red-dot proportion, expressed as a percentage, and *M*_*j*_ was the corresponding animal-, task- and stimulus-specific GAM-derived subjective mapping, evaluated at the exact experimental stimulus levels.

All four candidate models included event-related baseline components for S1, S2 and target onset. The Linear Objective and Linear Subjective models used *x*^O^ and *x*^S^, respectively, for the first-order terms and omitted the second-order terms. Adding *q*^O^ to each yielded the Quadratic Objective (ℳ_QuadO_) and Quadratic Mix models. Thus, the Quadratic Mix model combined a signed subjective-evidence term with a symmetric term for objective distance from 50%.

The FIR encoding models were fitted using ridge regression with an unpenalized intercept. For design matrix *X*, pupil vector **y**, coefficient vector ***θ*** and ridge parameter *λ*, the fitted coefficients minimized

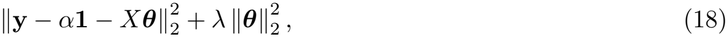

with *λ* = 10. Full-data and bootstrap fits used session-level sufficient statistics: 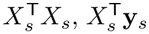 predictor and response sums, and observation counts. Weighting these statistics by session multiplicity was algebraically equivalent to refitting the complete model to the resampled trials. FIR design identifiability and the sensitivity of FIR coefficients and temporal decoding to regularization were assessed in supplementary analyses (Supplementary Methods; Supplementary Fig. S6).

#### Model comparison and cross-validation

The four FIR models were compared using trial-level fivefold cross-validation. Trials were randomly assigned to folds using a fixed seed, with identical folds across models. Each model was fitted to all finite 50-ms pupil bins in the training trials, using the same ridge penalty (*λ* = 10) and unpenalized intercept as the full-data fit. The behavioral mappings were estimated from the complete behavioral dataset and held fixed across folds; the primary comparison was therefore not nested behavior-to-pupil cross-validation. Supplementary comparisons held out complete recording sessions, either retaining the fixed full-data behavioral mappings or estimating both behavioral mappings and pupil models using only training sessions (Supplementary Methods; Supplementary Table S3).

Predictions were scored on finite bins from S1 onset to the direct paired mean S1-to-saccade endpoint. Residual variance 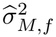 was estimated exclusively from training residuals for model *M* in fold *f*. Assuming Gaussian residuals, cumulative held-out log likelihood was

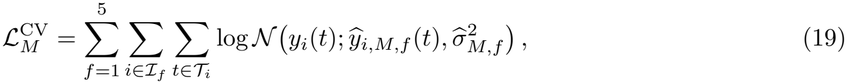

where ℐ_*f*_ contained held-out trials and 𝒯_*i*_ contained their valid evaluation bins. For models *A* and *B*, 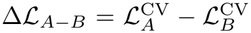 positive values favored *A*. Planned contrasts were Linear Subjective minus Linear Objective, Quadratic Objective minus Linear Objective, and Quadratic Mix minus Quadratic Objective. Behavioral-performance contrasts are specified in Behavioral performance. Likelihood differences ranked predictive performance descriptively, without likelihood-ratio tests or inferential CIs.

#### Session-bootstrap inference on FIR coefficients

Unless otherwise specified, FIR uncertainty was estimated using 5,000 session-cluster bootstrap refits. Session multiplicities weighted the pooled sufficient statistics, and shared draws preserved dependence among coefficients, conditions and paired contrasts (Statistics and reproducibility). Pointwise percentile CIs described uncertainty along the coefficient curves; they were not used for separate time-bin significance tests.

Confirmatory inference was instead based on the signed area under each prespecified coefficient curve over a decision-related interval. For a coefficient curve *β*(*t*), the signed area was

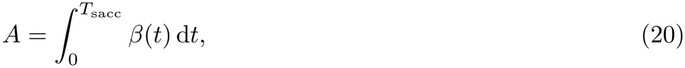

where time zero was the onset of the corresponding stimulus and *T*_sacc_ was the estimated mean latency from that stimulus onset to saccade onset. The integral was evaluated using the trapezoidal rule over the 50-ms FIR grid. Except for the single-stimulus analysis (Single-stimulus, cross-task and acquisition analyses), when a requested boundary did not coincide with a saved 50-ms sample, the coefficient was linearly interpolated at that time and the exact boundary was explicitly included in the integral. Positive areas indicated a predominantly positive coefficient over the integration window, whereas negative areas indicated a predominantly negative coefficient. Because the coefficient and time axes were expressed in pupil units per predictor unit and milliseconds, respectively, the signed areas had units of coefficient-by-millisecond.

For the dual-stimulus Quadratic Mix model, four signed-AUC statistics were calculated for each monkey: the first-order subjective and quadratic objective effects for the first stimulus and the corresponding two effects for the second stimulus. The first-stimulus curves were integrated from first-stimulus onset to the direct paired mean S1-to-saccade endpoint, and the second-stimulus curves were integrated from second-stimulus onset to the direct paired mean S2-to-saccade endpoint. The resulting eight tests across two monkeys, two stimuli and two effect orders were treated as one confirmatory family and corrected using the Holm procedure. Event-related baseline components were not included in these AUC tests.

### Pupil-based reconstruction of evidence representations

#### Physiological reconstruction of nonlinear mappings

The overall pupil-derived mappings in Fig. 3a,b were reconstructed using a two-stage template-matching procedure. The procedure used the first-order FIR responses estimated by the Linear Objective model as fixed templates. Let

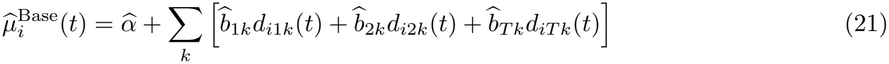

denote the pupil response predicted by the event-related baseline FIR components for S1, S2 and target onset. The fixed first-order templates for the two stimuli were

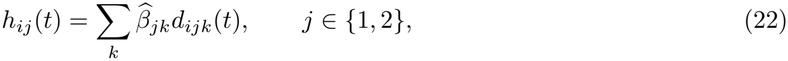

where 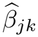 was obtained from the full-data Linear Objective model. The baseline components and first-order templates remained fixed during the subsequent reconstruction.

For each objective coherence level *s*, the pupil-derived scalar for the first stimulus was estimated by projecting the residual pupil response onto the S1 first-order template:

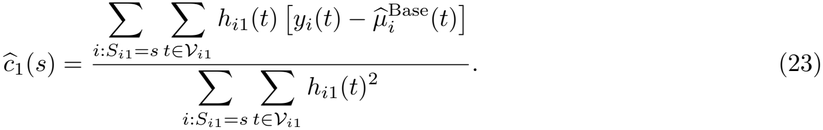

Here, *V*_*i*1_ contained the finite downsampled pupil bins retained for S1 reconstruction. A 50-ms bin was retained only when more than half of its constituent 1-ms samples lay outside the interval from S1 onset to S1 offset; this majority-outside rule reduced the influence of the pupil response directly associated with stimulus presentation.

The second-stimulus mapping was reconstructed after subtracting the contribution associated with the estimated S1 mapping. Specifically,

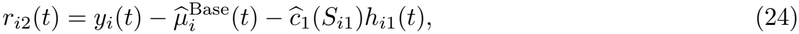

and the S2 scalar at coherence *s* was estimated as

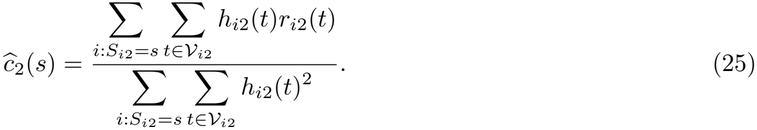

The set *V*_*i*2_ used the corresponding majority-outside rule for the interval from S2 onset to S2 offset. The sequential procedure reduced contamination of the S2 reconstruction by the temporally overlapping S1 response.

Because the objective first-order regressor expressed deviation from 50% on a scale for which 0% and 100% would correspond to −1 and 1, respectively, the fitted template scalars were converted to pupil-derived red proportions as

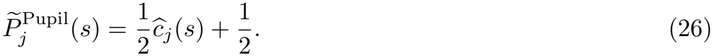

Each reconstructed mapping was recentered so that the 50% coherence condition corresponded to a pupil-derived red proportion of 0.5:

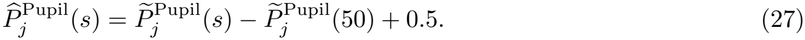

The observed 35–65% levels therefore spanned only −0.3 to 0.3 on this regressor. The reconstructed proportion estimates were not truncated to the interval [0, 1].

Mapping uncertainty was estimated from 5,000 paired session-cluster bootstrap draws. Global baseline components and first-order templates remained fixed. For each draw, session-level projection numerators and denominators were pooled with their sampling multiplicities, and both reconstruction stages were repeated. Pointwise percentile CIs followed Statistics and reproducibility. The pupil-derived DI statistics reported in Results were obtained separately by averaging the time-resolved DI over the post-offset window defined in Within-trial decoding of evidence representations.

An additional iterative reconstruction analysis alternated pupil-derived mapping estimation with FIR refitting and evaluated held-out prediction using nested session folds (Supplementary Methods; Supplementary Table S23).

#### Session-level physiological–behavioral coupling

To assess session-level pupil–behavior coupling, we estimated physiological and behavioral quantities separately for each recording session, as defined in Data preprocessing. A Linear Objective FIR model with an unpenalized intercept and ridge penalty λ = 0.1 was fitted to each session’s pupil data. The fitted S1, S2 and target baseline responses and first-order objective-evidence responses served as session-specific temporal templates.

Let 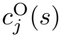 (*s*) denote the objective first-order regressor at stimulus level *s* (Eq. (17)), and let 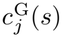 denote the corresponding scalar from the global pupil-derived mapping reconstructed from all sessions. A session-specific physiological mapping was parameterized as

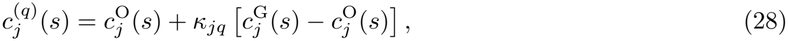

where *κ*_*jq*_ = 0 represented the objective mapping and *κ*_*jq*_ = 1 reproduced the global pupil-derived mapping. Values outside this interval were allowed.

The physiological scaling parameters were estimated sequentially by template projection. For S1, the residual after subtracting the session-specific base responses and objective S1 contribution was projected onto the pupil response predicted by the difference 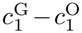. For each stimulus, a 50-ms bin was retained only when more than half of its 1-ms samples lay outside that stimulus’s onset-to-offset interval. The resulting estimate was denoted 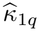. The corresponding S1 contribution was then subtracted before estimating 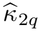 from the S2 template using the same majority-outside rule.

Behavioral evidence mappings were estimated independently in sessions containing at least 100 completed-choice trials. The linear choice model was fitted from multiple initial values *w* ∈{0.2, 0.5, 0.8} and *β* ∈ {0.05, 0.1}, retaining the finite solution with the lowest negative log likelihood. An additive logistic GAM used six spline basis functions per stimulus and smoothing penalty *λ* = 0.6. Session-specific mappings were centered at 50% and scaled using the corresponding session’s linear-model slopes (Linear choice models; Inference of choice-equivalent subjective stimulus mappings). Behavioral DI, denoted 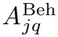 for stimulus *j* in session *q*, was calculated relative to the 35–65% endpoint chord using the definition in Quantification of nonlinear probability distortion. Monkey R’s DI values were sign-reversed before coupling analysis so that larger values indicated stronger distortion in each animal’s characteristic direction.

Physiological and behavioral estimates were matched by recording session. Primary coupling was assessed using two-sided Pearson correlations between 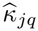 and 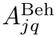, including all matched sessions with finite values. CIs for Pearson’s *r* used the Fisher-*z* transformation, with Holm correction across the four animal-by-stimulus tests.

To assess sensitivity to extreme estimates, we applied a non-iterative 3-s.d. exclusion rule to each correlation. Means and sample standard deviations were calculated once from all finite observations for that pair; a session was excluded if either the physiological scaling estimate 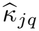 or the behavioral DI 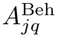 lay more than three sample standard deviations from its respective mean. The four sensitivity-test probabilities formed a separate Holm family. Additional rank-based, session-bootstrap and leave-one-session-out sensitivity analyses are described in Supplementary Methods (Supplementary Table S24).

#### Within-trial decoding of evidence representations

To reconstruct the temporal evolution of evidence representations within a trial, the amplitude of each fixed first-order template was allowed to vary jointly with objective red-dot proportion and time. This analysis used the event-related baseline components and first-order templates from the full-data Linear Objective model. The fitted intercept and the predicted S1-, S2- and target-related baseline components were first subtracted from the pupil response:

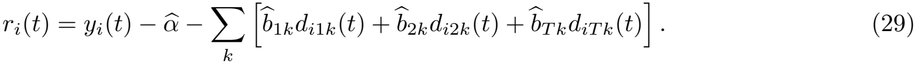

For each stimulus (S1 or S2) and objective red-dot proportion, the time-varying template amplitude was represented using a cubic B-spline basis. Let *B*_*m*_(*ℓ*), *m* = 1, …, *K*, denote the spline basis functions over the FIR interval, with *K* = 35. For stimulus *j* and red-dot proportion *s*, the template amplitude was

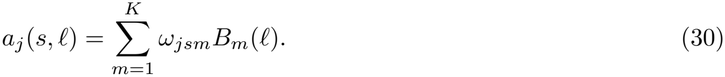

The residual pupil response was modeled as

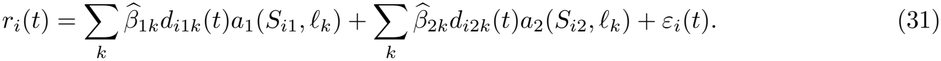

Separate spline coefficient vectors were estimated for each of the seven red-dot proportion levels in S1 and S2. The two stimuli were fitted jointly to separate their temporally overlapping contributions.

The spline coefficients were estimated by ridge regression using a penalty parameter of 50. Session-level sufficient statistics were computed for each unique (date, number) session and then summed to obtain the pooled-data solution. When fitting an individual session or a bootstrap sample with a different number of valid pupil observations, the effective ridge penalty was scaled in proportion to its number of observations relative to that of the pooled dataset.

The decoded amplitude was converted to a time-resolved pupil-derived red proportion as

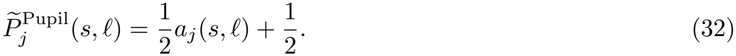

At every FIR lag, the mapping was recentered using the 50% coherence condition:

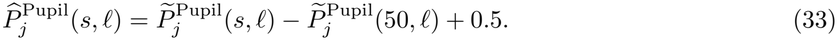

This produced a reconstructed mapping across objective coherence for every 50-ms time bin from 500 ms before to 3,000 ms after stimulus onset.

Pointwise uncertainty was quantified using 5,000 paired session-cluster bootstrap draws from all sessions containing valid observations. The base FIRs and first-order coherence templates were held fixed, whereas the complete set of spline coefficients was re-estimated from the pooled sufficient statistics in each bootstrap sample. A joint finite-draw mask was then applied: a bootstrap replicate was retained only if both its complete S1 and complete S2 arrays of reconstructed red proportions were finite. Pointwise 95% confidence intervals and both stimulus-specific distortion distributions were calculated from this same paired set of retained draws.

Time-resolved DI was calculated using the same curve-minus-chord definition as the behavioral DI (Quantification of nonlinear probability distortion). For stimulus *j* and time *ℓ*, the endpoint chord was

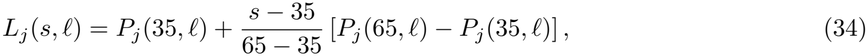

and the time-resolved DI, *D*_*j*_(ℓ), was

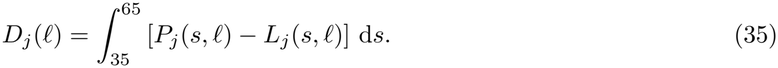

Here, 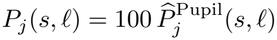 expressed the reconstructed proportions as percentages. For each stimulus, FIR sample times were retained when they were later than the mean stimulus offset and no later than the mean target onset, both expressed relative to that stimulus’s onset. The first and last retained times were denoted *ℓ*_*j*,min_ and *ℓ*_*j*,max_. The confirmatory statistic was the time-averaged DI,

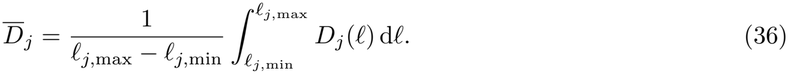

The integral was evaluated by the trapezoidal rule over the retained 50-ms samples, without interpolation to the event boundaries. The sampled intervals were 550–2,650 ms after S1 onset and 550–1,300 ms after S2 onset in both animals. The S1 window extended across the intervening S2 presentation, whereas the S2 window lay within the final post-stimulus delay. These time-averaged DI values were the pupil-derived distortion statistics reported in Results and Supplementary Table S6A. The four time-averaged DI tests (two stimuli in each monkey) formed one Holm family, using two-sided empirical bootstrap probabilities (Statistics and reproducibility). Time-resolved CIs were descriptive pointwise intervals.

To characterize the progression of the decoded mapping between prespecified representational states, projection indices were calculated in coherence space. Let

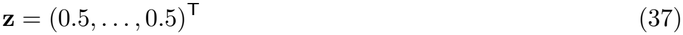

denote the uninformative 50% state,

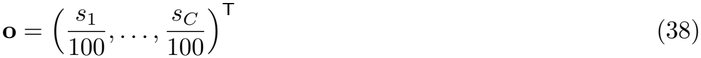

denote the objective mapping and let **m**_*j*_ denote the choice-equivalent subjective mapping for stimulus *j*.

For a decoded mapping **p**_*j*_(*ℓ*), its projection along the transition from state **a** to state **b** was

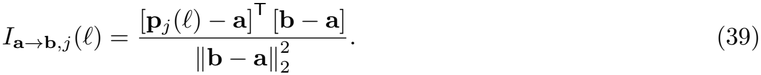

An index of 0 corresponded to the starting state, whereas an index of 1 corresponded to the endpoint state. Two transitions were examined for each stimulus: the transition from the uninformative state to the objective mapping, *I*_**z**_*→*_**o**,*j*_, and the transition from the objective mapping to the subjective mapping, 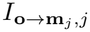.

Onset inference was performed separately for each monkey using session-level projection indices. Eligible sessions met the prespecified criteria of at least 100 trials and representation of all seven red-dot proportion levels for both S1 and S2. For each stimulus, both the neutral-to-objective and objective-to-subjective indices were tested from stimulus onset to target onset.

At each time bin, a one-sample *t* statistic across sessions was calculated relative to zero. The null distribution was generated with 5,000 whole-session sign-flip permutations (random seed 20260820). In each permutation, a random sign was assigned to each session and applied to its complete time series for all four indices. The largest *t* statistic across the four tests and all bins within their test windows was retained, controlling the familywise error rate jointly across stimuli, transition types and time within each monkey. A bin was considered significant when its globally corrected one-sided *P* value was below 0.05 and the mean projection index was positive. Onset was defined as the first of at least two consecutive significant 50-ms bins.

## Behavioral-context analyses

### Behavioral performance

Behavioral-performance analyses used the shared FIR design and ridge-fitting procedure described in FIR design and model fitting.

Behavioral-performance effects were examined in the dual-stimulus task using trials with performance codes 0 and 6, corresponding to correct and error trials, respectively. Let *R*_*i*_ ∈{0, 6} denote the outcome code of trial *i*, and let

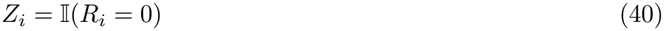

be an indicator for a correct trial. Thus, *Z*_*i*_ = 1 for correct trials and *Z*_*i*_ = 0 for error trials. Let 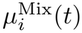 denote the pupil response predicted by the Quadratic Mix model, including the intercept, event-related baseline components for S1, S2 and target onset, first-order subjective-evidence terms and objective second-order terms.

The main-effect model added an S1-aligned accuracy main effect to the Quadratic Mix model:

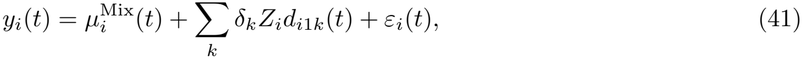

where *δ*_*k*_ were the accuracy main-effect coefficients, describing the time-resolved difference in the pupil response between correct and error trials after accounting for the event-related baseline components and evidence-related terms.

The interaction model retained the S1-aligned accuracy main effect but replaced the common first-order subjective-evidence terms with separate coefficient curves for correct and error trials:

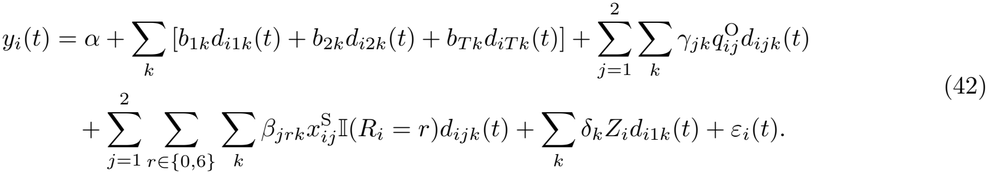

Here, *β*_*j*0*k*_ and *β*_*j*6*k*_ were the first-order subjective-evidence FIR coefficients for correct and error trials, respectively. The objective second-order coefficients were shared across correct and error trials.

The Quadratic Mix, main-effect and interaction models were compared using the same trial-level fivefold cross-validation and held-out log-likelihood calculation (Model comparison and cross-validation). The main-effect model was compared with the Quadratic Mix model, and the interaction model was compared with the main-effect model. These comparisons quantified the predictive contributions of the accuracy main effect and separate first-order coefficients for correct and error trials, respectively.

Coefficient uncertainty and signed-AUC inference used 5,000 complete-session bootstrap refits, with shared session draws for the paired comparisons (Session-bootstrap inference on FIR coefficients). For each monkey, four planned signed-AUC tests assessed the accuracy main effect in each of the two extended models and the correct-minus-error contrasts in the first-order subjective-evidence coefficients for S1 and S2 in the interaction model. The contrasts were calculated within each bootstrap sample, and all four signed AUCs were tested against zero. These eight tests across both monkeys formed a single family for Holm correction.

#### Task relevance

Task-relevance analyses used the context-dependent dual-stimulus experiment in Monkey R (Behavioral tasks). Model-free pupil summaries used the stimulus-to-saccade windows defined in Model-free pupil analyses. Model-free analyses compared the active discrimination (white cue) and combined instructed-choice (red and green cues) conditions. For each stimulus (S1 or S2) and red-dot proportion, valid trial-level window summaries were averaged within each recording session and then equally across available sessions. Red- and green-cue trials were pooled within each session, using the same grouping for waveforms, insets and trend tests. Eligible sessions numbered 40 for active discrimination and 45 for instructed choice. For each stimulus level, only sessions with valid data at that level contributed to the average.

Pearson correlations quantified the relationship between the nine red-dot proportions and their session-averaged pupil means. Condition means and correlations were recomputed in 10,000 bootstrap draws from the 46 complete recording sessions, with shared session multiplicities across conditions and stimuli. CIs and two-sided bootstrap probabilities followed Statistics and reproducibility. The four correlations (two conditions and two stimuli) formed one Holm family (Supplementary Table S12A).

For the task-relevance analysis, a unified FIR-GLM included shared event-related baseline components for S1, S2 and target onset, together with separate first-order objective-evidence coefficients for each of the three cue conditions:

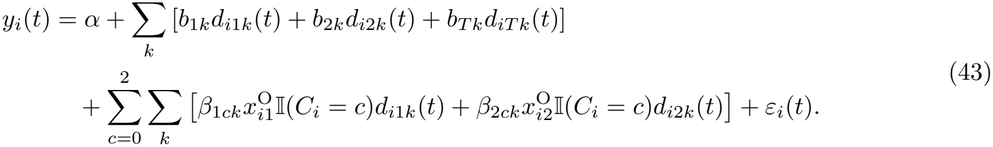

where *C*_*i*_ = 0, 1, 2 denoted white-, red- and green-cue trials, respectively.

The unified FIR-GLM used the same 50-ms bins, event-relative interval and ridge penalty as the other pupil models. Coefficient uncertainty and signed-AUC inference used 5,000 complete-session bootstrap refits, with shared session draws across cue conditions and stimuli (FIR design and model fitting; Session-bootstrap inference on FIR coefficients). For each stimulus (S1 or S2), the signed AUC of the first-order objective-evidence coefficient curve was tested against zero in each of the three cue conditions. Four additional paired contrasts tested the white-minus-red and white-minus-green differences separately for S1 and S2. Thus, the confirmatory family contained six individual signed-AUC tests and four paired contrasts. All 10 tests were corrected together using the Holm procedure.

### Single-stimulus, cross-task and acquisition analyses

Single-stimulus behavioral and pupil analyses used 57 recording sessions in Monkey R and 26 in Monkey K, with a session defined by its recording date and recording number. Complete sessions were the resampling units for these analyses and the cross-task bootstrap comparisons. The acquisition analyses used recording date as the unit of analysis for probability distortion, comprising 46 dates in Monkey R (12 November 2023 to 8 January 2024) and 93 dates in Monkey K (9 November 2022 to 12 July 2023), matching the series plotted in Fig. 5g,h.

#### Single-stimulus analyses

Single-stimulus behavioral analyses were restricted to the six red-dot proportions shared with the dual-stimulus task: 35, 40, 45, 55, 60 and 65%. Choices were fitted with a one-predictor logistic linear model and a logistic GAM with seven spline basis functions and smoothing penalty *λ* = 0.6. The smooth contribution was centered at 50% and scaled by the linear sensitivity to obtain choice-equivalent subjective proportions, expressed as percentages. DI was calculated as the signed area between the fitted mapping and the chord joining its 35% and 65% endpoints. Both models were refitted in 5,000 complete-session bootstrap samples to obtain mapping intervals and DI distributions.

As in the dual-stimulus analyses, the mean stimulus-to-saccade latency was calculated by averaging the within-trial difference between saccade onset and stimulus onset across trials with finite, nonnegative timestamps for both events. Original timestamp precision was retained when calculating these intervals. Mean latencies were approximately 1,379.2 ms in Monkey R and 1,440.7 ms in Monkey K. For the pupil insets, each valid trial’s baseline-corrected response was averaged from stimulus onset to this endpoint, with window boundaries rounded to the nearest millisecond.

Waveform and window-summary point estimates pooled valid trials at each of the six observed red-dot proportions. Their pointwise percentile CIs used the successful draws from the 5,000 complete-session bootstrap refits of the single-stimulus FIR model. Pearson correlations were calculated across the six proportions and their corresponding pooled pupil means. Condition means and correlations were recomputed in a separate set of 10,000 complete-session bootstrap draws. The two animal-specific correlation tests formed one Holm family.

For the single-stimulus task, the Quadratic Mix FIR-GLM included event-related baseline components for stimulus and target onset, a first-order subjective-evidence term and an objective second-order term:

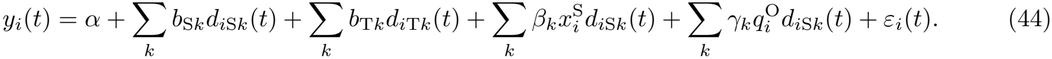

The shared FIR design and fitting procedure were used for both monkeys (FIR design and model fitting). Ridge regression used *λ* = 10, and 5,000 complete-session bootstrap refits provided coefficient CIs. Signed AUCs were calculated over available FIR samples from stimulus onset through the last sample at or before the mean saccade time, without endpoint interpolation: 0–1,350 ms in Monkey R and 0–1,400 ms in Monkey K. The four animal-by-component AUC tests formed one Holm family.

### Cross-task comparisons and temporal controls

For comparisons between the available single-stimulus datasets and stable dual-stimulus performance, complete sessions were sampled independently within each task and the choice models were refitted. The contrast was dual-task S1 or S2 DI minus single-task DI. The comparisons used 57 single-task and 88 dual-task sessions in Monkey R and 26 single-task and 140 dual-task sessions in Monkey K, with 5,000 bootstrap differences formed from independent task-specific draws. The two two-sided probabilities were Holm-corrected separately within each animal.

The Monkey K temporal controls used the broader single-task record, including later sessions outside the 26-session dataset plotted in Fig. 5a–f. The before/after control compared single-stimulus recordings obtained before dual-stimulus training (22 sessions, 3–25 October 2022) with those collected after dual-stimulus training had begun (32 sessions, 12 February–26 October 2023). Complete sessions were resampled independently within period in 10,000 bootstrap draws. Both the after-minus-before DI difference and the change in absolute DI (|DI|) were evaluated with two-sided empirical probabilities, with Bonferroni correction across these two measures.

For the calendar-overlap control, both tasks were restricted to 12 February through 2 July 2023, inclusive, using the start of the later single-stimulus series as the lower bound. The comparison included 23 single-task and 81 dual-task sessions within this common window, without requiring the two tasks to have been recorded on the same dates. Independent complete-session resampling and model refitting yielded 10,000 bootstrap differences. The directional alternatives were dual-task S1 DI greater than single-task DI and dual-task S2 DI greater than single-task DI; the two one-sided probabilities were Holm-corrected together.

### Acquisition analyses

Acquisition analyses pooled correct and error trials across files within each recording date. Eligible dates had to belong to the pre-recording training phase, as documented in the original training-session inventories, and contain exactly the seven red-dot proportions 35, 40, 45, 50, 55, 60 and 65% for each of S1 and S2. Dates with any additional or missing marginal stimulus levels were excluded in full; the presence of all 49 S1–S2 combinations was not required. Dates with fewer than 100 completed-choice trials were also omitted. These criteria selected 46 dates in Monkey R and 93 in Monkey K and excluded the earliest training days with different stimulus sets; the analyzed trajectories therefore do not begin at the animals’ first exposure to the task. All recording dates included in the acquisition analyses used the same red–green RGB settings as the stable dual-stimulus recordings (Supplementary Table S4B).

For each recording date, the linear choice model and additive logistic GAM were fitted using the session-level behavioral fitting procedure described in Session-level physiological–behavioral coupling. The S1 and S2 mappings were centered at 50% and scaled using that date’s linear-model slopes (Inference of choice-equivalent subjective stimulus mappings). Dates without successful linear or GAM fits were omitted.

For the acquisition curves, each date’s S1 and S2 mappings were evaluated at the seven stimulus proportions and linearly interpolated onto 100 evenly spaced points between 35% and 65%. DI was then calculated as described in Quantification of nonlinear probability distortion. Dates were ordered chronologically, and training-day order counted the recorded dates rather than elapsed calendar days. Monkey R’s DI values were sign-reversed before plotting and inference so that positive slopes indicated increasing distortion in the animal-specific direction. OLS slopes were tested separately for S1 and S2, with Holm correction across the four animal-by-stimulus tests. Differences between stimulus trajectories were assessed using an OLS model containing training-day order, stimulus and their interaction. The S2-minus-S1 slope difference used HC3 heteroscedasticity-robust Wald inference, with a separate Holm correction across the two animal-specific interaction tests. Reported 95% CIs were not adjusted for multiple comparisons. Additional acquisition-trend sensitivity analyses used the same eligible dates and daily DI values as the primary analysis (Supplementary Methods; Supplementary Table S16).

## Data availability

The behavioral choices, pupil recordings and display luminance measurements used in this study, together with the fitted results underlying the figures and tables, will be made publicly available under the Creative Commons Attribution 4.0 International license (CC BY 4.0) upon journal publication.

## Code availability

The Python code for the behavioral analyses, pupil analyses and figure generation will be made publicly available under the MIT License upon journal publication.

## Funding

Yang Zhou received support for this work from the Ministry of Education of the People’s Republic of China (grant JYB2025XDXM504) and the Ministry of Science and Technology of the People’s Republic of China (STI2030-Major Projects, grant 2021ZD0203800).

## Author contributions

Y.Z. conceptualized the study and acquired funding. Y.F.L., Y.F.Z., H.Z. and Y.Z. developed the methodology. Y.F.Z. and W.S.L. conducted the experiments. Y.F.L. performed the formal analysis and prepared the visualizations. H.Z. and Y.Z. administered and supervised the project. Y.F.L. and Y.F.Z. wrote the original draft. Y.F.L., H.Z. and Y.Z. reviewed and edited the manuscript.

## Competing interests

The authors declare no competing interests.

## Supplementary information

Supplementary Methods, Results, Figures and Tables accompany this article in a separate file.

## Notes

### Competing Interest Statement

The authors have declared no competing interest.

