## Supplementary Information for "Pupil dynamics track monkeys’ emerging distortions of probability"

#### Contents



**A. Supplementary Methods** 2

- A.1–A.3 Datasets and behavioral models ... 2
- A.4–A.8 Pupil model validation and recovery simulations ... 4
- A.9–A.11 Choice controls, right-eye analyses and robustness checks ... 6

**B. Supplementary Results** 9

- B.1–B.2 Behavioral models and local evidence sensitivity ... 9
- B.3–B.8 Pupil model validation, session-level coupling and temporal recovery ... 9
- B.9–B.11 Choice controls, right-eye results and acquisition trends ... 11

**C. Supplementary Figures** 13

- S1 Two-dimensional GAM fits and local sensitivity ... 13
- S2 Pupil dynamics after residual-choice adjustment ... 14
- S3 Recovery of temporal transitions ... 15
- S4 Left- and right-eye pupil responses ... 16
- S5 Left- and right-eye evidence reconstructions ... 17
- S6 FIR design and sensitivity to regularization ... 18

**D. Supplementary Tables** 19

- S1–S5 Behavioral distortion, pupil models and luminance measurements ... 19
- S6–S10 Pupil reconstruction, session-level coupling and temporal controls ... 22
- S11–S16 Performance, task relevance and acquisition ... 24
- S17–S18 Datasets and event timing ... 26
- S19–S21 Right-eye analyses ... 27
- S22–S24 Behavioral models, iterative reconstruction and coupling robustness ... 30

### Appendix A Supplementary Methods

#### A.1 Analysis-ready dataset accounting

Stable dual-stimulus, directed-action and Figure 5 single-stimulus analyses used unique (date, number) recording sessions for resampling. Supplementary Table S17 reports the number of analysis-ready sessions or recording dates and trials for each dataset, together with the median and range of trials per unit. For stable dual-stimulus data, baseline validity required at least 50% of the pupil samples in the 500-ms interval before S1 onset to have finite values. For acquisition analyses, dates in the original training inventories were included if S1 and S2 each contained exactly the seven red-dot proportions from 35% to 65% and at least 100 completed-choice trials were available. Eligibility was determined before estimating DI. These criteria excluded 12 of 58 dates in Monkey R and 14 of 107 dates in Monkey K. Both the primary and sensitivity analyses used the retained data from 46 recording dates in Monkey R and 93 in Monkey K (Supplementary Tables S15 and S16).

#### A.2 Behavioral-model comparisons

Supplementary models tested whether nonlinear evidence weighting depended on the fitted functional form or could be explained by stimulus-independent response lapses. Models were fitted to the stable dual-stimulus choices and evaluated using ten-fold cross-validation over complete recording sessions. All models used the same trials and training and test folds. Mean Bernoulli log loss was calculated across all held-out trials; lower values indicated better prediction. We also reported cumulative held-out log-likelihood differences relative to the additive GAM, $\Delta\mathrm{LL} = \mathrm{LL}_{\text{model}} - \mathrm{LL}_{\text{additive GAM}}$, with positive values indicating improved prediction.

##### Functional-form comparisons

Let $p = \Pr(y = 1 \mid S_1, S_2) = \sigma(\eta)$ denote red-choice probability, where $\sigma(z) = (1 + e^{-z})^{-1}$ and $\eta(S_1, S_2)$ is the latent predictor. Stimulus values $S_j$ are expressed as percentages. The linear choice model provided a baseline in which each stimulus contributed with a constant positive slope (equation (6)).

A fixed-knot piecewise model tested whether allowing different sensitivities below and above 50% improved prediction over constant-slope integration:

$$\eta_{\text{fixed}} = \alpha + \sum_{j=1}^{2} \begin{cases} a_{j,-}(S_j - 50), & S_j \leq 50, \\ a_{j,+}(S_j - 50), & S_j > 50. \end{cases} \tag{S1}$$

Here, $a_{j,-}$ and $a_{j,+}$ were the slopes below and above 50%, respectively; both were constrained to be positive, without constraining which was greater. Each stimulus contribution was continuous at 50%.

The free-knot model tested whether estimating the location of the slope change improved prediction relative to fixing it at 50%:

$$\eta_{\text{free}} = \alpha + \sum_{j=1}^{2} \begin{cases} a_{j,-}(S_j - k_j), & S_j \leq k_j, \\ a_{j,+}(S_j - k_j), & S_j > k_j. \end{cases} \tag{S2}$$

Each stimulus had its own fitted knot $k_j$, constrained to 37.5–62.5%, with continuity at the knot. Slopes were constrained to be positive, as in the fixed-knot model.

The additive GAM tested whether smoothly varying sensitivity improved prediction beyond the piecewise descriptions, using the primary GAM settings (Methods).

We then assessed whether stimulus-independent response lapses could account for the nonlinear structure. Both the linear and fixed-knot piecewise models were fitted without lapse and with symmetric or asymmetric lapse:

$$\begin{aligned} p_{\text{no lapse}} &= \sigma(\eta), \\ p_{\text{symmetric}} &= \lambda + (1 - 2\lambda)\sigma(\eta), \\ p_{\text{asymmetric}} &= \lambda_{\mathrm{R}} + (1 - \lambda_{\mathrm{R}} - \lambda_{\mathrm{G}})\sigma(\eta). \end{aligned} \tag{S3}$$

Here, $\lambda_{\mathrm{R}}$ and $\lambda_{\mathrm{G}}$ are stimulus-independent red- and green-choice lapse probabilities. Total lapse was constrained below 0.40 in every lapse model; symmetric lapse assigned half of this total to each response. The GAM was also fitted with asymmetric lapse, retaining the same basis size and smoothing penalty. Lapse and latent parameters were fitted jointly, with positive slopes retained in the linear and piecewise models above. Models were fitted by maximum likelihood, with spline penalties for GAMs and multiple starting values for parametric and lapse models. Predictive performance is reported in Supplementary Table S22A.

We assessed whether the preferred-color sensitivity asymmetry persisted across lapse specifications. For the fixed-knot piecewise model, we compared slopes below and above 50% under all three lapse specifications. Full-data slopes and their differences, $\Delta a_j = a_{j,+} - a_{j,-}$, were reported on the latent log-odds scale per percentage point of objective red proportion. Slope ordering was also checked in each of the ten training-fold fits (Supplementary Table S22B). For the GAM, signed curve-minus-chord areas were calculated over 35–65% in the latent log-odds predictor, holding the other stimulus at 50%, and averaged across the ten training-fold fits.

##### Stimulus coordinates and stimulus-specific transformations

To distinguish flexible nonlinear weighting from a change of stimulus coordinate, we compared predictors linear in objective proportion or in its log odds:

$$
\begin{aligned}
\eta_{\text{proportion}} &= \alpha + b_1 x_1 + b_2 x_2, \\
\eta_{\text{log odds}} &= \alpha + b_1 \operatorname{logit}(r_1) + b_2 \operatorname{logit}(r_2), \\
x_j &= (S_j - 50)/15, \qquad r_j = S_j/100.
\end{aligned}
\tag{S4}
$$

Both models used the logistic choice link $p = \sigma(\eta)$. The proportion model was the linear baseline defined above; the log-odds model used unconstrained slopes.

A shared monotone transformation tested whether flexible nonlinear weighting improved prediction beyond either linear stimulus coordinate. A model with separate transformations further tested whether allowing S1 and S2 to differ in shape, in addition to overall gain, improved prediction. At the seven tested levels $s_m = 35 + 5(m - 1)$, $m = 1, \ldots, 7$, these models were defined by

$$
\begin{aligned}
\eta_{\text{shared}} &= \alpha + a_1 g(S_1) + a_2 g(S_2), \\
\eta_{\text{separate}} &= \alpha + a_1 g_1(S_1) + a_2 g_2(S_2), \\
g_j(s_m) &= -\tfrac{1}{2} + \sum_{k=1}^{m-1} \delta_{jk}, \qquad \delta_{jk} = \frac{e^{u_{jk}}}{\sum_{l=1}^{6} e^{u_{jl}}}.
\end{aligned}
\tag{S5}
$$

Here, $a_j > 0$, $u_{j6} = 0$, and the empty sum for $m = 1$ is zero. The six positive increments sum to one, fixing each transform at $-0.5$ and $0.5$ at 35% and 65%, respectively; intermediate values were linearly interpolated. The shared model used one set of increments for both stimuli while allowing different gains $a_1$ and $a_2$. The separate model fitted independent increment sets (Supplementary Table S22A).

#### A.3 Two-dimensional GAM and local evidence sensitivity

To assess whether the preferred-color sensitivity asymmetry depended on the additive model assumption, we fitted the same stable dual-stimulus choices with a two-dimensional logistic GAM:

$$
\eta(S_1, S_2) = \operatorname{logit} \Pr(y = 1 \mid S_1, S_2) = \alpha + f_1(S_1) + f_2(S_2) + h(S_1, S_2). \tag{S6}
$$

Here, $\eta$ was the predicted red-choice log odds, or decision variable (DV). The additive terms retained the seven spline basis functions per stimulus used in the primary model; $h$ was a tensor-product smooth with $5 \times 5$ basis functions. All smoothing penalties were fixed at 0.6. The additive and two-dimensional GAMs were evaluated using the same session folds and predictive metrics as the preceding model comparisons (Supplementary Table S22A). Fitted and observed red-choice log odds were compared across the 49 stimulus combinations (Supplementary Fig. S1e,f).

Local sensitivities to S1 and S2 were defined as the partial derivatives of $\eta$. In the additive model, $\partial\eta/\partial S_j = f_j'(S_j) = a_j M_j'(S_j)$, where $M_j$ is the subjective mapping and $a_j > 0$ is its linear-model scaling coefficient (Methods). Each derivative is therefore proportional to the corresponding subjective-mapping slope: the positive scaling preserves within-stimulus comparisons of sensitivity across the evidence range, although the units differ. In the two-dimensional model, $\partial\eta/\partial S_j = f_j'(S_j) + \partial h/\partial S_j$, so sensitivity can also depend on the other stimulus. We evaluated derivatives at individual S1–S2 combinations to retain this dependence.

Because task judgments depended on the combined evidence from S1 and S2, we quantified how predicted red-choice log odds changed when both red-dot proportions increased together while their difference remained fixed:

$$D_{\mathrm{sum}}(S_1, S_2) = \frac{1}{2}\left(\frac{\partial \eta}{\partial S_1} + \frac{\partial \eta}{\partial S_2}\right) = \left.\frac{\partial \eta}{\partial q}\right|_d, \qquad q = S_1 + S_2, \quad d = S_1 - S_2. \tag{S7}$$

This derivative along the common red–green evidence direction includes the interaction contribution. Both models were evaluated at the same $7 \times 7$ tested combinations, in log odds per percentage point of $q$. Regional means assigned equal weight to the 21 red-dominant combinations with $S_1 + S_2 > 100$ and the 21 green-dominant combinations with $S_1 + S_2 < 100$; the seven combinations with $S_1 + S_2 = 100$ were excluded from these means. Regional sensitivity differences were calculated as red minus green.

Derivatives were estimated with a 0.1-percentage-point step, using central differences in the interior and second-order one-sided differences at the boundaries. Conditional profiles varied one stimulus from 35% to 65% while holding the other at each of its seven tested levels (Supplementary Fig. S1a–d). We obtained 95% percentile CIs from 5,000 complete-session bootstrap samples within each animal, using identical session draws for the two models. Each model was refitted and the derivatives and regional summaries recalculated in every sample. Confidence intervals were not adjusted for multiple comparisons (Supplementary Fig. S1g–j).

#### A.4 Session-blocked and nested behavior-to-pupil cross-validation

To test whether the predictive advantage of subjective models generalized across recording sessions, we repeated the four-model FIR comparison using fivefold cross-validation, with complete sessions assigned to folds. Two complementary versions used the same outer folds. In the fixed-mapping version, the behavior-derived S1 and S2 mappings were the full-data mappings used in the primary analysis and were held constant across folds. This version tests generalization of the pupil encoding model to unseen pupil-recording sessions while treating the behavioral mapping as fixed.

In the fully nested version, all choices and pupil samples from the outer test sessions were excluded before model estimation. Within each outer fold, the constrained linear choice model and the additive logistic GAM were refitted using choices only from the four training folds. The training-fold linear sensitivity and S1 weight were then used to invert the training-fold GAM partial effects at the seven observed coherence levels, yielding fold-specific S1 and S2 subjective mappings. These mappings were used to construct and fit the pupil FIR models using only the same outer-training sessions, after which log likelihood was evaluated only on the untouched outer-test sessions. Thus, neither the behavioral mapping nor the pupil coefficients used to predict a test session were estimated from that session.

To make session-blocked fitting computationally exact and reusable, sufficient statistics were constructed for the objective and behavior-derived first-order designs. For each relevant session and model family, we retained $X^\mathsf{T}X$, $X^\mathsf{T}y$, $y^\mathsf{T}y$ and the number of finite observations. For the nested version, the event bases were reconstructed once and the S1/S2 first-order blocks were rescaled by the appropriate training-fold mappings before the same sufficient statistics were accumulated. Full-trace statistics were used to fit ridge coefficients and estimate training residual variance. Separate statistics restricted to S1 onset through the directly estimated mean saccade endpoint were used for held-out scoring. Summing training-session statistics is algebraically equivalent to concatenating their finite pupil bins; held-out sums of squared errors and Gaussian log likelihood were likewise calculated from the test-session statistics.

The Linear Objective, Linear Subjective, Quadratic Objective and Quadratic Mix models used a ridge penalty of 10 and the same folds. Predictive performance was summarized by cumulative held-out log-likelihood differences between models and the corresponding differences per held-out trial (Supplementary Table S3B).

#### A.5 First-order iterative pupil reconstruction and nested validation

To assess the stability and predictive value of the reconstructed distortions, we alternated pupil-mapping estimation with FIR refitting and evaluated prediction in held-out sessions. We used only first-order evidence terms, matching the model family from which the principal pupil-derived mapping was obtained. This analysis used the same deterministic five-fold split of complete (date, number) sessions as the fully nested comparison above. In each outer fold, the behavior-derived mapping was re-estimated exclusively from choices in the four training folds. Independently, a Linear Objective FIR containing S1-, S2- and target-related base responses and objective first-order S1/S2 terms was fitted exclusively to pupil samples from those training folds.

Each iteration comprised two steps: updating the pupil-derived mappings from objective to subjective proportions by template projection (Methods) and updating the FIR templates by refitting the model with the resulting mappings. Projection used the same rule for excluding each stimulus's presentation interval.

The S1 mapping was recentered to zero at 50% before its reconstructed contribution was removed for the S2 projection; the S2 mapping was then similarly recentered. The implemented bound of $[-1, 1]$ was inactive for the reported estimates. The complete first-order FIR model was then refitted on the full valid training trace, using the updated mappings as first-order regressors. This projection–refit cycle was repeated. Iteration stopped after two consecutive training-log-likelihood increments failed to exceed $10^{-8}$ of the preceding absolute log likelihood, with a maximum of 100 iterations. The visited iteration with the largest training log likelihood was selected; the outer-test pupil data were not used for either iteration selection or mapping estimation.

For held-out comparison, the selected training-only pupil mapping and the training-only behavior-derived mapping were each entered into otherwise identical first-order FIR models with ridge penalty 10. Their coefficients and Gaussian residual variance were estimated from the outer-training sessions, and log likelihood was scored at finite pupil bins from S1 onset to the directly paired mean saccade endpoint in the untouched outer-test sessions. We report the cumulative pupil-minus-behavior log-likelihood increment, its value per held-out pupil bin and the number of outer folds with a positive increment. We also compared the signs of the DIs from iteration 1 and the training-selected iteration (Methods; Supplementary Table S23).

#### A.6 FIR design identifiability and regularization sensitivity

We assessed whether dependencies among predictors could compromise the estimation of FIR coefficients and pupil mappings. Session-level design statistics were pooled separately for the Quadratic Mix FIR and temporal decoder. For the Quadratic Mix model, we obtained the cross-product matrix of the centered predictors from these pooled statistics. Eigenvalues at or below $\lambda_{\mathrm{max}} p \epsilon_{\mathrm{machine}}$, where $p$ is the number of predictor columns and $\epsilon_{\mathrm{machine}}$ is machine precision, were treated as numerically zero. Numerical rank was the number of retained eigenvalues; entropy effective rank summarized how evenly their magnitudes were distributed. The condition number within the retained nonzero subspace was the ratio of the largest to the smallest retained eigenvalue. We inspected correlations between centered predictors and summarized them by the mean absolute correlation for each pair of 70-column FIR blocks, excluding self-correlations within a block (Supplementary Fig. S6).

Sensitivity analyses assessed whether the FIR effects and reconstructed probability distortions depended on the ridge penalty. The full-data Quadratic Mix model was refitted at penalties $0.1, 1, 10, 100$ and $1000$. Signed AUCs for the first-order subjective-evidence and second-order objective-evidence coefficients were calculated from the corresponding stimulus onset to the mean saccade time (Methods). The temporal decoder was refitted at penalties $5, 10, 25, 50, 100$ and $250$. For each fit, S1 and S2 DIs were averaged over the primary analysis windows between stimulus offset and target onset (Methods). We also calculated the correlation between the trajectories of pupil-derived red proportions and those from the primary $\lambda = 50$ fit, pooling all stimulus levels and time bins for S1 and S2 (Supplementary Fig. S6).

#### A.7 Fixed-template recovery simulations and fully cross-fitted reconstruction

Recovery simulations tested whether the two-stage reconstruction could recover known distortions without creating curvature from a linear mapping. Event-related baseline components and first-order templates from the full-data Linear Objective model remained fixed (Methods). For each session, residual contributions were calculated as the differences between the observed projection numerators and those predicted by the full-data reconstruction, accounting for the S1 contribution when calculating S2 residuals. In each of 10,000 simulations, all residual contributions from a session were multiplied by the same randomly selected sign ($+1$ or $-1$), preserving their within-session dependence. These residuals were added to projection statistics generated under four mappings. An objective-linear mapping tested whether reconstruction introduced spurious curvature. The observed pupil-derived mapping tested recovery of the distortion measured in pupil responses, whereas the behavior-derived mapping tested recovery of the distortion estimated independently from choices. A behavior-derived mapping with its deviations from objective proportions reversed tested whether the procedure could also recover the opposite distortion direction. Both reconstruction stages were repeated for each generating mapping. Recovery was summarized by bias and root-mean-square error relative to the generating DI, together with central 95% intervals of the recovered DIs (Methods; Supplementary Table S7A).

Cross-fitted reconstruction tested whether the observed distortions depended on using the same sessions to estimate FIR templates and reconstruct mappings. We used the same five session folds as the session-blocked model comparison (Supplementary Methods). For each fold, the Linear Objective model was fitted to the other four folds, and its intercept, event-related baseline components and first-order templates were used to reconstruct mappings only from the held-out sessions. DIs were compared with those obtained from the same held-out sessions using the full-data templates. Projection numerators, denominators and S1–S2 cross terms from all five held-out folds were then pooled to obtain overall mappings using the two-stage procedure. A paired bootstrap with 5,000 complete-session resamples provided 95% percentile CIs for the pooled DIs, using the same session draws for S1 and S2. The five training-only template estimates remained fixed during resampling, so these intervals do not include uncertainty from re-estimating the templates (Supplementary Table S7B).

#### A.8 Deterministic temporal-transition recovery

We assessed how much the temporal decoder could advance or delay the neutral-to-objective and objective-to-subjective transitions. Noiseless trajectories switched abruptly either from 50% at every stimulus level to the objective proportions (50% to Obj.), or from the objective proportions to the animal- and stimulus-specific subjective mappings estimated from choices (Obj. to Subj.). Transitions were imposed at selected times from 0 to 1,000 ms after the corresponding stimulus onset. The trajectories were represented with cubic B-splines and reconstructed by ridge regression using each animal's pooled design cross-product matrix ($X^{\mathsf{T}}X$) from the temporal decoder (Methods). We tested 15, 25 or 35 spline functions and ridge penalties of 10, 50 or 250; the primary decoder used 35 functions and $\lambda = 50$.

Recovery timing was defined by the first 50-ms bin at or after stimulus onset in which the start-to-end projection index reached 0.1 or 0.5, where 0 and 1 denote the starting and final mappings, respectively. The 10% crossing assessed whether small changes appeared before the imposed transition, whereas the 50% crossing located the recovered transition midpoint. Timing bias was the crossing time minus the imposed transition time; negative values indicated earlier recovery and positive values indicated later recovery. We tabulated simulations with imposed transition times matching the eight observed animal-by-stimulus transition onsets (Supplementary Fig. S3; Supplementary Table S10). Recovery times were determined by amplitude thresholds, without statistical onset tests. Pupil physiology was not explicitly modeled.

#### A.9 Cross-fitted residual-choice controls of pupil modeling and within-trial decoding

##### Cross-fitted residual-choice construction

These controls tested whether choice-related pupil activity explained the predictive contribution or temporal emergence of subjective evidence. Because choice covaried with stimulus evidence, a raw-choice regressor could also absorb evidence-related pupil signals. We instead modeled residual choice: trial-to-trial choice variation after subtracting the expected choice for the presented $S_1 \times S_2$ combination. This adjustment targeted choice fluctuations within stimulus conditions.

Residual choices were constructed separately for each monkey using five shuffled trial folds (random seed 42). Expected choices were estimated separately for each of the 49 stimulus combinations, without imposing the additive behavioral model. Let $C_i = -1$ denote a red choice and $C_i = +1$ a green choice. For stimulus combination $h = (S_1, S_2)$, the training-fold probability of a green choice used Jeffreys smoothing:

$$\widehat{p}_h^{\text{train}} = \frac{n_{h,+}^{\text{train}} + \frac{1}{2}}{n_h^{\text{train}} + 1}, \tag{S8}$$

where $n_h^{\text{train}}$ and $n_{h,+}^{\text{train}}$ were the total and green-choice trial counts in the four training folds. The residual for a held-out trial was

$$C_i^{\text{res}} = C_i - \left(2\widehat{p}_{h(i)}^{\text{train}} - 1\right). \tag{S9}$$

Expected choices and scale factors were estimated using only the training trials for the corresponding fold. The residual-choice regressor was

$$q_i = C_i^{\text{res}} \frac{\text{SD}_{\text{train}}(C)}{\text{SD}_{\text{train}}(C^{\text{res}})}. \tag{S10}$$

This scaling reduced differences in ridge shrinkage attributable to the smaller variance of residual choice. Each trial received one held-out residual-choice value. Fold-wise correlations with S1 and S2 and counts of represented stimulus combinations containing both choices checked that residualization reduced stimulus–choice associations while retaining within-condition choice variation.

##### Pupil-model comparison after residual-choice adjustment

The adjusted model comparison tested whether subjective evidence improved pupil prediction beyond objective evidence and within-condition choice fluctuations. The behavior-derived mappings were those used in the primary comparison. Within each of the same five trial folds, the subjective predictors were regressed on the objective first- and second-order predictors for both stimuli and residual choice. Using the predictor definitions in Methods, the regression included

$$\mathbf{z}_i = \left[1,\, x_{i1}^{\mathrm{O}},\, x_{i2}^{\mathrm{O}},\, q_{i1}^{\mathrm{O}},\, q_{i2}^{\mathrm{O}},\, C_i^{\mathrm{res}}\right]^{\mathsf{T}}. \tag{S11}$$

For each fold $f$, least-squares coefficients $\widehat{\boldsymbol{\Gamma}}_{-f}$ were estimated from the training trials and applied to both training and held-out trials:

$$\widetilde{\mathbf{u}}_i = \mathbf{x}_i^{\mathrm{S}} - \widehat{\boldsymbol{\Gamma}}_{-f}^{\mathsf{T}} \mathbf{z}_i, \qquad \mathbf{x}_i^{\mathrm{S}} = [x_{i1}^{\mathrm{S}}, x_{i2}^{\mathrm{S}}]^{\mathsf{T}}. \tag{S12}$$

Residual choice for both sets of trials was calculated using that fold's training estimates. Each component of $\widetilde{\mathbf{u}}_i$ was then scaled by the ratio of the original subjective predictor's training standard deviation to its residual standard deviation, yielding $u_{ij}$. This kept predictor scales comparable under the shared ridge penalty.

The reported comparisons used three nested FIR models:

$$\begin{aligned}
\mathcal{M}_0 &= \mathcal{M}_{\mathrm{QuadO}}, \\
\mathcal{M}_C &= \mathcal{M}_0 + q_i\,\mathrm{ChoiceFIR}_{S1}, \\
\mathcal{M}_{CS} &= \mathcal{M}_C + u_{i1}\,\mathrm{FIR}_{S1} + u_{i2}\,\mathrm{FIR}_{S2}.
\end{aligned} \tag{S13}$$

The Quadratic Objective model contained the shared S1-, S2- and target-related baseline components and first- and second-order objective-evidence terms. The additional residual-choice response was aligned to S1 onset, and the residual-subjective responses to the corresponding stimulus onsets. FIR design and ridge fitting followed Methods; valid trials, fold assignments and held-out log-likelihood scoring followed the primary model comparison. The two cumulative held-out log-likelihood increments quantified the contribution of residual choice beyond objective evidence,

$$\Delta\mathcal{L}_{C|0} = \mathcal{L}_{\mathcal{M}_C}^{\mathrm{CV}} - \mathcal{L}_{\mathcal{M}_0}^{\mathrm{CV}}, \tag{S14}$$

and the additional contribution of subjective evidence after accounting for residual choice,

$$\Delta\mathcal{L}_{S|C} = \mathcal{L}_{\mathcal{M}_{CS}}^{\mathrm{CV}} - \mathcal{L}_{\mathcal{M}_C}^{\mathrm{CV}}. \tag{S15}$$

#### Residual-choice-adjusted temporal decoding and onset inference

The temporal control examined whether the progression toward the subjective mapping persisted after accounting for within-condition choice fluctuations. We added an S1-aligned residual-choice response to the primary within-trial decoder:

$$r_i(t) = \sum_{j=1}^{2} \sum_{k} \widehat{\beta}_{jk} d_{ijk}(t) a_j(S_{ij}, \ell_k) + q_i g(\ell_{i1}(t)) + \varepsilon_i(t). \tag{S16}$$

Here, $r_i(t)$ was the pupil response after subtracting the fitted intercept and event-related baseline components, $\widehat{\beta}_{jk}$ were the fixed first-order templates, and $a_j$ were their stimulus-level- and time-dependent amplitudes. The residual-choice response $g$ used the same 35-function cubic B-spline basis as the stimulus amplitudes and was estimated jointly with them. Pupil samples, baseline components, templates, temporal basis and ridge fitting followed Methods, including the sample-size adjustment of the ridge penalty for individual-session fits. Conversion to pupil-derived red proportions, anchoring at 50% and projection onto the objective and behavior-derived reference mappings also followed the primary analysis.

Session eligibility and onset inference followed the same Methods: both transition indices were tested from stimulus onset to target onset using 5,000 whole-session sign-flip permutations, with maximum-statistic correction across both stimuli, both transitions and time within each monkey. Onset required at least two consecutive significant 50-ms bins. For visualization, uncertainty bands extended 1.96 session-based standard errors around the pooled estimates of pupil-derived red proportions or the across-session mean projection indices, respectively (Supplementary Fig. S2). Comparing adjusted and primary onset estimates tested whether within-condition choice fluctuations accounted for the temporal ordering (Supplementary Table S9).

#### A.10 Right-eye sensitivity analysis

The right-eye analyses tested whether the principal pupil findings depended on which eye's signal was analyzed. Model-free pupil summaries, FIR modeling and evidence reconstruction were repeated using the right-eye channel from the same stable dual-stimulus recordings as the primary left-eye analyses. Each eye was baseline-corrected separately following Methods. Trials had to satisfy the baseline-validity criterion and have nonconstant pre-target signals in both eyes; pupil models used 50-ms response bins available for both channels. All trials were retained (Monkey R, 61,411 trials from 88 sessions; Monkey K, 90,482 trials from 140 sessions), giving identical trial identities and response-bin availability across eyes.

Model-free analyses examined whether the preference-related asymmetry was reproduced directly in right-eye pupil responses. Waveforms, stimulus-to-saccade window summaries and red-versus-green slope contrasts followed Methods. Waveforms weighted recording sessions equally, whereas window summaries pooled valid trials within each stimulus level. Window-summary CIs and slope contrasts used 10,000 complete-session bootstrap samples, with matched session draws across eyes (Supplementary Fig. S4a,b; Supplementary Table S19).

The model-based analyses examined whether subjective evidence retained its predictive advantage and whether the coefficient signs were preserved. The four FIR models were fitted separately to each eye, using the same trial-level fivefold splits, fixed behavior-derived mappings, ridge penalty and held-out scoring windows (Methods). Model comparisons used within-eye held-out log-likelihood increments (Supplementary Table S21). Quadratic Mix coefficient CIs and signed AUCs followed Methods, with 5,000 matched complete-session bootstrap refits across eyes. The eight first- and second-order AUC tests across both monkeys formed a separate Holm family for each eye (Supplementary Fig. S4c,d; Supplementary Table S20A).

Reconstruction analyses examined whether distortion direction and temporal ordering were preserved. Event-related baseline components and first-order templates were estimated separately for each eye. Overall and time-resolved reconstruction, uncertainty estimation, post-offset time-averaged DIs and projection indices followed the primary procedures, using the same behavior-derived reference mappings for both eyes (Methods: mapping reconstruction; within-trial decoding). Corresponding reconstructions used 5,000 matched complete-session bootstrap samples; the four animal-by-stimulus DI tests were Holm-corrected within each eye. Onset inference used the primary stimulus-onset-to-target windows and 5,000 whole-session sign flips with matched random seeds across eyes. Maximum-statistic correction was performed separately for each monkey and eye, and onsets required two consecutive significant 50-ms bins (Supplementary Fig. S5; Supplementary Table S20B,C).

#### A.11 Robustness of acquisition trends and session-level coupling

Additional analyses tested the robustness of the acquisition trends to the trend estimator and individual recording dates. Analyses used the same daily DIs and training-day order as the primary analysis, including sign reversal of Monkey R's DI values (Methods). HC3 intervals assessed slope uncertainty while allowing residual variance to differ across dates. Spearman correlations tested for monotonic trends without requiring a linear relationship, and Theil–Sen slopes assessed sensitivity to extreme DI values. Trial-count-weighted regression with HC3 intervals assessed whether trends depended on unequal trial contributions across dates. Each date was also omitted in turn to assess its influence on the linear slope. An approximate block-permutation test assessed trend significance while preserving the order of DI values within short blocks of adjacent recording dates. Blocks were randomly reordered 10,000 times. Two-sided probabilities were calculated by comparing the absolute permuted slopes with the absolute observed slope. Block length was the rounded cube root of the number of dates, with a minimum of three (four dates for Monkey R and five for Monkey K). Holm correction was applied separately within each analysis across the four animal-by-stimulus comparisons (Supplementary Table S16).

For session-level pupil–behavior coupling, we examined sensitivity to the correlation measure and individual sessions. Analyses used all finite paired behavioral DI and pupil-elasticity estimates, with Monkey R's DI values sign-reversed as in the primary coupling analysis (Methods). Spearman correlations assessed whether the relationship persisted when estimates were ranked. Sampling uncertainty was assessed by drawing 10,000 bootstrap samples of sessions with replacement, retaining each session's paired DI and pupil-elasticity estimates and recalculating Pearson and Spearman correlations. The session-level estimates were not refitted. Percentile CIs and two-sided empirical probabilities followed Statistics and reproducibility. Each session was also omitted in turn to quantify its influence on both correlation estimates. Holm correction was applied across the four animal-by-stimulus correlations separately for Pearson and Spearman bootstrap probabilities (Supplementary Table S24).

### Appendix B Supplementary Results

#### B.1 Behavioral-model robustness

Without lapse, the piecewise model with a knot fixed at 50% predicted held-out choices better than the linear model in both monkeys. Estimating the knot location separately for S1 and S2 further improved prediction, and the additive GAM outperformed both the fixed- and free-knot piecewise models. Adding symmetric or asymmetric lapse improved prediction for both the linear and fixed-knot piecewise models. The additive GAM with asymmetric lapse had the lowest held-out loss among the tested models without S1–S2 interactions (Supplementary Table S22A; Supplementary Methods). Thus, allowing stimulus-independent lapses did not remove the predictive advantage of nonlinear evidence weighting over constant-slope models.

The preferred-color sensitivity asymmetry persisted in the fixed-knot piecewise model with no lapse, symmetric lapse and asymmetric lapse. For both stimuli, slopes were steeper above 50% in Monkey R and below 50% in Monkey K, in the full-data fits and every training-fold fit (Supplementary Table S22B). The GAM's DI signs also persisted after adding asymmetric lapse. Here, DIs were calculated on the latent log-odds scale; their means across training-fold fits remained negative in Monkey R (without versus with lapse: S1, $-9.5$ versus $-13.7$; S2, $-12.3$ versus $-21.3$) and positive in Monkey K (S1, 8.6 versus 10.2; S2, 5.3 versus 7.6). The opposing sensitivity asymmetries therefore remained after accounting for stimulus-independent response lapses.

A shared monotone transformation predicted held-out choices better than models linear in either objective proportion or stimulus log odds (Supplementary Table S22A). Thus, expressing evidence as stimulus log odds did not account for the advantage of nonlinear weighting. Allowing separate S1 and S2 transformations improved prediction mainly in Monkey K, with little improvement in Monkey R.

Empirical red-choice log-odds gradients between adjacent stimulus levels also showed greater sensitivity on the red side in Monkey R and the green side in Monkey K. For each stimulus, mean gradients at low red-dot proportions were compared with those at high red-dot proportions. The between-animal difference in this low-minus-high contrast (Monkey K minus Monkey R), estimated using independent session resamples, was positive for both stimuli (S1, 0.1199; 95% CI [0.1070, 0.1337]; S2, 0.1055; 95% CI [0.0914, 0.1200]). These model-free gradients support the preferred-color sensitivity asymmetry independently of the GAM fits.

#### B.2 Two-dimensional GAM and local evidence sensitivity

In cross-validated model comparisons, the two-dimensional GAM, which allowed S1–S2 interactions, predicted held-out choices better than the additive GAM in both animals (mean log loss, two-dimensional versus additive: Monkey R, 0.5013 versus 0.5064; Monkey K, 0.4594 versus 0.4618; Supplementary Table S22A; Supplementary Methods). Its full-data predictions also more closely matched empirical choice log odds across the tested stimulus combinations (Supplementary Fig. S1e,f).

Within the fitted two-dimensional GAM, sensitivity to each stimulus depended on the other stimulus (Supplementary Fig. S1a–d). Mean sensitivity to joint increases in S1 and S2 red-dot proportions, $D_{\text{sum}}$, was greater in the red- than green-dominant region in Monkey R (red, 0.0929; green, 0.0647; red-minus-green difference, 0.0282; 95% CI [0.0170, 0.0411]). Conversely, mean sensitivity was greater in the green- than red-dominant region in Monkey K (red, 0.1097; green, 0.1238; red-minus-green difference, $-0.0140$; 95% CI [$-0.0262$, $-0.0024$]; Supplementary Fig. S1g–j). The corresponding red-minus-green differences in the additive GAM were 0.0415 in Monkey R (95% CI [0.0311, 0.0529]) and $-0.0382$ in Monkey K (95% CI [$-0.0492$, $-0.0280$]). Thus, allowing S1–S2 interactions improved prediction without changing the direction of the preferred-color sensitivity asymmetry, although its estimated magnitude was smaller than in the additive GAM.

#### B.3 Session-blocked and nested pupil-model validation

Subjective models retained their predictive advantage in held-out recording sessions, both with full-data behavioral mappings fixed across folds and with mappings estimated only from training sessions (Supplementary Table S3B; Supplementary Methods). The Linear Subjective model outperformed Linear Objective under both procedures (cumulative held-out log-likelihood gain, fixed versus training-only mappings: Monkey R, 7193.0 versus 7181.1; Monkey K, 2976.0 versus 2988.6). Quadratic Mix also outperformed Quadratic Objective (fixed versus training-only mappings: Monkey R, 51.4 versus 39.8; Monkey K, 101.3 versus 121.7). Adding the objective second-order term improved prediction with either objective or subjective first-order terms (Supplementary Table S3B). The predictive advantage of behavior-derived subjective proportions therefore generalized across sessions and did not require choices from the test sessions to estimate the mappings.

#### B.4 FIR design and regularization sensitivity

The Quadratic Mix design matrix contained 490 predictor columns, with numerical ranks of 472 in Monkey R and 490 in Monkey K. Entropy effective ranks were 142.4 and 154.5, respectively (Supplementary Methods). The temporal-decoder design had numerical rank 483 of 490 in both monkeys and effective ranks of 167.1 and 135.1. Condition numbers were large even after excluding numerically zero directions (Quadratic Mix: Monkey R, $1.85 \times 10^8$; Monkey K, $4.38 \times 10^9$; temporal decoder: Monkey R, $3.26 \times 10^9$; Monkey K, $4.57 \times 10^{11}$). Some predictor pairs were strongly correlated, although mean absolute correlations between FIR blocks were at most 0.029. These dependencies made some coefficient combinations difficult to estimate separately, supporting the use of regularization.

Despite these dependencies, the first-order subjective-evidence coefficients and time-averaged pupil-derived DIs retained their directions and similar magnitudes over penalties near those used in the primary analysis. At Quadratic Mix ridge penalties of 1, 10 and 100, the first-order subjective-evidence coefficients retained positive signed AUCs in Monkey R and negative signed AUCs in Monkey K for both S1 and S2 (Supplementary Fig. S6). At a penalty of 1000, first-order AUC magnitudes decreased. For temporal-decoder penalties of 25, 50 and 100, respectively, time-averaged DIs were similar in Monkey R (S1, $-191.4$, $-190.1$, $-187.6$; S2, $-64.5$, $-64.4$, $-64.1$) and Monkey K (S1, 167.1, 164.4, 159.5; S2, 159.2, 155.1, 148.8). The trajectories of pupil-derived red proportions remained highly similar when the ridge penalty was changed from 50 to 25 or 100 (correlations with the primary fit, $r > 0.99$ in both monkeys).

#### B.5 First-order iterative reconstruction and validation

Alternating pupil-mapping estimation with FIR refitting preserved the animal-specific distortion directions. The first iteration yielded negative DIs for both stimuli in Monkey R (S1, $-196.6$; S2, $-99.5$) and positive DIs in Monkey K (S1, 178.3; S2, 203.9). Training log likelihood selected iteration 1 for Monkey R and iteration 2 for Monkey K, both in the full-data fit and in every outer-training fold. The selected full-data DIs were unchanged in Monkey R and were 180.1 for S1 and 219.2 for S2 in Monkey K. DI signs were preserved from the first to the selected iteration in all 20 stimulus-by-fold comparisons (Supplementary Table S23; Supplementary Methods). The selected pupil-derived mappings also predicted pupil responses in held-out sessions better than the behavior-derived mappings, with both estimated only from training sessions and entered into otherwise identical first-order FIR models (cumulative held-out log-likelihood difference, pupil-derived minus behavior-derived: Monkey R, 886.9; Monkey K, 2198.9). Gains were positive in four of five Monkey R folds and all five Monkey K folds (Supplementary Table S23).

#### B.6 Fixed-template recovery and cross-fitted reconstruction

Objective-linear simulations yielded mean recovered DIs close to zero across both stimuli and animals (range, $-0.11$ to 0.05; root-mean-square recovery error, 10.5–20.4 squared percentage points). Every 95% simulation interval included zero, providing no evidence that reconstruction introduced systematic distortion from a linear mapping. Across all four generating mappings, the largest absolute mean bias was 0.11 squared percentage points. The observed pupil-derived, behavior-derived and sign-reversed behavior-derived mappings yielded mean recovered DIs close to their generating values and with the correct signs (Supplementary Table S7A; Supplementary Methods). The 95% simulation intervals for the observed pupil-derived mapping excluded zero for both stimuli in both animals. The weaker Monkey K S2 behavior-derived mapping and its sign-reversed counterpart had intervals spanning zero, indicating less reliable detection of those smaller injected distortions despite accurate mean recovery.

Pooled DIs changed little when templates were estimated only from training sessions and mappings were reconstructed from held-out sessions (fixed-template versus cross-fitted: Monkey R S1, $-196.6$ versus $-196.9$; S2, $-99.3$ versus $-99.4$; Monkey K S1, 178.3 versus 178.2; S2, 203.9 versus 204.5). The largest absolute change was 0.6 squared percentage points. Cross-fitted 95% CIs, obtained with templates fixed during resampling, excluded zero for both stimuli in both animals, and every held-out fold retained the characteristic direction (20 of 20 stimulus-by-fold estimates; Supplementary Table S7B). The distortion directions therefore did not depend on reusing the reconstructed sessions to estimate the templates.

#### B.7 Robustness of session-level pupil–behavior coupling

Pearson and Spearman correlations between behavioral DI and pupil elasticity remained positive after each session was omitted in turn (Supplementary Methods). Pearson correlations with session-bootstrap CIs were positive for both stimuli in both animals (Monkey R S1, $r = 0.137$; 95% CI $[-0.109, 0.426]$; S2, $r = 0.253$; 95% CI $[0.034, 0.451]$; Monkey K S1, $r = 0.255$; 95% CI $[0.070, 0.416]$; S2, $r = 0.268$; 95% CI

[0.139, 0.396]). Both Monkey K correlations remained significant after Holm correction, whereas neither Monkey R correlation did ($P_{\text{Holm}}$: Monkey R S1, 0.312; S2, 0.053; Monkey K S1, 0.025; S2, 0.002). Spearman correlations gave the same significance pattern ($P_{\text{Holm}}$: Monkey R S1, 0.133; S2, 0.060; Monkey K S1, 0.046; S2, 0.002; Supplementary Table S24). Thus, the positive correlations were not driven by a single session, with the strongest statistical support in Monkey K.

#### B.8 Deterministic temporal-transition recovery

In noiseless recovery simulations with the primary 35-spline, $\lambda = 50$ decoder, neutral-to-objective transitions (50% to Obj.) imposed at the observed 100–150-ms onsets were recovered at or after their generating times (10%-crossing bias, 0 to +50 ms). For objective-to-subjective transitions (Obj. to Subj.) imposed at the observed 750–900-ms onsets, the 10% crossing occurred 50 ms early, whereas the 50%-crossing bias ranged from 0 to +50 ms. Across all nine combinations of spline number and ridge penalty, the largest early shift in simulations matched to the eight observed transition onsets was 150 ms, with fewer spline functions producing the largest shifts (Supplementary Fig. S3; Supplementary Table S10; Supplementary Methods). These decoder-induced shifts were smaller than the observed 600–800-ms separation between the two transitions, supporting their temporal ordering.

#### B.9 Residual-choice controls

The cross-fitted residual-choice regressor had little remaining correlation with either stimulus (across-fold ranges: Monkey R S1, $[-0.035, 0.016]$; S2, $[-0.010, 0.006]$; Monkey K S1, $[-0.011, 0.006]$; S2, $[-0.013, 0.009]$; Supplementary Methods). Every training fold contained all 49 stimulus combinations, each with both choices. Adding residual choice to Quadratic Objective improved held-out pupil prediction (cumulative log-likelihood gain: Monkey R, 9802.3; Monkey K, 2542.7). Adding the residual subjective-evidence predictors to this choice-adjusted model produced further gains (cumulative log-likelihood gain: Monkey R, 143.6; Monkey K, 53.8), indicating that subjective evidence retained predictive information beyond the objective terms and choice fluctuations within the same stimulus combination.

The temporal ordering was also preserved after residual-choice adjustment (Supplementary Fig. S2). Adjusted neutral-to-objective transitions were detected during stimulus presentation (Monkey R: S1, 100 ms; S2, 100 ms; Monkey K: S1, 100 ms; S2, 150 ms). Objective-to-subjective transitions were detected later, during the post-stimulus delay (Monkey R: S1, 900 ms; S2, 850 ms; Monkey K: S1, 850 ms; S2, 750 ms). All four transition tests in each monkey included globally significant time bins (minimum corrected $P = 0.0002$), and onset estimates changed by at most 50 ms relative to the primary analysis (Supplementary Table S9). The later transition therefore was not explained solely by choice fluctuations within matched stimulus conditions.

#### B.10 Right-eye sensitivity of the core pupil findings

Right-eye model-free responses reproduced the preference-related asymmetry: pupil responses varied more strongly with red-dot proportion for red- than green-dominant arrays in Monkey R and for green- than red-dominant arrays in Monkey K, for both S1 and S2 (Supplementary Fig. S4a,b; Supplementary Table S19; Supplementary Methods). Right-eye cross-validation also preserved the predictive advantage of subjective over objective proportions (Supplementary Table S21). Linear Subjective outperformed Linear Objective (cumulative held-out log-likelihood gain: Monkey R, 6965.9; Monkey K, 2950.1), and Quadratic Mix outperformed Quadratic Objective (Monkey R, 146.4; Monkey K, 116.1). Quadratic Mix also outperformed both linear models in both animals. Right-eye first-order subjective-evidence coefficients retained the sustained positive polarity in Monkey R and negative polarity in Monkey K (all $P_{\text{Holm}} = 0.003$; Supplementary Fig. S4c,d). The second-order objective-evidence signed AUCs also retained their left-eye signs and remained significant after correction (all $P_{\text{Holm}} \leq 0.013$; Supplementary Table S20A).

Across the seven objective stimulus proportions, the largest absolute difference between left- and right-eye overall reconstructed mappings was less than 0.45 percentage points (Supplementary Fig. S5a,b). Time-averaged pupil-derived DIs were negative for both stimuli in Monkey R (S1, $-185.1$; S2, $-63.2$) and positive for both in Monkey K (S1, 162.4; S2, 144.9; all $P_{\text{Holm}} = 0.002$; Supplementary Table S20B). Neutral-to-objective differentiation also preceded progression toward the behavior-derived mapping for both stimuli in both animals (Supplementary Fig. S5c–f). The objective-to-subjective transition remained within the post-stimulus memory-maintenance period, and all eight right-eye onset estimates differed from their left-eye counterparts by at most 50 ms (Supplementary Table S20C). Thus, the reconstructed distortion directions and their temporal ordering were consistent across eyes.

#### B.11 Robustness of acquisition trends

All four training slopes retained their full-data directions after each recording date was omitted in turn: positive for both stimuli in Monkey R and for S1 in Monkey K, and negative for S2 in Monkey K. However, no trend remained significant after Holm correction in the additional analyses using HC3 uncertainty estimates, rank correlations, trial-count weighting or block permutations (Supplementary Table S16; Supplementary Methods). For Monkey K S1, the slope with HC3 uncertainty estimates was 0.62 per recorded training day (95% CI [0.09, 1.14]; $P_{\mathrm{Holm}} = 0.087$); Holm-corrected probabilities for Spearman correlation, trial-count-weighted HC3 regression and block permutation were 0.224, 0.051 and 0.407, respectively. Monkey R S1 had a slope of 1.41 (HC3 95% CI [0.11, 2.71]; $P_{\mathrm{Holm}} = 0.102$). Thus, the trend directions were not driven by a single recording date, but statistical support for training-related change depended on how uncertainty and temporal dependence were handled.

### Appendix C Supplementary Figures

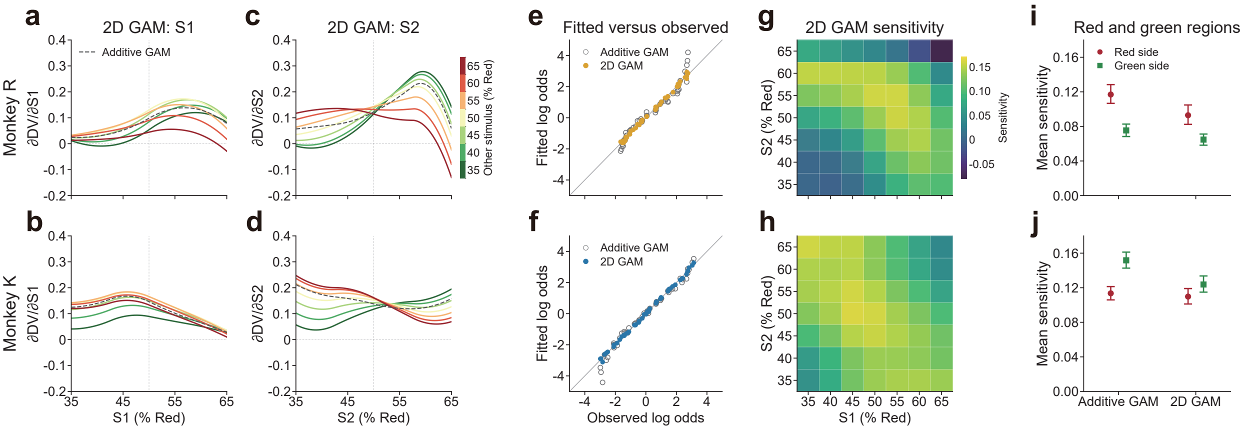



**Fig. S1 Two-dimensional GAM fits and evidence sensitivity.** Top and bottom rows show Monkeys R and K, respectively. **a–d**, Partial derivatives of predicted red-choice log odds (DV) with respect to S1 (**a,b**) and S2 (**c,d**), in log odds per percentage point. Colored curves show the two-dimensional GAM at the seven fixed levels of the other stimulus; dashed black curves show the additive GAM. The shared color key denotes fixed S2 in **a,b** and fixed S1 in **c,d**. In the two-dimensional GAM, sensitivity to each stimulus varied with the level of the other stimulus. **e,f**, Full-data fitted versus empirical red-choice log odds for the 49 stimulus combinations. Open gray symbols denote the additive GAM; filled symbols denote the two-dimensional GAM. The gray diagonal marks equality. **g,h**, Two-dimensional GAM sensitivity, $D_{\text{sum}} = (\partial \text{DV}/\partial S_1 + \partial \text{DV}/\partial S_2)/2$, evaluated at the $7 \times 7$ tested combinations. Rows within each matrix represent S2 and columns represent S1; the color scale is shared across animals. **i,j**, Mean sensitivity in the red-dominant ($S_1 + S_2 > 100$; red circles) and green-dominant ($S_1 + S_2 < 100$; green squares) regions for each model. Means weight the 21 combinations in each region equally and exclude the seven neutral combinations. Points and error bars denote full-data estimates and 95% percentile CIs from 5,000 paired complete-session bootstrap refits (Supplementary Methods). Greater sensitivity in each animal's preferred-color region persisted after allowing S1–S2 interactions.

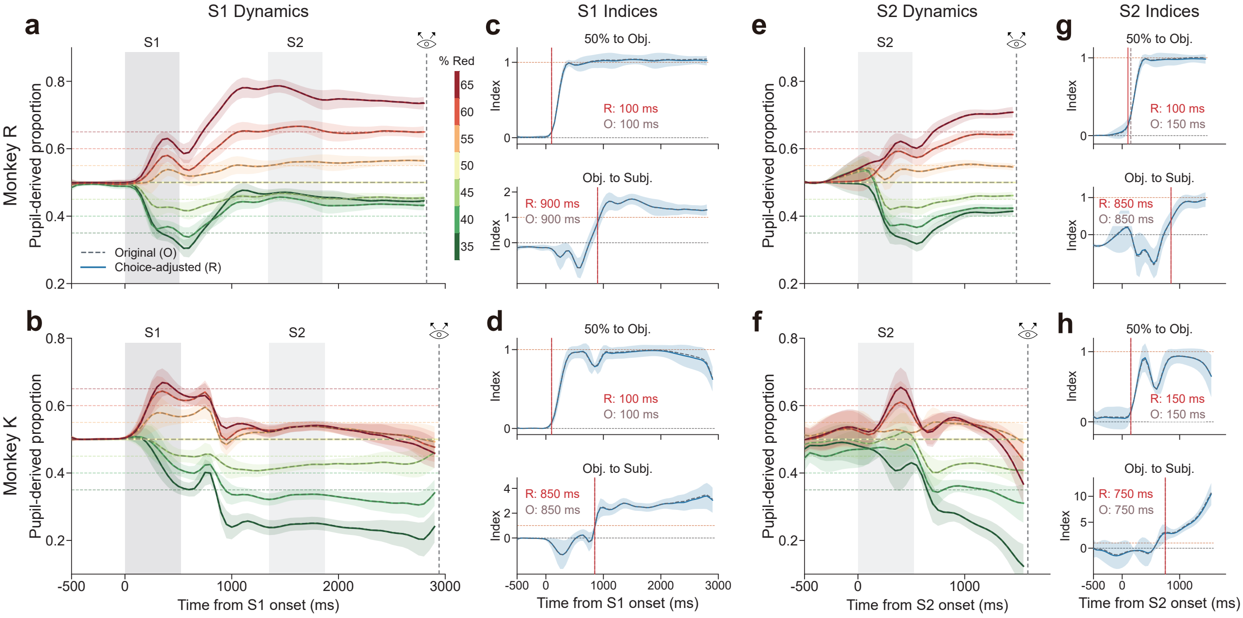


**Fig. S2 Original and cross-fitted residual-choice-adjusted pupil dynamics.** Top and bottom rows show Monkeys R and K, respectively. **a,b,e,f**, Trajectories of pupil-derived red proportions for S1 (**a,b**) and S2 (**e,f**). Muted dashed curves show the primary reconstruction; solid colored curves show the reconstruction after jointly including an S1-aligned, cross-fitted residual-choice response (Supplementary Methods). Shading spans the adjusted pooled estimates $\pm 1.96$ standard errors calculated across sessions. **c,d,g,h**, Corresponding projection indices for S1 (**c,d**) and S2 (**g,h**): 50% to Obj. above and Obj. to Subj. below. Dashed gray and solid blue curves show the original and adjusted across-session mean indices, respectively; shading spans the adjusted means $\pm 1.96$ standard errors. Vertical lines and O/R labels identify original and adjusted onsets, respectively. Color coding, event annotations, reference lines, projection-index definitions and onset criteria follow Fig. 3. Numerical onsets are reported in Supplementary Table S9. After residual-choice adjustment, the 50% to Obj. transition still preceded the Obj. to Subj. transition.

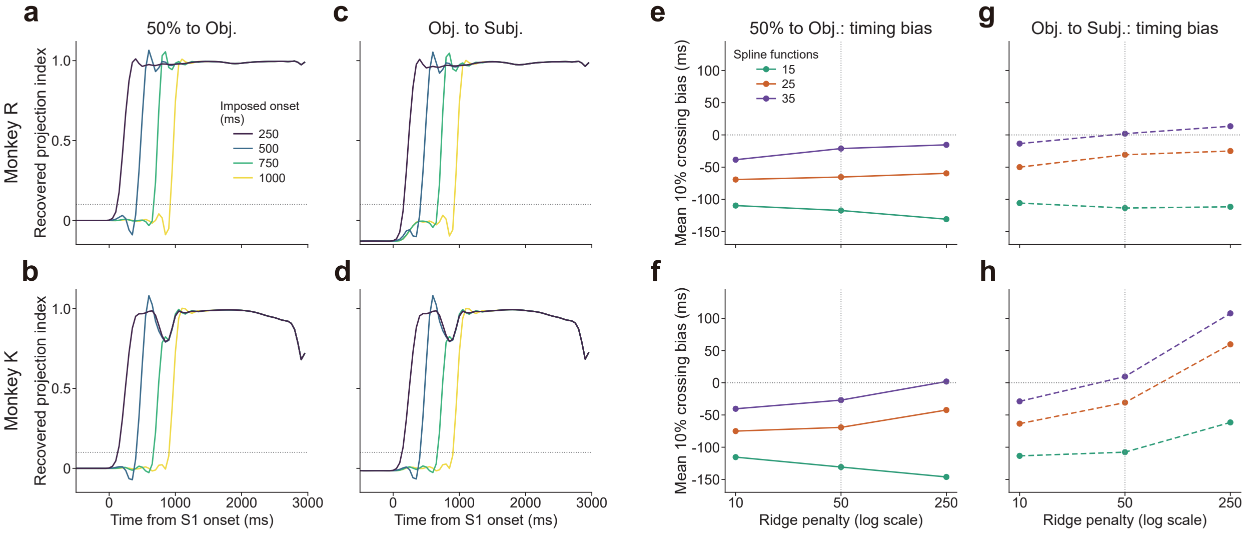


**Fig. S3 Deterministic recovery of abrupt temporal transitions.** Top and bottom rows show Monkeys R and K, respectively. 50% denotes the neutral mapping; Obj. and Subj. denote the objective mapping and the subjective mapping estimated from choices, respectively. **a,b**, Recovered S1 projection indices for noiseless abrupt 50% to Obj. transitions. **c,d**, Corresponding recovery for Obj. to Subj. transitions. In **a–d**, colors denote imposed onsets of 250, 500, 750 and 1,000 ms after S1 onset, using 35 spline functions and ridge penalty $\lambda = 50$. Projection indices of 0 and 1 correspond to the starting and final mappings; horizontal dotted lines mark the 10% crossing threshold. **e,f**, Mean 10%-crossing timing bias for 50% to Obj. transitions (solid lines). **g,h**, Corresponding bias for Obj. to Subj. transitions (dashed lines). Bias is the recovered crossing time minus the imposed onset, averaged over all tested onsets from 0 to 1,000 ms and both stimuli. Negative and positive values indicate earlier and later recovery, respectively. In **e–h**, colors denote 15, 25 or 35 spline functions. Ridge penalty is shown on a logarithmic axis; vertical dotted lines mark $\lambda = 50$, and horizontal dotted lines mark zero bias. Simulations matched to the eight observed transition onsets, including both 10% and 50% crossings and the parameter-sensitivity ranges, are reported in Supplementary Table S10. In simulations matched to the observed onsets, shifts toward earlier recovery were smaller than the separation between the two transitions, supporting their temporal ordering.

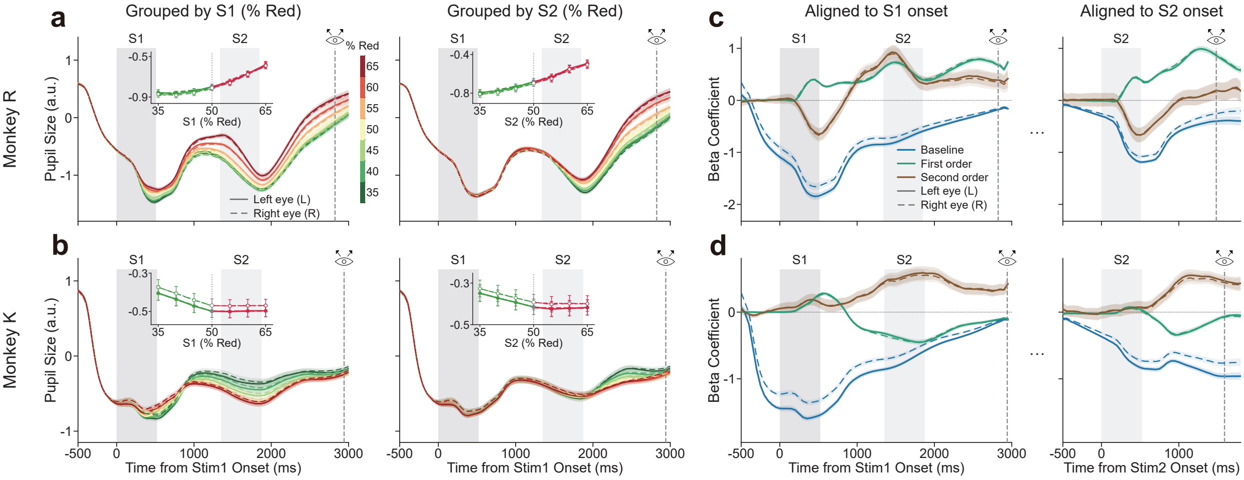


**Fig. S4 Left- and right-eye pupil responses.** Top and bottom rows show Monkeys R (88 sessions) and K (140 sessions), respectively. Solid and long-dashed curves in the main plots denote the left (L) and right (R) eyes. **a,b**, Model-free pupil responses grouped by S1 (left) or S2 (right) red-dot proportion. Shading denotes pointwise 95% CIs across session means. Insets show pooled trial-mean responses from the corresponding stimulus onset to the direct paired mean saccade time; error bars denote 95% CIs from 10,000 complete-session bootstrap samples. Filled and open symbols denote left- and right-eye estimates, respectively. **c,d**, Event-related baseline components, first-order subjective-evidence coefficients and second-order objective-evidence coefficients from separate Quadratic Mix fits to each eye, aligned to S1 (left) or S2 (right). Shading denotes pointwise 95% CIs from 5,000 complete-session bootstrap refits. Color coding, event annotations and inset regression conventions follow Fig. 2. Numerical slope asymmetries and coefficient AUCs are reported in Supplementary Tables S19 and S20A. Both eyes showed similar preference-related response asymmetries and the same directions of the first- and second-order effects.

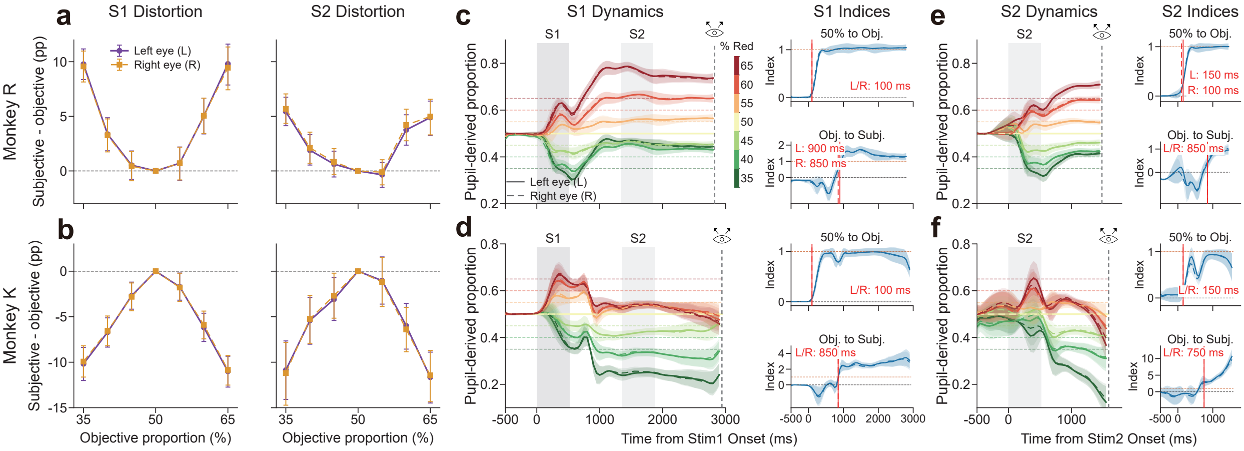


**Fig. S5 Left- and right-eye reconstructions of evidence representations.** Top and bottom rows show Monkeys R and K, respectively. Solid and long-dashed curves denote the left (L) and right (R) eyes. **a,b**, Overall pupil-derived red proportions minus objective red proportions for S1 (left) and S2 (right), expressed in percentage points (pp). Purple circles and orange squares denote left- and right-eye estimates, respectively; error bars denote pointwise 95% CIs from 5,000 complete-session bootstrap samples. **c–f**, Time-resolved trajectories of pupil-derived red proportions and corresponding projection indices for S1 (**c,d**) and S2 (**e,f**). Colored bands around the reconstructed trajectories denote pointwise 95% CIs from 5,000 complete-session bootstrap samples. The upper- and lower-right plots show the 50% to Obj. and Obj. to Subj. indices, respectively; blue bands span the across-session mean indices $\pm 1.96$ standard errors. Red vertical lines and labels mark eye-specific onsets; L/R indicates identical onsets for the two eyes. Stimulus color coding, event annotations, reference lines, projection-index definitions and onset criteria follow Fig. 3. Numerical DIs and onsets are reported in Supplementary Table S20B,C. Animal-specific distortion directions and the temporal ordering of the two transitions were consistent across eyes.

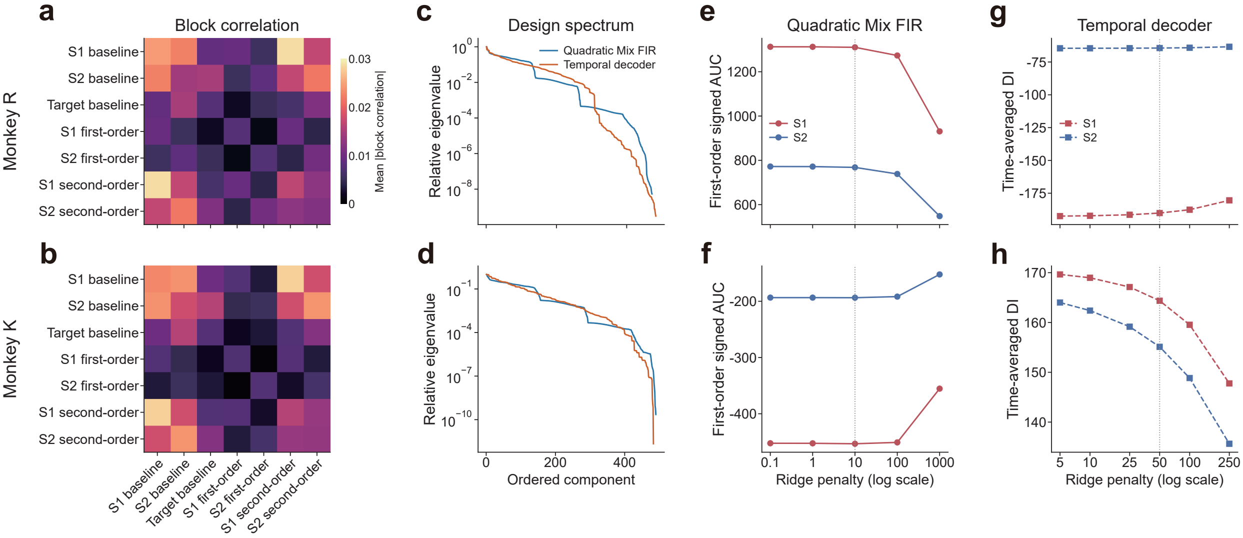


**Fig. S6 FIR design and regularization sensitivity.** Top and bottom rows show Monkeys R and K, respectively. **a,b**, Mean absolute correlations between 70-lag blocks of the centered Quadratic Mix design, excluding self-correlations. Baseline blocks describe event-related responses; first-order blocks use subjective evidence and second-order blocks use objective evidence. The shared color scale spans 0–0.03. **c,d**, Relative eigenspectra of the 490-column Quadratic Mix FIR (blue) and temporal-decoder (orange) designs, shown on a logarithmic vertical axis. **e,f**, Signed AUCs of the first-order subjective-evidence coefficients across ridge penalties, integrated from stimulus onset to the corresponding mean saccade time. Circles and solid lines denote S1 (red) and S2 (blue); vertical dotted lines mark the primary penalty of 10. **g,h**, Time-averaged DIs from the temporal decoder across ridge penalties, using the primary post-offset analysis windows. Squares and dashed lines denote S1 (red) and S2 (blue); vertical dotted lines mark the primary penalty of 50. Penalty axes in **e–h** are logarithmic (Supplementary Methods). The signs of the first-order AUCs and time-averaged DIs were preserved across ridge penalties near the primary settings.

### Appendix D Supplementary Tables

The tables below report the complete numerical summaries underlying the principal and control analyses. Statistical procedures are described in Methods, with analysis-specific details provided in the table legends. The confidence intervals for the ordinary and HC3 acquisition slopes are model-based intervals, as specified in the corresponding captions. Holm-adjusted probabilities refer only to the prespecified family identified in each caption; separate families were not pooled across tables. Pointwise waveform intervals and descriptive time-series intervals are not reproduced here because their numerical source data will be made publicly available upon journal publication.

**Table S1**: **Model-free behavioral and pupil summaries.** The red-choice rate is reported as a percentage. The decision-surface contrast is the mean gradient in the red-choice region minus that in the green-choice region. Pupil asymmetry is $|\beta_{\mathrm{red}}| - |\beta_{\mathrm{green}}|$, based on mean pupil size from the corresponding stimulus onset to the direct paired mean stimulus-to-saccade endpoint. Positive values indicate stronger red-side modulation. All intervals were obtained with 10,000 complete-session bootstrap samples.

| Monkey | Measure | Estimate | 95% CI | Sessions |
| --- | --- | --- | --- | ---: |
| R | Red-choice rate (%) | 53.770 | [52.585, 54.934] | 88 |
| K | Red-choice rate (%) | 48.504 | [47.565, 49.439] | 140 |
| R | Decision-surface gradient contrast | 0.008392 | [0.007046, 0.009098] | 88 |
| K | Decision-surface gradient contrast | −0.003953 | [−0.005157, −0.002675] | 140 |
| R | S1 pupil slope asymmetry | 0.010667 | [0.008989, 0.012295] | 88 |
| R | S2 pupil slope asymmetry | 0.005513 | [0.003439, 0.007646] | 88 |
| K | S1 pupil slope asymmetry | −0.006162 | [−0.006815, −0.005187] | 140 |
| K | S2 pupil slope asymmetry | −0.004290 | [−0.004971, −0.003072] | 140 |

**Table S2**: **Confirmatory tests of behavioral distortion indices.** The distortion index (DI) is the signed integral of the inferred mapping from objective to subjective proportions minus its 35–65% endpoint chord, expressed in squared percentage points. The contrast $D = |A_1| - |A_2|$, where $A_1$ and $A_2$ are the S1 and S2 DIs, respectively, compares distortion magnitude between stimuli. The two-sided DI tests and one-sided comparisons of absolute DI between S1 and S2 formed one six-test Holm family across both monkeys. All estimates used 5,000 complete-session bootstrap refits.

| Monkey | Effect | Alternative | Estimate | 95% CI low | 95% CI high | Raw $P$ | Holm $P$ | Significant |
|---|---|---|---|---|---|---|---|---|
| R | S1 DI | $\neq 0$ | −112.059 | −126.079 | −98.419 | 0.0004 | 0.0020 | Yes |
| R | S2 DI | $\neq 0$ | −98.927 | −111.150 | −86.903 | 0.0004 | 0.0020 | Yes |
| R | $D = \lvert A_1\rvert - \lvert A_2\rvert$ | $> 0$ | 13.132 | −4.503 | 30.319 | 0.0650 | 0.0650 | No |
| K | S1 DI | $\neq 0$ | 70.117 | 60.665 | 79.896 | 0.0004 | 0.0020 | Yes |
| K | S2 DI | $\neq 0$ | 37.193 | 27.768 | 46.367 | 0.0004 | 0.0020 | Yes |
| K | $D = \lvert A_1\rvert - \lvert A_2\rvert$ | $> 0$ | 32.924 | 21.459 | 44.327 | 0.0002 | 0.0012 | Yes |

**Table S3**: **Cross-validated pupil-model prediction with trial-level and session-blocked splits.** Values are cumulative held-out log-likelihood differences; positive values favor the model named first. **A**: primary fivefold cross-validation held out individual trials while using behavioral mappings estimated from the full behavioral dataset. **B**: fivefold cross-validation held out complete recording sessions; the corresponding difference per held-out trial is given in parentheses. Fixed mapping retained the full-data behavioral mappings. Nested mapping re-estimated both the linear choice reference and additive GAM using only the outer-training sessions before fitting the pupil model and predicting the untouched outer-test sessions.

**A. Primary trial-level cross-validation**

| Model contrast | Monkey R $\Delta$LL | Monkey K $\Delta$LL |
|---|---|---|
| Linear Subjective − Linear Objective | +7243.1 | +2983.2 |
| Quadratic Objective − Linear Objective | +9119.7 | +5719.3 |
| Quadratic Mix − Quadratic Objective | +57.2 | +92.3 |
| Quadratic Mix − Linear Subjective | +1933.9 | +2828.3 |

**B. Fixed-mapping and nested session-blocked cross-validation**

| Behavioral mapping | Model contrast | Monkey R $\Delta$LL | Monkey K $\Delta$LL |
|---|---|---|---|
| Fixed full-data | Linear Subjective − Linear Objective | +7193.0 (+0.117130) | +2976.0 (+0.032891) |
| Nested training-only | Linear Subjective − Linear Objective | +7181.1 (+0.116935) | +2988.6 (+0.033029) |
| Mapping-independent | Quadratic Objective − Linear Objective | +9032.6 (+0.147084) | +5702.7 (+0.063025) |
| Fixed full-data | Quadratic Mix − Quadratic Objective | +51.4 (+0.000837) | +101.3 (+0.001120) |
| Nested training-only | Quadratic Mix − Quadratic Objective | +39.8 (+0.000647) | +121.7 (+0.001345) |
| Fixed full-data | Quadratic Mix − Linear Subjective | +1890.9 (+0.030791) | +2827.9 (+0.031254) |
| Nested training-only | Quadratic Mix − Linear Subjective | +1891.2 (+0.030796) | +2835.8 (+0.031341) |

**Table S4**: **Stimulus color settings and post hoc luminance measurements.** **A**: mean luminance measured on the monitor used for formal recordings. **B**: red–green RGB pairs and their use in the main single-stimulus, stable dual-stimulus and acquisition analyses. RGB values are the nominal inputs to MonkeyLogic on a 0–1 scale, before conversion to integer display values. Measurement procedures are described in Methods.

**A: measured luminance**

| Color | Nominal RGB | No. of readings | Mean luminance ($\mathrm{cd\,m^{-2}}$) |
|---|---|---:|---:|
| Red | $(1, 0, 0)$ | 10 | 46.467 |
| Red | $(0.7, 0, 0)$ | 10 | 21.075 |
| Green | $(0, 0.8, 0)$ | 10 | 115.310 |
| Green | $(0, 0.5, 0)$ | 10 | 41.355 |
| Green | $(0, 0.55, 0)$ | 10 | 50.239 |

**B: RGB pairs and analyzed datasets**

| Setting | Red RGB | Green RGB | Analyzed datasets |
|---|---|---|---|
| A | $(1, 0, 0)$ | $(0, 0.8, 0)$ | Single-stimulus main analysis: Monkey K, 21 sessions. |
| B | $(0.7, 0, 0)$ | $(0, 0.5, 0)$ | Single-stimulus main analyses: Monkey R, 57 sessions; Monkey K, 5 sessions. |
| C | $(0.7, 0, 0)$ | $(0, 0.55, 0)$ | Stable dual-stimulus recordings in both monkeys; acquisition analyses: Monkey R, 46 dates; Monkey K, 93 dates. |

**Table S5**: **Signed coefficient AUCs from the Quadratic Mix FIR model.** Coefficients were integrated from the onset of the corresponding stimulus to the directly estimated mean saccade endpoint, with linear interpolation at the exact endpoint. AUC units are pupil arbitrary units multiplied by milliseconds. All eight two-sided tests formed one Holm family and used 5,000 complete-session bootstrap refits.

| Monkey | Stimulus | Effect | Endpoint (ms) | Signed AUC | 95% CI low | 95% CI high | Holm $P$ | Significant |
|---|---|---|---:|---:|---:|---:|---:|---|
| R | S1 | Subjective linear | 2825.2 | 1310.350 | 1225.748 | 1394.221 | 0.0032 | Yes |
| R | S1 | Objective quadratic | 2825.2 | 734.356 | 429.967 | 1035.134 | 0.0032 | Yes |
| R | S2 | Subjective linear | 1485.1 | 768.136 | 720.395 | 813.180 | 0.0032 | Yes |
| R | S2 | Objective quadratic | 1485.1 | −254.881 | −440.535 | −70.488 | 0.0092 | Yes |
| K | S1 | Subjective linear | 2942.2 | −453.356 | −507.778 | −397.564 | 0.0032 | Yes |
| K | S1 | Objective quadratic | 2942.2 | 953.323 | 742.008 | 1176.680 | 0.0032 | Yes |
| K | S2 | Subjective linear | 1591.4 | −193.635 | −231.220 | −154.552 | 0.0032 | Yes |
| K | S2 | Objective quadratic | 1591.4 | 436.165 | 308.550 | 562.974 | 0.0032 | Yes |

**Table S6**: **Time-averaged pupil-derived distortion indices and projection-index onsets.** 50% denotes the neutral mapping; Obj. and Subj. denote the objective mapping and the subjective mapping estimated from choices, respectively. **A**: the pupil-derived distortion index (DI) was averaged over the stimulus-specific post-offset window and is expressed in squared percentage points. The four two-sided DI tests formed one Holm family. **B**: onsets were inferred with a one-sided global maximum-statistic correction across all four projection tests and all bins in their test windows. Onset was the first of at least two consecutive significant 50-ms bins. The one-sample $t$ statistic at onset used 87 degrees of freedom in Monkey R and 139 in Monkey K. Global $P$ values were obtained by permutation. Both analyses used 5,000 complete-session resamples or sign-flip permutations.

**A: post-offset time-averaged DI**

| Monkey | Stimulus | Window (ms) | Time-averaged DI | 95% CI low | 95% CI high | Holm $P$ | Significant |
|---|---|---|---:|---:|---:|---:|---|
| R | S1 | 550–2650 | −190.101 | −216.224 | −162.489 | 0.0016 | Yes |
| R | S2 | 550–1300 | −64.373 | −86.764 | −40.944 | 0.0016 | Yes |
| K | S1 | 550–2650 | 164.361 | 142.895 | 185.581 | 0.0016 | Yes |
| K | S2 | 550–1300 | 155.111 | 115.824 | 194.873 | 0.0016 | Yes |

**B: projection-index onsets**

| Monkey | Stimulus | Transition | Test window | Onset (ms) | $t$ at onset | Global $P$ at onset | Sessions |
|---|---|---|---|---:|---:|---:|---:|
| R | S1 | 50% to Obj. | Stimulus onset to target onset | 100 | 6.459 | 0.0002 | 88 |
| R | S1 | Obj. to Subj. | Stimulus onset to target onset | 900 | 4.080 | 0.0010 | 88 |
| R | S2 | 50% to Obj. | Stimulus onset to target onset | 150 | 8.919 | 0.0002 | 88 |
| R | S2 | Obj. to Subj. | Stimulus onset to target onset | 850 | 2.844 | 0.0498 | 88 |
| K | S1 | 50% to Obj. | Stimulus onset to target onset | 100 | 3.022 | 0.0400 | 140 |
| K | S1 | Obj. to Subj. | Stimulus onset to target onset | 850 | 9.073 | 0.0002 | 140 |
| K | S2 | 50% to Obj. | Stimulus onset to target onset | 150 | 3.557 | 0.0086 | 140 |
| K | S2 | Obj. to Subj. | Stimulus onset to target onset | 750 | 3.745 | 0.0040 | 140 |

**Table S7**: **Fixed-template recovery and fully cross-fitted reconstruction.** DI is expressed in squared percentage points. **A**: each cell shows the known generating DI → mean recovered DI [95% simulation interval] across 10,000 simulations using randomly signed session residuals. **B**: fixed-template and fully cross-fitted DIs are pooled estimates over the same sessions. Cross-fitted 95% CIs are from 5,000 complete-session resamples of the held-out projection statistics, with the five training-only template estimates kept fixed. “Directional folds” counts held-out folds whose cross-fitted DI was negative in Monkey R or positive in Monkey K.

**A: fixed-template null and recovery simulations**

| Generating mapping | Monkey R S1 | Monkey R S2 | Monkey K S1 | Monkey K S2 |
|---|:---:|:---:|:---:|:---:|
| Objective-linear null | 0.00 → 0.05 [−23.42, 23.67] | 0.00 → 0.04 [−20.44, 20.24] | 0.00 → −0.01 [−22.42, 22.31] | 0.00 → −0.11 [−40.03, 39.85] |
| Observed reconstruction | −196.59 → −196.54 [−220.01, −172.91] | −99.29 → −99.25 [−119.74, −79.05] | 178.26 → 178.25 [155.84, 200.57] | 203.89 → 203.78 [163.86, 243.74] |
| Behavior-derived mapping | −110.75 → −110.70 [−134.17, −87.07] | −98.77 → −98.73 [−119.22, −78.53] | 68.52 → 68.51 [46.10, 90.84] | 36.42 → 36.31 [−3.61, 76.27] |
| Sign-reversed behavior mapping | 110.75 → 110.79 [87.33, 134.42] | 98.77 → 98.82 [78.33, 119.01] | −68.52 → −68.53 [−90.94, −46.21] | −36.42 → −36.53 [−76.45, 3.43] |

**B: pooled fixed-template and outer-session cross-fitted estimates**

| Monkey | Stimulus | Sessions | Fixed-template DI | Cross-fitted DI | Cross-fitted 95% CI | Directional folds |
|---|---|---:|---:|---:|---:|---|
| R | S1 | 88 | −196.59 | −196.85 | [−220.03, −173.06] | 5/5 |
| R | S2 | 88 | −99.29 | −99.38 | [−119.70, −78.19] | 5/5 |
| K | S1 | 140 | 178.26 | 178.20 | [156.64, 200.47] | 5/5 |
| K | S2 | 140 | 203.89 | 204.47 | [165.86, 245.31] | 5/5 |

**Table S8**: **Session-level association between behavioral distortion and pupil elasticity.** Primary analyses included all matched sessions with finite values. Sensitivity analyses applied a non-iterative, analysis-specific 3-s.d. rule to the two variables entering each correlation. The four primary tests formed one Holm family, and the four sensitivity tests formed a separate family. Two-sided Pearson tests used $n - 2$ degrees of freedom (df), with $n$ matched sessions in each row. Confidence intervals are Fisher-$z$ intervals. Monkey R’s behavioral DIs were sign-reversed before correlation so that positive values indicate stronger distortion in the animal-specific direction in both animals.

| Monkey | Stimulus | Analysis | $r$ | 95% CI low | 95% CI high | Raw $P$ | Holm $P$ | Sessions | df | Excluded | Significant |
|---|---|---|---|---|---|---|---|---|---|---|---|
| R | S1 | Primary | 0.137 | −0.075 | 0.337 | 0.2032 | 0.2032 | 88 | 86 | 0 | No |
| R | S2 | Primary | 0.253 | 0.046 | 0.439 | 0.0172 | 0.0345 | 88 | 86 | 0 | Yes |
| K | S1 | Primary | 0.255 | 0.093 | 0.404 | 0.0023 | 0.0070 | 140 | 138 | 0 | Yes |
| K | S2 | Primary | 0.268 | 0.107 | 0.415 | 0.0014 | 0.0055 | 140 | 138 | 0 | Yes |
| R | S1 | 3-s.d. sensitivity | 0.246 | 0.038 | 0.435 | 0.0214 | 0.0517 | 87 | 85 | 1 | No |
| R | S2 | 3-s.d. sensitivity | 0.253 | 0.046 | 0.439 | 0.0172 | 0.0517 | 88 | 86 | 0 | No |
| K | S1 | 3-s.d. sensitivity | 0.165 | −0.003 | 0.324 | 0.0549 | 0.0549 | 136 | 134 | 4 | No |
| K | S2 | 3-s.d. sensitivity | 0.277 | 0.116 | 0.425 | 0.0010 | 0.0040 | 138 | 136 | 2 | Yes |

Sessions excluded only from the corresponding sensitivity analysis were: R S1, 250106–1; K S1, 230807–1, 240120–2, 240219–1 and 240403–1; K S2, 230806–2 and 240403–1. No session was excluded from R S2.

**Table S9**: **Residual-choice-adjusted projection-index onset control.** 50% denotes the neutral mapping; Obj. and Subj. denote the objective mapping and the subjective mapping estimated from choices, respectively. Original onsets are from the primary decoder; adjusted onsets were obtained after jointly including the cross-fitted within-stimulus residual-choice trajectory described in Supplementary Methods. Minimum global $P$ is the smallest one-sided maximum-statistic-corrected probability in the test window of the adjusted analysis. At the adjusted onset, the one-sample $t$ statistic used 87 degrees of freedom in Monkey R and 139 in Monkey K. Each analysis used 5,000 whole-session sign-flip permutations.

| Monkey | Stimulus | Transition | Primary onset (ms) | Adjusted onset (ms) | Adjusted $t$ at onset | Global $P$ at onset | Minimum global $P$ | Significant bins | Sessions |
|---|---|---|---|---|---|---|---|---|---|
| R | S1 | 50% to Obj. | 100 | 100 | 6.127 | 0.0002 | 0.0002 | 52 | 88 |
| R | S1 | Obj. to Subj. | 900 | 900 | 4.089 | 0.0030 | 0.0002 | 36 | 88 |
| R | S2 | 50% to Obj. | 150 | 100 | 3.031 | 0.0316 | 0.0002 | 25 | 88 |
| R | S2 | Obj. to Subj. | 850 | 850 | 2.925 | 0.0414 | 0.0002 | 10 | 88 |
| K | S1 | 50% to Obj. | 100 | 100 | 3.002 | 0.0416 | 0.0002 | 52 | 140 |
| K | S1 | Obj. to Subj. | 850 | 850 | 9.209 | 0.0002 | 0.0002 | 37 | 140 |
| K | S2 | 50% to Obj. | 150 | 150 | 3.290 | 0.0202 | 0.0002 | 24 | 140 |
| K | S2 | Obj. to Subj. | 750 | 750 | 3.570 | 0.0070 | 0.0002 | 12 | 140 |

**Table S10**: **Deterministic recovery at the observed temporal-transition onsets.** 50% denotes the neutral mapping; Obj. and Subj. denote the objective mapping and the subjective mapping estimated from choices, respectively. Each noiseless abrupt transition was generated at the onset detected in the primary data analysis. Primary recovered crossings use 35 cubic B-spline functions and ridge penalty 50. Bias is recovered minus generative onset; negative values denote anticipatory displacement. The final column gives the full range of 10%-crossing bias over the nine combinations of 15, 25 or 35 splines and ridge penalties 10, 50 or 250. The 10% crossing is the sensitive leading-edge diagnostic, whereas the 50% crossing describes the recovered midpoint. These values quantify deterministic temporal resolution and do not include observational noise, pupil biomechanics or significance-threshold uncertainty.

| Monkey | Stimulus | Transition | Generative onset (ms) | Recovered 10% (ms) | 10% bias (ms) | Recovered 50% (ms) | 50% bias (ms) | 10% bias range (ms) |
|---|---|---|---|---|---|---|---|---|
| R | S1 | 50% to Obj. | 100 | 150 | +50 | 250 | +150 | −100 to +50 |
| R | S2 | 50% to Obj. | 150 | 150 | 0 | 250 | +100 | −150 to 0 |
| K | S1 | 50% to Obj. | 100 | 150 | +50 | 250 | +150 | −100 to +100 |
| K | S2 | 50% to Obj. | 150 | 150 | 0 | 300 | +150 | −150 to +100 |
| R | S1 | Obj. to Subj. | 900 | 850 | −50 | 900 | 0 | −150 to −50 |
| R | S2 | Obj. to Subj. | 850 | 800 | −50 | 850 | 0 | −100 to −50 |
| K | S1 | Obj. to Subj. | 850 | 800 | −50 | 900 | +50 | −150 to −50 |
| K | S2 | Obj. to Subj. | 750 | 700 | −50 | 750 | 0 | −150 to 0 |

**Table S11**: **Outcome-dependent FIR effects.** Main effects compare correct with error trials; interaction contrasts compare the first-order subjective-evidence coefficient on correct (error code 0) and error (error code 6) trials. Signed AUCs were integrated to the exact mean saccade endpoint. The eight two-sided tests formed one Holm family and used 5,000 complete-session bootstrap refits.

| Monkey | Effect | Signed AUC | 95% CI low | 95% CI high | Raw $P$ | Holm $P$ | Sessions | Significant |
|---|---|---|---|---|---|---|---|---|
| R | Accuracy main effect | 98.998 | 70.294 | 129.275 | 0.0004 | 0.0032 | 88 | Yes |
| R | Accuracy interaction component | 54.530 | 24.194 | 86.361 | 0.0004 | 0.0032 | 88 | Yes |
| R | S1 correct-minus-error linear effect | 797.917 | 658.078 | 934.263 | 0.0004 | 0.0032 | 88 | Yes |
| R | S2 correct-minus-error linear effect | 347.504 | 253.011 | 444.719 | 0.0004 | 0.0032 | 88 | Yes |
| K | Accuracy main effect | 122.275 | 94.312 | 149.618 | 0.0004 | 0.0032 | 140 | Yes |
| K | Accuracy interaction component | 107.191 | 79.070 | 134.832 | 0.0004 | 0.0032 | 140 | Yes |
| K | S1 correct-minus-error linear effect | −300.788 | −456.699 | −149.001 | 0.0004 | 0.0032 | 140 | Yes |
| K | S2 correct-minus-error linear effect | −141.326 | −242.476 | −37.499 | 0.0052 | 0.0052 | 140 | Yes |

**Table S12**: **Directed-action (fixation-color) model-free and FIR controls in Monkey R.** Fix Color 0 (white cue) was the active discrimination condition; Fix Color 1 (red cue) and 2 (green cue) specified the rewarded target in advance. **A**: red- and green-cue trials were pooled into a single instructed-choice condition within each session. Pearson correlations were calculated across nine coherence levels using pupil responses averaged first within each recording session and then equally across available sessions. Eligible session counts are reported for each behavioral condition. Confidence intervals and two-sided probabilities used 10,000 complete-session bootstrap samples from the 46-session dataset; the four condition-by-stimulus trend tests formed one Holm family. **B**: the FIR analysis retained separate coefficients for all three cue colors. Signed FIR AUCs were integrated from the corresponding stimulus onset to the exact mean saccade endpoint. The six condition-versus-zero tests and four paired active-minus-instructed contrasts formed a separate ten-test Holm family. All FIR tests used 46 sessions and 5,000 complete-session bootstrap refits.

**A: model-free coherence trends**

| Condition (Fix Color) | Stimulus | Eligible sessions | $r$ | 95% CI low | 95% CI high | Raw $P$ | Holm $P$ |
|---|---|---|---|---|---|---|---|
| Active: white (0) | S1 | 40 | 0.858 | 0.387 | 0.945 | 0.0020 | 0.0060 |
| Active: white (0) | S2 | 40 | 0.975 | 0.805 | 0.992 | 0.0002 | 0.0008 |
| Instructed: red/green (1+2) | S1 | 45 | 0.069 | −0.697 | 0.675 | 0.9431 | 0.9431 |
| Instructed: red/green (1+2) | S2 | 45 | 0.623 | −0.187 | 0.803 | 0.1290 | 0.2580 |

**B: FIR signed AUCs and paired contrasts**

| Stimulus | Comparison | Test type | Direction | Signed AUC | 95% CI low | 95% CI high | Holm $P$ | Significant |
|---|---|---|---|---|---|---|---|---|
| S1 | Fix Color 0 vs zero | Condition | Positive | 785.486 | 626.618 | 944.461 | 0.0040 | Yes |
| S1 | Fix Color 1 vs zero | Condition | Negative | −93.305 | −238.637 | 70.578 | 0.7127 | No |
| S1 | Fix Color 2 vs zero | Condition | Positive | 52.562 | −183.849 | 261.703 | 1.0000 | No |
| S1 | Fix Color 0 minus 1 | Paired contrast | Positive | 878.790 | 668.759 | 1078.107 | 0.0040 | Yes |
| S1 | Fix Color 0 minus 2 | Paired contrast | Positive | 732.924 | 463.092 | 1016.498 | 0.0040 | Yes |
| S2 | Fix Color 0 vs zero | Condition | Positive | 702.164 | 627.593 | 776.735 | 0.0040 | Yes |
| S2 | Fix Color 1 vs zero | Condition | Positive | 15.860 | −113.881 | 140.733 | 1.0000 | No |
| S2 | Fix Color 2 vs zero | Condition | Positive | 130.059 | −55.426 | 315.875 | 0.6799 | No |
| S2 | Fix Color 0 minus 1 | Paired contrast | Positive | 686.304 | 543.292 | 834.423 | 0.0040 | Yes |
| S2 | Fix Color 0 minus 2 | Paired contrast | Positive | 572.106 | 350.694 | 795.286 | 0.0040 | Yes |

**Table S13**: **Cross-task behavioral comparisons and temporal controls.** **A**: comparison of DI between stable dual-stimulus performance and the available single-stimulus datasets using 5,000 independent complete-session bootstrap draws. The two S1/S2 contrasts formed a Holm family within each animal. **B**: comparison of Monkey K's single-task DI between recordings obtained before dual-stimulus training (3–25 October 2022) and after dual-stimulus training had begun (12 February–26 October 2023), using 10,000 complete-session bootstrap draws and Bonferroni correction across changes in DI and absolute DI. **C**: comparison between tasks restricted to the same calendar window, 12 February to 2 July 2023, using 10,000 independent complete-session bootstrap draws and one-sided tests of dual-task DI greater than single-task DI, with Holm correction across S1 and S2. All confidence intervals are 95% percentile intervals.

**A: stable dual-task minus single-task DI difference**

| Monkey | Stimulus | Difference | 95% CI low | 95% CI high | Holm $P$ | Single sessions | Dual sessions |
|---|---|---:|---:|---:|---:|---:|---:|
| R | S1 | −64.18 | −85.29 | −44.57 | 0.0008 | 57 | 88 |
| R | S2 | −51.07 | −70.17 | −32.65 | 0.0008 | 57 | 88 |
| K | S1 | 74.94 | 51.79 | 99.15 | 0.0008 | 26 | 140 |
| K | S2 | 42.03 | 18.28 | 65.54 | 0.0008 | 26 | 140 |

**B: Monkey K single-task after-minus-before change**

| Measure | Difference | 95% CI low | 95% CI high | Bonferroni $P$ | Before sessions | After sessions |
|---|---:|---:|---:|---:|---:|---:|
| DI | 6.54 | −35.70 | 46.73 | 1.000 | 22 | 32 |
| Absolute DI | −6.54 | −26.84 | 33.57 | 1.000 | 22 | 32 |

**C: Monkey K overlap-period dual-minus-single DI difference**

| Stimulus | Difference | 95% CI low | 95% CI high | One-sided Holm $P$ | Single sessions | Dual sessions |
|---|---:|---:|---:|---:|---:|---:|
| S1 | 40.93 | 5.95 | 81.52 | 0.020 | 23 | 81 |
| S2 | −8.40 | −45.14 | 31.29 | 0.695 | 23 | 81 |

**Table S14**: **Single-stimulus pupil analyses.** **A**: Pearson correlations across the six coherence-specific pooled trial means, with complete-session bootstrap intervals and a two-test Holm family. Pupil-window means used the direct paired mean stimulus-to-saccade latency (Monkey R, 1,379.2 ms; Monkey K, 1,440.7 ms). **B**: signed AUCs for the first-order subjective and second-order objective terms, using the FIR sample windows shown. The four AUC tests formed one Holm family. These analyses included 57 sessions in Monkey R and 26 sessions in Monkey K.

**A: model-free association**

| Monkey | $r$ | 95% CI low | 95% CI high | Holm $P$ | Sessions | Bootstrap draws |
|---|---:|---:|---:|---:|---:|---:|
| R | 0.996 | 0.932 | 0.997 | 0.0004 | 57 | 10000 |
| K | 0.996 | 0.963 | 0.998 | 0.0004 | 26 | 10000 |

**B: FIR signed AUC**

| Monkey | Component | Window (ms) | Signed AUC | 95% CI low | 95% CI high | Holm $P$ | Bootstrap draws |
|---|---|---|---:|---:|---:|---:|---:|
| R | Subjective first order | 0–1350 | 135.69 | 109.18 | 163.04 | 0.002 | 5000 |
| R | Objective second order | 0–1350 | −67.11 | −198.70 | 69.03 | 0.687 | 5000 |
| K | Subjective first order | 0–1400 | 223.65 | 156.50 | 315.82 | 0.002 | 5000 |
| K | Objective second order | 0–1400 | 21.44 | −123.94 | 156.54 | 0.718 | 5000 |

**Table S15**: **Training trends for the acquisition curves.** Estimates were calculated directly from the displayed 46-date R and 93-date K series. Monkey R's DI values were sign-reversed before inference. Slopes are expressed per increment in recorded training-day order. The four individual OLS slopes formed one Holm family; the two HC3 stimulus-by-training-day interactions formed a separate Holm family. Individual-slope statistics are reported as $t(\mathrm{df})$. For the interactions, HC3 Wald $z$ tests used the standard normal distribution. Confidence intervals are unadjusted 95% intervals. The same dates and daily DI values were used for the sensitivity analyses in Supplementary Table S16.

| Monkey | Test | Dates | Estimate | 95% CI low | 95% CI high | Test statistic | Raw $P$ | Holm $P$ |
|---|---|---|---|---|---|---|---|---|
| R | S1 slope | 46 | 1.407 | 0.117 | 2.698 | $t(44) = 2.199$ | 0.0332 | 0.0996 |
| R | S2 slope | 46 | 0.408 | −0.478 | 1.294 | $t(44) = 0.928$ | 0.3583 | 0.3583 |
| K | S1 slope | 93 | 0.617 | 0.171 | 1.063 | $t(91) = 2.750$ | 0.0072 | 0.0287 |
| K | S2 slope | 93 | −0.326 | −0.725 | 0.074 | $t(91) = -1.620$ | 0.1086 | 0.2173 |
| R | S2-minus-S1 slope difference | 46 | −0.999 | −2.414 | 0.415 | $z = -1.385$ | 0.1661 | 0.1661 |
| K | S2-minus-S1 slope difference | 93 | −0.943 | −1.623 | −0.263 | $z = -2.718$ | 0.0066 | 0.0131 |

**Table S16**: **Robustness of acquisition trends.** Analyses used the same daily DI values and eligible dates as Figure 5: 46 Monkey R dates and 93 Monkey K dates. Primary OLS estimates are reported in Supplementary Table S15. Monkey R's DI values were sign-reversed so that positive slopes indicated increasing distortion in each animal's characteristic direction. HC3, Spearman, trial-count-weighted HC3 and adjacent-date block-permutation probabilities were Holm-corrected separately across the four animal-by-stimulus tests. Confidence intervals are unadjusted 95% intervals; the Theil–Sen interval is a robust descriptive estimate. HC3 tests used a standard normal reference. Spearman probabilities used the large-sample $t$ approximation with 44 degrees of freedom in Monkey R and 91 in Monkey K. The block-permutation statistic was the ordinary slope reported in A. Block lengths were four dates in Monkey R and five in Monkey K. Leave-one-date-out (LOO) ranges contain the slopes obtained after omitting each date in turn. Every LOO estimate retained its full-data sign, including the negative S2 slope in Monkey K.

**A: alternative trend estimates**

| Monkey | Stimulus | Dates | HC3 slope | 95% CI low | 95% CI high | Wald $z$ | Holm $P$ | Spearman $\rho$ | Holm $P$ | Theil–Sen slope | 95% interval |
|---|---|---|---|---|---|---|---|---|---|---|---|
| R | S1 | 46 | 1.407 | 0.106 | 2.709 | 2.120 | 0.1020 | 0.284 | 0.2236 | 1.075 | [−0.039, 2.343] |
| R | S2 | 46 | 0.408 | −0.146 | 0.962 | 1.444 | 0.2735 | 0.271 | 0.2236 | 0.547 | [−0.109, 1.200] |
| K | S1 | 93 | 0.617 | 0.090 | 1.145 | 2.293 | 0.0874 | 0.174 | 0.2236 | 0.399 | [−0.078, 0.907] |
| K | S2 | 93 | −0.326 | −0.754 | 0.103 | −1.488 | 0.2735 | −0.154 | 0.2236 | −0.324 | [−0.754, 0.094] |

**B: weighting, temporal dependence and individual-date influence**

| Monkey | Stimulus | Trial-weighted HC3 slope | 95% CI | Wald $z$ | Holm $P$ | Block-permutation Holm $P$ | LOO slope minimum | LOO slope maximum | LOO same-sign dates |
|---|---|---|---|---|---|---|---|---|---|
| R | S1 | 1.424 | [0.230, 2.619] | 2.337 | 0.0583 | 0.1932 | 1.009 | 1.545 | 46/46 |
| R | S2 | 0.604 | [0.092, 1.116] | 2.313 | 0.0583 | 0.6729 | 0.328 | 0.550 | 46/46 |
| K | S1 | 0.764 | [0.163, 1.366] | 2.491 | 0.0510 | 0.4071 | 0.474 | 0.671 | 93/93 |
| K | S2 | −0.264 | [−0.663, 0.134] | −1.302 | 0.1931 | 0.6729 | −0.409 | −0.263 | 93/93 |

**Table S17**: **Analysis-ready dataset composition and counting units.** Stable dual-stimulus, directed-action and single-stimulus rows count unique (date, number) recording sessions, matching the resampling units used in the corresponding analyses. Acquisition rows count 46 recording dates in Monkey R and 93 in Monkey K, used in both the primary Figure 5g,h trajectories and sensitivity analyses (Supplementary Tables S15 and S16). Acquisition inclusion required a date in the original training inventory, exactly the seven 35–65% levels for each stimulus and at least 100 completed-choice trials. These were acquisition-specific criteria; downstream subset-specific criteria, including those used for session-level mapping and onset inference, are described separately in Methods. All trials in the two stable dual-stimulus datasets satisfied the baseline-validity criterion of at least 50% finite samples in the 500-ms pre-S1 interval.

| Monkey | Dataset | Counting unit | Units | Trials | Median trials/unit | Range | 100-trial rule for row |
|---|---|---|---|---|---|---|---|
| R | Stable dual-stimulus | Session | 88 | 61,411 | 677.5 | 469–1,496 | No |
| K | Stable dual-stimulus | Session | 140 | 90,482 | 645.5 | 526–789 | No |
| R | Single-stimulus | Session | 57 | 40,219 | 724.0 | 16–1,265 | No |
| K | Single-stimulus | Session | 26 | 20,004 | 855.5 | 51–1,141 | No |
| R | Directed-action/color-rule | Session | 46 | 21,679 | 488.5 | 13–1,315 | No |
| R | Dual-task acquisition | Date | 46 | 44,625 | 1,027.5 | 308–1,483 | Yes |
| K | Dual-task acquisition | Date | 93 | 110,702 | 1,266.0 | 315–1,981 | Yes |

**Table S18**: **Stable dual-stimulus sample sizes and event timing.** Event intervals are direct paired means calculated from trials with finite values for both events defining the interval. Times are in milliseconds. The independent analysis unit was the unique combination of recording date and session number.

| Monkey | Sessions | Completed trials | S1 duration | S1-to-S2 onset | S2 duration | S2-to-target | S1-to-target | Target-to-saccade | S1-to-saccade | S2-to-saccade |
| --- | ---: | ---: | ---: | ---: | ---: | ---: | ---: | ---: | ---: | ---: |
| R | 88 | 61,411 | 510.0 | 1340.1 | 510.0 | 1330.4 | 2670.5 | 154.5 | 2825.0 | 1484.8 |
| K | 140 | 90,482 | 524.1 | 1350.8 | 523.2 | 1348.4 | 2699.2 | 242.9 | 2942.2 | 1591.4 |

**Table S19**: **Model-free pupil asymmetry using left- and right-eye recordings.** The slope contrast, $\Delta_{\text{slope}} = |\beta_{\text{red}}| - |\beta_{\text{green}}|$, compares the absolute regression slopes on the red- and green-dominant sides of 50% (Methods). Intervals are 95% CIs from 10,000 complete-session bootstrap samples, with matched session draws across eyes.

| | | Left eye | | Right eye | |
| --- | --- | ---: | --- | ---: | --- |
| Monkey | Stimulus | $\Delta_{\text{slope}}$ | 95% CI | $\Delta_{\text{slope}}$ | 95% CI |
| R | S1 | 0.010667 | $[0.008989, 0.012295]$ | 0.010757 | $[0.008958, 0.012526]$ |
| R | S2 | 0.005513 | $[0.003439, 0.007646]$ | 0.005906 | $[0.003743, 0.008107]$ |
| K | S1 | $-0.006162$ | $[-0.006815, -0.005187]$ | $-0.006414$ | $[-0.006946, -0.005298]$ |
| K | S2 | $-0.004290$ | $[-0.004971, -0.003072]$ | $-0.004021$ | $[-0.004931, -0.002889]$ |

**Table S20**: **Right-eye sensitivity analysis of core pupil results.** Both eyes used identical trials and recording sessions (Monkey R, 61,411 trials from 88 sessions; Monkey K, 90,482 trials from 140 sessions). Left-eye estimates reproduce the primary analysis. **A**, Quadratic Mix coefficient signed AUCs, integrated over the same stimulus-onset-to-mean-saccade windows as the primary analysis. First- and second-order terms refer to subjective evidence and the objective second-order term, respectively. **B**, Pupil-derived distortion indices (DIs), calculated relative to the 35–65% endpoint chord over the prespecified post-offset windows (S1, 550–2,650 ms; S2, 550–1,300 ms). Intervals in A,B are 95% percentile CIs from 5,000 complete-session bootstrap samples; two-sided probabilities were Holm-corrected across eight AUC tests or four DI tests per eye. **C**, Statistical onsets of the 50% to Obj. and Obj. to Subj. projections. 50% denotes the neutral mapping; Obj. and Subj. denote the objective mapping and the subjective mapping estimated from choices, respectively. Differences are right minus left. The right-eye $t$ statistic at onset used 87 degrees of freedom in Monkey R and 139 in Monkey K. Right-eye one-sided probabilities are evaluated at the detected onset and globally corrected over the four projection tests and all time bins in their respective test windows using 5,000 whole-session sign flips; onsets required two consecutive significant 50-ms bins. Left-eye intervals and probabilities are reported in Supplementary Tables S5 and S6.

**A. Quadratic Mix signed AUC**

| Monkey | Stimulus | Term | Left eye | Right eye | Right-eye 95% CI | Right-eye Holm $P$ |
|---|---|---|---:|---:|---|---:|
| R | S1 | First order | 1310.4 | 1349.8 | $[1265.0, 1435.7]$ | 0.0032 |
| R | S1 | Second order | 734.4 | 699.9 | $[360.8, 1029.5]$ | 0.0032 |
| R | S2 | First order | 768.1 | 785.8 | $[735.3, 834.1]$ | 0.0032 |
| R | S2 | Second order | $-254.9$ | $-251.1$ | $[-440.3, -60.9]$ | 0.0128 |
| K | S1 | First order | $-453.4$ | $-471.5$ | $[-524.3, -416.5]$ | 0.0032 |
| K | S1 | Second order | 953.3 | 931.2 | $[727.1, 1143.3]$ | 0.0032 |
| K | S2 | First order | $-193.6$ | $-197.8$ | $[-235.1, -159.6]$ | 0.0032 |
| K | S2 | Second order | 436.2 | 404.9 | $[278.0, 530.0]$ | 0.0032 |

**B. Pupil-derived DI**

| Monkey | Stimulus | Left eye | Right eye | Right-eye 95% CI | Right-eye Holm $P$ |
|---|---|---:|---:|---|---:|
| R | S1 | $-190.1$ | $-185.1$ | $[-212.8, -155.7]$ | 0.0016 |
| R | S2 | $-64.4$ | $-63.2$ | $[-85.6, -39.6]$ | 0.0016 |
| K | S1 | 164.4 | 162.4 | $[142.6, 182.3]$ | 0.0016 |
| K | S2 | 155.1 | 144.9 | $[102.2, 187.9]$ | 0.0016 |

**C. Projection onsets (ms)**

| Monkey | Stimulus | Transition | Left eye | Right eye | Difference | Right-eye $t$ | Right-eye global $P$ |
|---|---|---|---:|---:|---:|---:|---:|
| R | S1 | 50% to Obj. | 100 | 100 | 0 | 3.863 | 0.0030 |
| R | S1 | Obj. to Subj. | 900 | 850 | $-50$ | 2.862 | 0.0464 |
| R | S2 | 50% to Obj. | 150 | 100 | $-50$ | 6.121 | 0.0002 |
| R | S2 | Obj. to Subj. | 850 | 850 | 0 | 3.325 | 0.0114 |
| K | S1 | 50% to Obj. | 100 | 100 | 0 | 3.138 | 0.0276 |
| K | S1 | Obj. to Subj. | 850 | 850 | 0 | 8.551 | 0.0002 |
| K | S2 | 50% to Obj. | 150 | 150 | 0 | 3.011 | 0.0392 |
| K | S2 | Obj. to Subj. | 750 | 750 | 0 | 3.597 | 0.0070 |

**Table S21**: **Four-model cross-validation using left- and right-eye pupil recordings.** Fivefold trial-level cross-validation used identical trial identities, fold assignments, model specifications and scoring windows for the two eyes (Monkey R, 61,411 trials from 88 sessions; Monkey K, 90,482 trials from 140 sessions). Full-data behavioral mappings were fixed across pupil folds. Left-eye values reproduce the archived primary estimates; right-eye models were fitted separately. **A**, Cumulative held-out log likelihood for each model. **B**, Within-eye model contrasts; positive increments favor the model named first.

| | Monkey R | | Monkey K | |
|---|---:|---:|---:|---:|
| Model / contrast | Left eye | Right eye | Left eye | Right eye |
| **A. Cumulative held-out log likelihood** | | | | |
| Linear Objective | −3120620.1 | −3257709.4 | −3875011.3 | −3782693.2 |
| Linear Subjective | −3113377.0 | −3250743.5 | −3872028.0 | −3779743.0 |
| Quadratic Objective | −3111500.4 | −3249143.4 | −3869292.0 | −3777220.7 |
| Quadratic Mix | −3111443.2 | −3248997.0 | −3869199.7 | −3777104.6 |
| **B. Cumulative held-out log-likelihood increments** | | | | |
| Linear Subjective − Linear Objective | +7243.1 | +6965.9 | +2983.2 | +2950.1 |
| Quadratic Objective − Linear Objective | +9119.7 | +8566.0 | +5719.3 | +5472.5 |
| Quadratic Mix − Quadratic Objective | +57.2 | +146.4 | +92.3 | +116.1 |
| Quadratic Mix − Linear Subjective | +1933.9 | +1746.5 | +2828.3 | +2638.4 |

**Table S22**: **Behavioral-model prediction and sensitivity under alternative functional forms and lapse specifications.** A reports mean Bernoulli log loss per held-out trial (lower is better) and cumulative held-out $\Delta\mathrm{LL} = \mathrm{LL}_{\mathrm{model}} - \mathrm{LL}_{\mathrm{additive\ GAM}}$ (positive values indicate improvement over the additive GAM). All 13 models used the same trials and ten-fold split of complete sessions (61,411 trials from 88 sessions in Monkey R; 90,482 trials from 140 sessions in Monkey K). B reports full-data slope estimates for the fixed-50% piecewise model, in latent log-odds units per percentage point of objective red proportion. The difference $\Delta a_j = a_{j,+} - a_{j,-}$ compares the slope above 50% with that below 50%; positive values indicate greater sensitivity on the red side and negative values greater sensitivity on the green side.

**A. Held-out prediction**

| | Monkey R | | Monkey K | |
|---|---|---|---|---|
| Model | Mean log loss | Cumulative $\Delta$LL | Mean log loss | Cumulative $\Delta$LL |
| Linear in objective proportion | 0.517026 | −653.3 | 0.465874 | −365.7 |
| Piecewise, fixed 50% knot | 0.507038 | −39.9 | 0.462473 | −57.9 |
| Piecewise, free knots | 0.506706 | −19.5 | 0.462007 | −15.7 |
| Additive GAM (reference) | 0.506389 | 0 | 0.461833 | 0 |
| Linear + symmetric lapse | 0.513634 | −445.0 | 0.464621 | −252.3 |
| Linear + asymmetric lapse | 0.509663 | −201.1 | 0.464529 | −243.9 |
| Fixed-knot piecewise + symmetric lapse | 0.504739 | +101.3 | 0.460851 | +88.9 |
| Fixed-knot piecewise + asymmetric lapse | 0.502083 | +264.4 | 0.460670 | +105.2 |
| Additive GAM + asymmetric lapse | 0.501264 | +314.7 | 0.459830 | +181.3 |
| Linear in stimulus log odds | 0.517226 | −665.6 | 0.465957 | −373.2 |
| Shared monotone transformation | 0.506421 | −2.0 | 0.462664 | −75.2 |
| Separate monotone transformations | 0.506375 | +0.8 | 0.461847 | −1.3 |
| Two-dimensional GAM | 0.501338 | +310.2 | 0.459385 | +221.5 |

**B. Slopes below and above 50% and their differences**

| | | S1 | | | S2 | | |
|---|---|---|---|---|---|---|---|
| Monkey | Lapse | Below 50% | Above 50% | $\Delta a_1$ | Below 50% | Above 50% | $\Delta a_2$ |
| R | None | 0.0463 | 0.1284 | +0.0821 | 0.0769 | 0.1822 | +0.1053 |
| R | Symmetric | 0.0724 | 0.1680 | +0.0956 | 0.1064 | 0.2486 | +0.1422 |
| R | Asymmetric | 0.1004 | 0.2213 | +0.1209 | 0.1626 | 0.2943 | +0.1317 |
| K | None | 0.1571 | 0.0890 | −0.0681 | 0.1646 | 0.1240 | −0.0406 |
| K | Symmetric | 0.1907 | 0.1077 | −0.0830 | 0.1978 | 0.1505 | −0.0473 |
| K | Asymmetric | 0.1872 | 0.1066 | −0.0806 | 0.1969 | 0.1459 | −0.0511 |

**Table S23**: **First-order iterative pupil reconstruction and nested held-out prediction.** Iteration-1 and selected DIs were calculated from the full-data reconstructed mappings and are expressed in squared percentage points. The selected-iteration column gives the full-data selection followed by the five outer-training selections in parentheses. “Sign retained” counts outer folds in which both S1 and S2 DIs retained their iteration-1 signs at the selected iteration. Held-out $\Delta$LL is the cumulative log likelihood of the selected pupil-derived mapping minus that of the training-only behavior-derived mapping; the increment per finite test bin is shown in parentheses.

| Monkey | Iteration-1 S1 DI | Selected S1 DI | Iteration-1 S2 DI | Selected S2 DI | Selected iteration (outer folds) | Sign retained | Cumulative $\Delta$LL (per bin) | Positive folds |
|---|---|---|---|---|---|---|---|---|
| R | −196.59 | −196.59 | −99.52 | −99.52 | 1 (1, 1, 1, 1, 1) | 5/5 | +886.9 (+0.000256) | 4/5 |
| K | 178.26 | 180.07 | 203.93 | 219.18 | 2 (2, 2, 2, 2, 2) | 5/5 | +2198.9 (+0.000413) | 5/5 |

**Table S24**: **Robustness of session-level correlations between behavioral DI and pupil elasticity.** Correlations were calculated across 88 sessions in Monkey R and 140 in Monkey K. The 95% percentile CIs and two-sided $P$ values were obtained from 10,000 bootstrap resamples of complete sessions. Holm correction was applied across the four animal-by-stimulus comparisons separately for Pearson and Spearman correlations. The final column gives the range of correlations obtained by omitting one session at a time. All remained positive.

| Monkey | Stimulus | Method | Estimate | 95% bootstrap CI | Holm $P$ | Leave-one-session-out range |
|---|---|---|---|---|---|---|
| R | S1 | Pearson | 0.137 | [−0.109, 0.426] | 0.3118 | [0.054, 0.246] |
| R | S1 | Spearman | 0.179 | [−0.055, 0.399] | 0.1332 | [0.151, 0.210] |
| R | S2 | Pearson | 0.253 | [0.034, 0.451] | 0.0528 | [0.212, 0.300] |
| R | S2 | Spearman | 0.242 | [0.025, 0.441] | 0.0604 | [0.216, 0.277] |
| K | S1 | Pearson | 0.255 | [0.070, 0.416] | 0.0252 | [0.219, 0.287] |
| K | S1 | Spearman | 0.222 | [0.044, 0.389] | 0.0462 | [0.205, 0.245] |
| K | S2 | Pearson | 0.268 | [0.139, 0.396] | 0.0016 | [0.249, 0.287] |
| K | S2 | Spearman | 0.289 | [0.135, 0.430] | 0.0016 | [0.276, 0.311] |
